# scVarSim enables nucleotide-resolution simulation of single-cell transcriptomes

**DOI:** 10.64898/2026.12.15.774305

**Authors:** Weijian Wang, Ryo Yamamoto, Jingyi Jessica Li, Xinshu Grace Xiao

## Abstract

Existing single-cell RNA sequencing (scRNA-seq) simulators largely focus on gene expression, limiting their utility for evaluating methods that interrogate nucleotide-level variation. Here we present scVarSim, a data-driven simulator that generates realistic scRNA-seq reads with single-cell ground truth for germline variants, somatic mutations and RNA editing events. scVarSim models haplotypes, allele-specific expression, transcript splicing, clonal phylogenies and cell-population-specific RNA editing while preserving empirical read coverage and sequencing-error profiles. Benchmarking ten detection methods revealed that genetic variants and RNA editing are major sources of false positives in each other’s detection and should not be treated independently, with relative method performance depending on annotation completeness and genomic context. Increased read coverage alone did not resolve this ambiguity. Moreover, cell-population-specific RNA editing can be mistaken for somatic mutations. scVarSim enables systematic characterization of the accuracy, limitations and error sources of nucleotide-level inference from single-cell transcriptomes and provides a framework for developing improved computational methods.

## Introduction

Single-cell RNA sequencing (scRNA-seq) enables high-resolution profiling of transcriptomes at the level of individual cells and has become a foundational technology for studying cellular heterogeneity and gene regulation (Yan et al. 2013; Picelli et al. 2013; Zheng et al. 2017; Papalexi and Satija 2018). Although scRNA-seq analyses typically focus on gene expression, sequencing reads also contain single-nucleotide information. In expressed and sufficiently covered regions, these reads can capture genetic variants, including single-nucleotide polymorphisms (SNPs), insertions or deletions (indels), somatic mutations, as well as post-transcriptional RNA modifications, most prominently adenosine-to-inosine (A-to-I) RNA editing (Quinones-Valdez et al. 2022; Chan et al. 2023; Dou et al. 2024). SNPs recovered from expressed transcripts have been used for applications such as donor demultiplexing (Kang et al. 2018; Heaton et al. 2020; Xu et al. 2019; Huang et al. 2019), while expressed somatic variants have enabled reconstruction of clonal structure and mutational heterogeneity in tumors (T. Zhang et al. 2023; Dou et al. 2024; Muyas et al. 2024). Likewise, scRNA-seq–derived RNA editing profiles have revealed cell-type-specific RNA editing events and context-dependent regulations across diverse tissues and disease states (Gabay et al. 2022; Ansell et al. 2021; Chan et al. 2023; Li et al. 2022; Wu et al. 2023).

However, reliably identifying SNPs, indels, somatic mutations, and RNA editing events from scRNA-seq data alone remains technically challenging. First, scRNA-seq coverage is highly heterogeneous, leaving many loci with insufficient read support and thereby reduced detection accuracy (Yamawaki et al. 2021; Jiang et al. 2022; Cannon et al. 2026). Second, spliced reads complicate alignment, particularly when variants occur near splice junctions, where they can affect read mapping and may be missed or incorrectly called (Piskol et al. 2013; Quinones-Valdez et al. 2022). Third, sequencing and alignment errors can introduce mismatch signals that resemble true variants. Finally, SNPs, somatic mutations, and RNA editing events are intrinsically difficult to distinguish in RNA-seq reads because they all appear as nucleotide differences from the reference genome, especially when genetic variant annotation is incomplete (Cook et al. 2023; Picardi and Pesole 2013; Q. Zhang and Xiao 2015).

At the same time, most existing analyses of genetic variants and RNA editing events largely rely on computational tools originally developed for bulk RNA-seq or DNA-seq data, which are not designed to accommodate the sparse, heterogeneous nature of single-cell data (Heaton et al. 2020; Schnepp et al. 2019; Wu et al. 2023). Consequently, the field lacks a consensus on the optimal computational framework for variant calling and RNA editing detection in scRNA-seq data. Addressing these questions requires benchmarking datasets with known ground truth.

Recent benchmarking efforts have increasingly relied on real scRNA-seq datasets combined with orthogonal validation strategies, such as matched DNA sequencing or curated variant databases (Schnepp et al. 2019; Rodríguez Morales et al. 2023; Wiens et al. 2024). However, orthogonal validation typically confirms only a subset of detectable events, leaving the full set of true genetic variants and RNA editing sites unknown. This limits the ability of real-data benchmarks to rigorously compare detection accuracy across methods.

Simulation provides a principled alternative by enabling complete ground truth. However, despite the availability of multiple simulation frameworks for DNA- or RNA-seq data (Mu et al. 2015; Diroma et al. 2019; Li et al. 2021; Yan et al. 2023), there is currently no simulation framework specifically designed to generate single-cell RNA-seq reads with cell-level ground truth for both genetic variants and RNA editing events (Table 1). Bulk-level simulators are ill-suited for this task because they fail to capture key properties of scRNA-seq, including sparsity, 3′ coverage bias, read depth heterogeneity across loci, and cell-to-cell expression variability. Although scReadSim (Yan et al. 2023) generates realistic single-cell RNA-seq reads, its ground truth is limited to gene-level UMI counts and does not include nucleotide-level information. Consequently, existing simulators cannot support realistic benchmarking of genetic variant calling and RNA editing detection in scRNA-seq data.

**Table 1:** Comparison of sequencing-read simulation frameworks.

|  | VarBen | VarSim | Diroma et al. procedure | scReadSim | scVarSim |
|---|---|---|---|---|---|
| Modality | DNA-seq | DNA-seq | RNA-seq/DNA-seq | RNA-seq/ATAC-seq | RNA-seq |
| Resolution | Bulk | Bulk | Bulk | Single-cell | Single-cell |
| Reference data–driven simulation<sup>1</sup> | √ | × | × | √ | √ |
| Modeling genetic variants | √ | √ | √ | × | √ |
| Modeling RNA editing sites | N/A<sup>2</sup> | N/A | √ | × | √ |
| Modeling haplotype | √ | √ | × | × | √ |
| Modeling allele-specific expression | N/A | N/A | × | × | √ |
| Modeling clonal phylogeny | × | × | × | × | √ |
| Modeling splicing | N/A | N/A | √ | × | √ |

<sup>1</sup> Reference data-driven simulation refers to the use of empirical sequencing data to guide synthetic read generation, thereby preserving sample-specific characteristics such as read coverage and error patterns. Using a reference genome, variant databases or generic sequencing-error profiles alone does not qualify.
<sup>2</sup> N/A means the feature is outside the method’s modality.

To address this gap, we developed scVarSim, a haplotype-aware, allele-aware, splice-aware nucleotide-resolution simulator that generates realistic scRNA-seq reads with ground truth for SNPs, indels, somatic mutations, and RNA editing events. Using scVarSim, we systematically benchmarked four RNA editing detection tools and four germline variant callers across three aligners, as well as two somatic SNV callers. Our analyses revealed substantial bidirectional confounding between genetic variants and RNA editing, with detection accuracy and relative method performance strongly influenced by annotation completeness and genomic context. For RNA editing detection, SPRINT demonstrated greater robustness to incomplete SNP annotations, whereas REDItools2 benefited substantially from more comprehensive SNP filtering. Similarly, DeepVariant was comparatively resistant to RNA editing-induced false positives in SNP calling, whereas GATK HaplotypeCaller achieved the highest accuracy with complete RNA editing annotations and also performed best for indel detection. For somatic SNV detection, sensitivity was strongly constrained by the number of mutation-bearing cells, while RNA editing emerged as a major source of false positives. SComatic demonstrated greater robustness to RNA editing-induced false positives than Monopogen. Together, these findings establish scVarSim as a flexible framework for systematically characterizing the performance, limitations and error sources of nucleotide-level inference from scRNA-seq data.

## Results

### Overview of scVarSim

scVarSim is a unified simulation framework designed to generate realistic single-cell RNA sequencing data with ground truth for both genetic variants (SNPs, indels, and somatic mutations) and post-transcriptional RNA editing events. To achieve this, scVarSim takes real scRNA-seq data as a reference and jointly models DNA-level features, including haplotype and clonal phylogeny; RNA-level features, including gene expression, allele-specific expression, and transcript splicing structures; and read-level features, including the genome-wide read coverage profiles and sequencing error profiles, within a single generative framework (Fig. 1). To support flexible benchmarking designs, ground-truth annotations for SNPs, indels, somatic mutations, and RNA editing sites can either be inferred from the input data or explicitly specified by the user.

**Fig 1.**
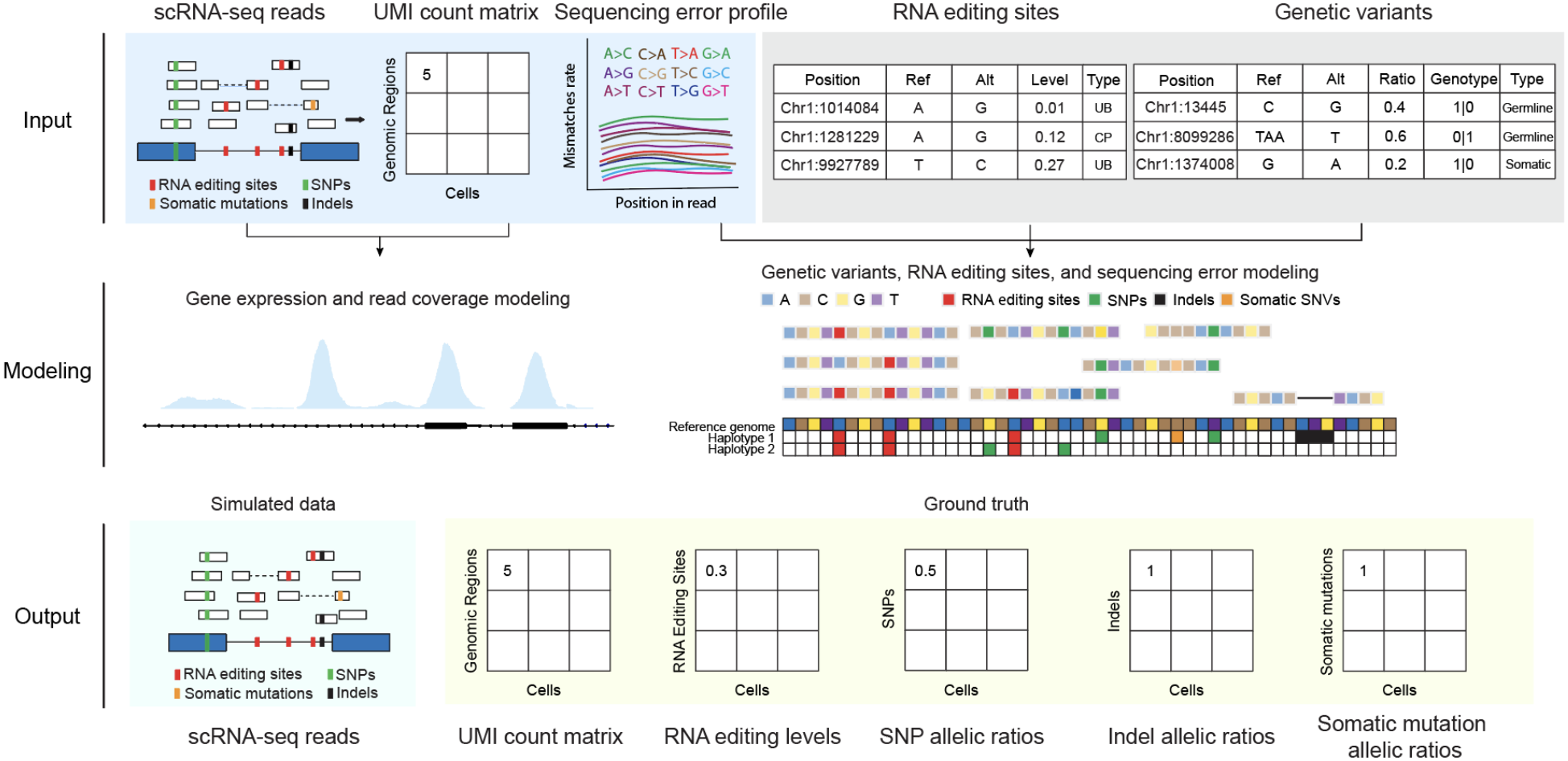
Workflow of scVarSim. scVarSim takes an aligned scRNA-seq BAM file as input and estimates a feature-by-cell UMI count matrix and position-specific sequencing error profiles. The inferred UMI count matrix together with the input BAM file are used for gene expression and read coverage modeling, enabling the simulated reads to preserve the expression, coverage, and splicing characteristics of the input data. Ground-truth RNA editing sites and genetic variants can either be inferred from the input data or specified by the user. RNA editing sites are classified as ubiquitous (UB) or cell-population-specific (CP). Ubiquitous editing sites can undergo editing in reads from all cell populations, whereas cell-population-specific editing sites are assigned to a single cell population, with editing restricted to reads originating from that cell population. RNA editing events are introduced according to site-specific editing levels, while genetic variants are modeled based on haplotype structure and allelic ratios. Somatic mutations are additionally modeled according to the simulated clonal phylogeny, with each mutation confined to a single cell population and inherited by cells belonging to the mutation-bearing clone and its descendants. Sequencing errors are incorporated using the estimated error profiles. scVarSim outputs synthetic FASTQ files and ground-truth annotations for RNA editing events, SNPs, indels and somatic mutations at both single-cell and pseudobulk resolution.

The generative workflow of scVarSim proceeds in three conceptual stages. First, real scRNA-seq data are summarized into a feature-by-cell UMI count matrix that includes both genes and intergenic regions (intergenes) (Methods), preserving the empirical abundance of reads across the genome. Second, synthetic gene-by-cell and intergene-by-cell UMI count matrices are generated using single-cell count-level simulators scDesign2 (Sun et al. 2021) that retain realistic single-cell variability and correlation structure. scVarSim then generates synthetic scRNA-seq reads based on the synthetic UMI count matrices, ensuring that genome-wide read coverage profiles and splicing patterns closely mirror those of the reference data. Third, nucleotide-level alterations are embedded directly into the synthetic reads. Genetic variants (SNPs, indels, and somatic mutations) are introduced based on the haplotype and allelic ratios, with each somatic mutation assumed to occur in only one cell population (i.e., a cell cluster or cell type) based on the simulated clonal phylogeny (Methods). In contrast, RNA editing is modeled according to cell-population specificity and site-specific editing levels, independently of allelic origin. Editing is introduced probabilistically at ubiquitous sites (common to all cell populations) in reads from any cell population, whereas editing at cell-population-specific sites is restricted to reads from a single assigned cell population. Sequencing errors are incorporated using empirically estimated, position-specific nucleotide substitution profiles, reproducing systematic sequencing-error patterns.

Throughout the simulation process, scVarSim explicitly tracks the number of reads supporting the reference and alternative alleles at each genomic position, at both single-cell and pseudobulk resolution. The output of scVarSim contains both synthetic FASTQ files and ground truth for genetic variants and RNA editing sites at both single-cell and pseudobulk resolution.

### Overview of scVarSim’s simulated data

We trained scVarSim on chromosomes 1, 2, 3, and 19 of 10x 3’ scRNA-seq data derived from the human lymphoblastoid cell line GM12878 (Osorio et al. 2019) and generated three simulation replicates. To avoid the circularity in which tools used to construct the ground truth about genetic variants and RNA editing sites are unfairly favored during benchmarking, we assembled the ground truth from independent, well-curated resources: SNPs and indels from the Genome in a Bottle Consortium’s curated GM12878 call set (Zook et al. 2019), RNA editing sites from the DARNED database (Kiran and Baranov 2010), and somatic mutations from the COSMIC database (Tate et al. 2019), with the clonal structure of each cell population represented by a tree sampled under the Yule model and each somatic mutation assigned to a single branch (Methods). These resources were used to select events for simulation, rather than to establish their presence in the original sample. Throughout, ground truth refers to the events introduced into the simulated reads. The resulting simulated data contained 54,711 SNPs, 8,219 indels, 4,771 somatic mutations, and 41,704 RNA editing sites (Fig. 2A; Supplementary Fig. S1 and S2; Supplementary Table 1), with counts representing unique genomic sites pooled across three simulation replicates for each of four chromosomes. All simulated indels were small (<50 bp), ranging from 1 to 44 bp (Supplementary Fig. S1C). To enable benchmarking of cell-population-specific RNA editing detection, we randomly designated 10% of input RNA editing sites as cell-population-specific in each simulation replicate, with the remaining 90% modeled as ubiquitous across cell populations.

**Fig. 2.**
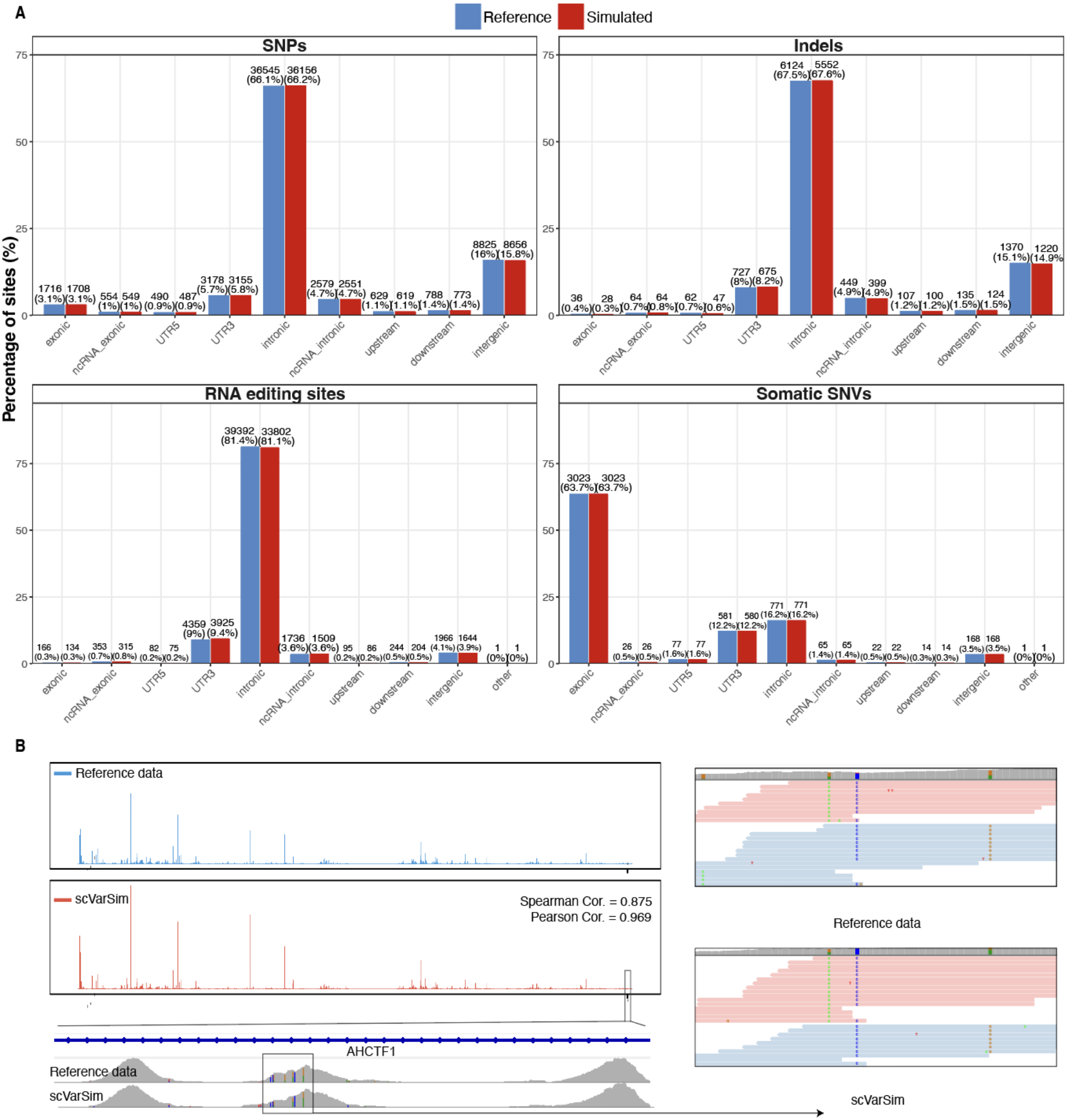
Overview of scVarSim-simulated dataset. (A) Genomic annotation of genetic variants and RNA editing sites in input and scVarSim-simulated datasets, showing unique sites pooled across three simulation replicates for each of four chromosomes. Simulated sites were defined as sites with at least one read carrying the alternative allele. Bars represent the proportion of RNA editing sites, SNPs, indels, and somatic SNVs assigned to each category in reference and simulated data, and the exact numbers are shown above. Rare or composite annotation categories are not displayed separately; the complete category-level counts, including omitted categories, are provided in Supplementary Table 1. (B) Genome-wide read coverage comparison between real and scVarSim-simulated scRNA-seq data using the first simulation replicate. Chromosome 1 of the GRCh38 reference genome was divided into consecutive, non-overlapping 1,000-bp windows. The x-axis represents the genomic positions of these windows along chromosome 1, and the y-axis indicates the number of reads overlapping each window in pseudobulk samples. Spearman correlation and Pearson correlation quantify concordance between real and simulated coverage profiles across windows. Inset: IGV visualization of a representative locus, showing reads at single-base resolution for real and simulated datasets, with reads grouped by haplotype.

We next evaluated whether scVarSim recapitulated key properties of the real scRNA-seq data. At the gene expression level, simulated and reference data showed similar distributions of gene-level mean, variance, coefficient of variation, and zero proportion, as well as cell-level library size and zero proportion (Supplementary Fig. S3A). Gene-gene correlation patterns among highly expressed genes were also preserved (Supplementary Fig. S3B), and low-dimensional embeddings of the real and simulated datasets showed strong overlap (Supplementary Fig. S3C). At the genome-wide read coverage level, simulated and reference read coverage in 1-kb windows was strongly correlated on each of the four chromosomes examined (Pearson’s *r* = 0.931–0.994, Spearman’s *ρ* = 0.843–0.931) (Supplementary Fig. S3 D), demonstrating that scVarSim preserves the genomic distribution of reads. As a representative example, Fig. 2B compares read coverage on chromosome 1 between the reference data and the first simulation replicate.

To further evaluate the fidelity of scVarSim at the nucleotide level, we assessed haplotype structure, variant allele frequencies (VAFs) and read-level properties using independent computational analyses (Supplementary Fig. S4). First, we used WhatsHap (Martin et al. 2016) to reconstruct haplotypes from simulated reads and compared the results with those obtained from the reference scRNA-seq data. The simulated data recapitulated the phase-block size distribution of the reference data, with 83.4% and 83.0% of phase blocks, respectively, containing two heterozygous SNPs (Supplementary Fig. S4A). Phasing yields were also comparable, ranging from 18.9% to 23.2% across the four chromosomes in simulated data and from 20.6% to 25.3% in reference data (Supplementary Fig. S4B). We next examined whether genetic variants and RNA editing events were accurately represented in the generated reads by comparing the ground-truth VAFs recorded during simulation with those independently estimated from aligned reads. Strong concordance was observed for RNA editing sites (Pearson’s r = 0.962), SNPs (r = 0.959) and somatic SNVs (r = 0.936), demonstrating that scVarSim accurately preserves the realized allele fractions of embedded nucleotide-level events (Supplementary Fig. S4C–E). In addition, splice-junction usage was highly concordant between real and simulated reads (Pearson’s r = 0.986; Spearman’s ρ = 0.837; Supplementary Fig. S4F).

Gene-level allelic ratios independently estimated using phASER (Castel et al. 2016) also closely matched the simulated ground truth (Pearson’s r = 0.928; Spearman’s ρ = 0.926; Supplementary Fig. S4G), supporting accurate modeling of allele-specific expression. Finally, the simulated reads reproduced the position-dependent mismatch patterns observed in real data (Supplementary Fig. S4H). Together, these results demonstrate that scVarSim recapitulates key gene expression, haplotype, splicing, allele-specific expression and read-level characteristics of real scRNA-seq data while generating genetic variants and RNA editing events with ground truth.

### Benchmarking RNA editing detection tools

We next used scVarSim-simulated data to systematically benchmark four RNA editing detection tools (REDItools2 [Flati et al. 2020], JACUSA2 [Piechotta et al. 2022], SPRINT [F. Zhang et al. 2017] and RED-ML [Xiong et al. 2017]) combined with three aligners (BWA [H. Li and Durbin 2009; H. Li 2013], STAR [Dobin et al. 2013] and HISAT2 [D. Kim et al. 2019]) at the pseudobulk level. To investigate the impact of incomplete germline variant annotation, we ran all tools without SNP information and then filtered their calls using nested subsets comprising 0%, 25%, 50%, 75% or 100% of the simulated SNP positions (Fig. 3). We refer to this fraction as SNP annotation completeness. Performance was evaluated across three simulation replicates, with results pooled over four chromosomes within each replicate.

**Fig. 3.**
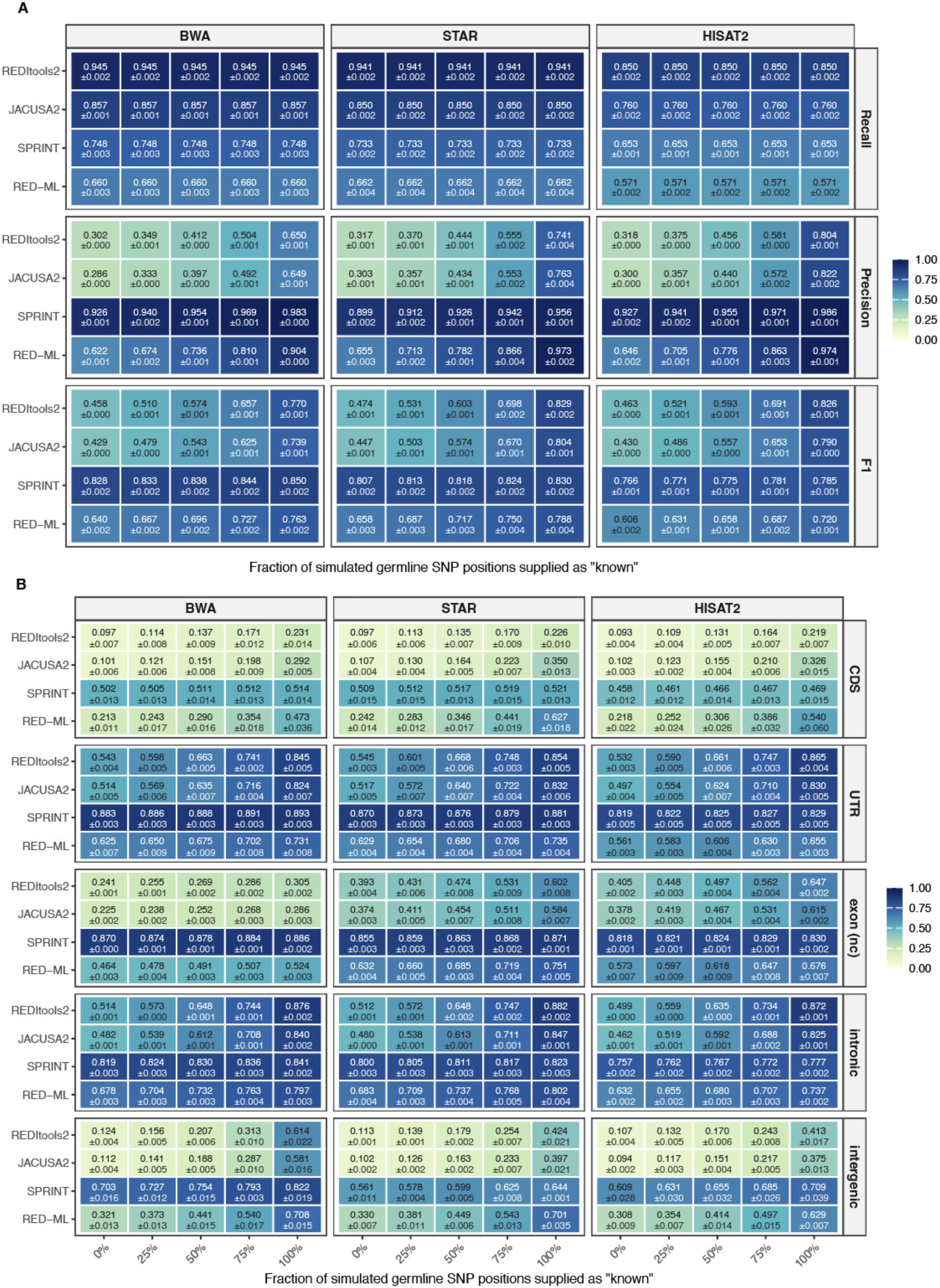
Benchmark of RNA editing detection tools. Performance of four RNA editing detection tools (REDItools2, JACUSA2, SPRINT and RED-ML) combined with three aligners (BWA, STAR and HISAT2) on scVarSim-simulated scRNA-seq data. All tools were run without prior SNP information, and detected sites were subsequently filtered using nested subsets comprising 0%, 25%, 50%, 75% or 100% of unique simulated SNP positions. (A) Recall, precision and F1 scores across different levels of SNP annotation completeness. Recall remains unchanged because simulated SNP positions do not overlap with ground-truth RNA editing sites. (B) F1 scores stratified by genomic subregion, including coding sequences (CDS), untranslated regions (UTRs), noncoding exons, introns and intergenic regions, across the same levels of SNP annotation completeness. Sites were evaluated using a minimum alternative-allele read count of 3 and a minimum total read depth of 6. For each of three simulation replicates, results were pooled across four chromosomes (chr1, chr2, chr3 and chr19). Heatmap values represent the mean ± standard deviation across the three replicates.

Without SNP filtering, SPRINT consistently achieved the highest precision (0.899–0.927) and F1 scores (0.766–0.828) across all three aligners (Fig. 3A). In contrast, REDItools2 achieved the highest recall (0.850–0.945), followed by JACUSA2 (0.760–0.857), whereas SPRINT and RED-ML showed lower recall (0.653–0.748 and 0.571–0.662, respectively). Increasing SNP annotation completeness improved precision and F1 scores for all four tools while leaving recall unchanged, as simulated SNP positions did not overlap with ground-truth RNA editing sites. The largest improvements were observed for REDItools2 and JACUSA2, whose F1 scores increased from 0.458–0.474 to 0.770–0.829 and from 0.429–0.447 to 0.739–0.804, respectively, between 0% and 100% SNP annotation completeness. In comparison, SPRINT showed only modest improvements in F1 scores, indicating greater robustness to incomplete SNP annotation. With complete SNP annotation, REDItools2 matched SPRINT under STAR (F1 score 0.829 versus 0.830) and outperformed it under HISAT2 (0.826 versus 0.785), whereas SPRINT retained the highest F1 score under BWA (0.850). Analysis of the false-positive calls confirmed that simulated germline SNPs were the dominant error source before filtering, accounting for 59.2–95.1% of false positives depending on the tool and aligner (Supplementary Fig. S5A; Supplementary Table 2). As these false positive SNPs were removed, residual false positives increasingly comprised inter-chromosomal mismapping, other on-target errors (remaining false-positive calls located on the simulated chromosomes) and a smaller contribution from simulated somatic mutations.

We further examined RNA editing detection performance across genomic subregions, including coding sequences (CDS), untranslated regions (UTRs), noncoding exons, introns and intergenic regions (Fig. 3B; Supplementary Fig. S6). Without SNP filtering, F1 scores in coding sequences (CDS) were low for REDItools2 and JACUSA2 (0.093–0.107), whereas SPRINT achieved higher scores (0.458–0.509). Complete SNP annotation improved CDS performance, with RED-ML achieving the highest F1 scores under STAR and HISAT2 (0.540–0.627) and SPRINT achieving the highest F1 scores under BWA (0.514), while REDItools2 and JACUSA2 remained limited by low precision, which could be explained by simulated exonic somatic mutations being identified as false-positive RNA editing sites. Tool performance is better in untranslated regions (UTRs) than CDS. After complete SNP filtering, REDItools2 achieved F1 scores of 0.845–0.865 in UTRs and the highest scores in introns (0.872–0.882). SPRINT retained the highest F1 scores in noncoding exons across all aligners (0.830–0.886) and in UTRs under BWA and STAR, whereas REDItools2 performed best in UTRs under HISAT2. Thus, the benefits of SNP annotation and the relative performance of RNA editing detection tools depended on both genomic context and alignment strategy. We additionally assessed the recovery of cell-population-specific RNA editing sites, which accounted for 10% of the input editing sites (Supplementary Fig. S5B). REDItools2 achieved the highest recall for these sites (0.761–0.920), whereas RED-ML showed substantially lower recall (0.134–0.188).

We further investigated how RNA editing level and read coverage influence detection performance under different levels of SNP annotation completeness (Supplementary Fig. S7). Recall generally increased with read coverage, although sensitivity to low-level editing varied substantially across tools. For sites with editing levels below 5% and read depth ≥100, REDItools2 maintained high recall (0.907–0.972), whereas JACUSA2 (0.337–0.414) and RED-ML (≤0.001) showed markedly reduced sensitivity. Without SNP filtering, REDItools2 and JACUSA2 exhibited particularly low precision for predictions with high estimated editing levels (≥50%). Complete SNP filtering substantially improved precision without affecting recall; for example, under STAR, REDItools2 precision increased from 0.084 to 0.886 for sites with estimated editing levels ≥50% and read depths of 50–99. In contrast, SPRINT maintained relatively high precision across most editing-level and coverage strata, with only modest improvements following SNP filtering. These results highlight the joint effects of editing level, read coverage and SNP annotation completeness on RNA editing detection accuracy.

Finally, computational efficiency differed substantially among pipelines, with JACUSA2 exhibiting the shortest runtime and REDItools2 requiring the longest runtime across the evaluated chromosomes (Supplementary Fig. S8). Together, these results demonstrate that RNA editing detection performance depends strongly on SNP annotation completeness, genomic context and the choice of aligner, highlighting the trade-offs between sensitivity, precision and computational efficiency across methods.

### Benchmarking genetic variant callers

We next evaluated germline variant calling performance using scVarSim-simulated scRNA-seq data with known SNP and indel ground truth. Four variant callers (GATK HaplotypeCaller [Poplin et al. 2017], Strelka2 [S. Kim et al. 2018], BCFtools [Danecek et al. 2021] and DeepVariant [Cook et al. 2023]) were benchmarked in combination with three aligners (BWA, STAR and HISAT2) at the pseudobulk level. Because the evaluated germline variant callers are not specifically designed to distinguish germline from somatic variants, predictions overlapping simulated somatic mutation sites were excluded from the SNP-calling evaluation rather than counted as false positives. To investigate the impact of incomplete RNA editing sites annotation, we ran all tools without RNA editing sites information and then filtered their calls using nested subsets comprising 0%, 25%, 50%, 75% or 100% of the simulated RNA editing sites positions (Fig. 4). We refer to this fraction as RNA editing annotation completeness. Performance was evaluated across three simulation replicates, with results pooled across four chromosomes within each replicate.

**Fig. 4.**
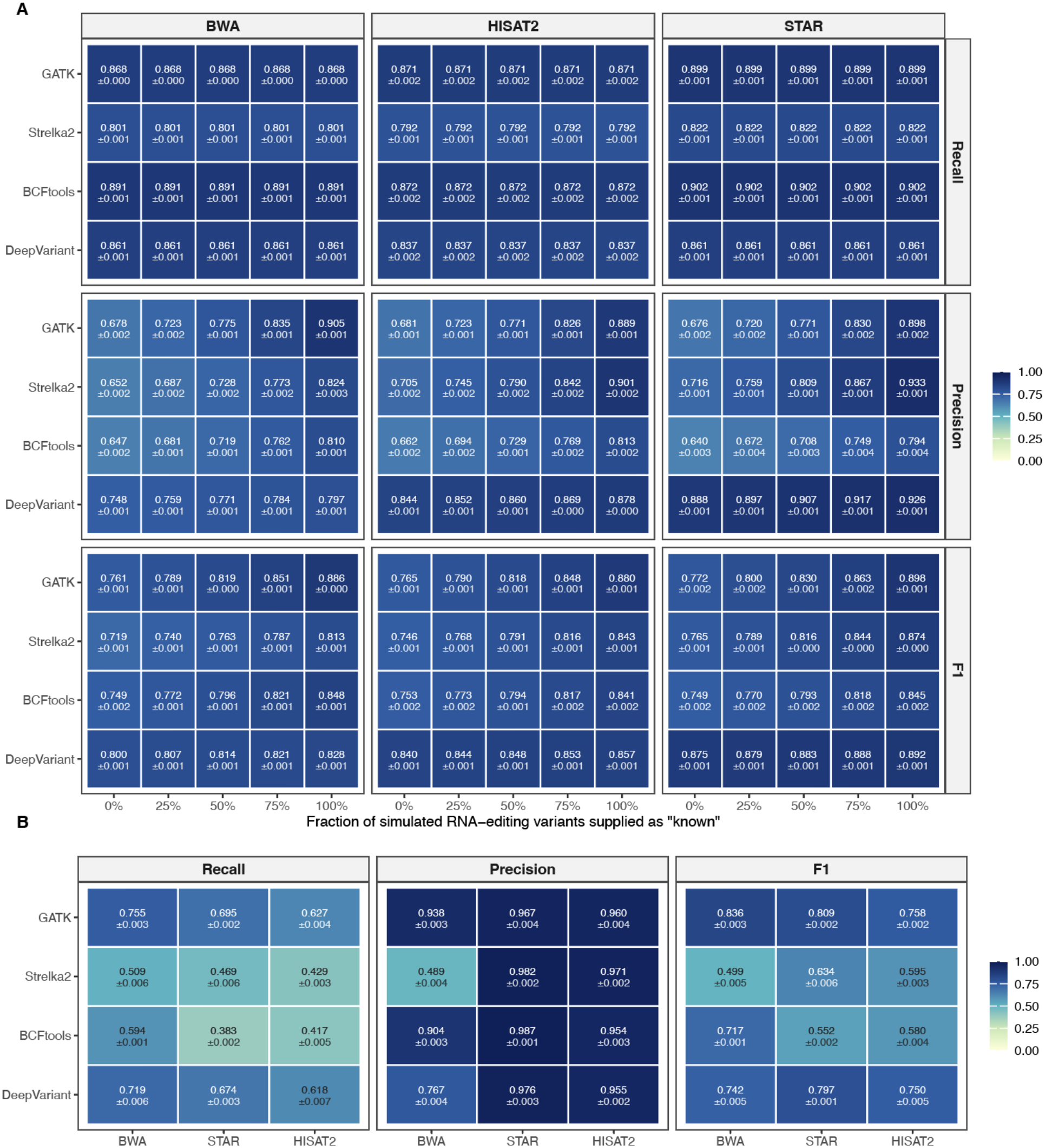
Benchmark of variant calling tools. (A) Pseudobulk germline SNP calling performance of GATK HaplotypeCaller, Strelka2, BCFtools and DeepVariant combined with three aligners (BWA, HISAT2 and STAR), evaluated across five levels of RNA editing annotation completeness (0%, 25%, 50%, 75% and 100%). All callers were run without prior RNA editing information, and predicted variants overlapping nested subsets of simulated RNA editing sites were subsequently removed. Heatmaps show recall, precision and F1 scores. Recall remained unchanged across annotation completeness levels because RNA editing site filtering removed only false-positive calls. (B) Recall, precision and F1 scores for germline indel detection using the same four callers and three aligners. For each of three simulation replicates, results were pooled across chromosomes 1, 2, 3 and 19. Heatmap values represent the mean ± standard deviation across replicates.

Without RNA editing site filtering, DeepVariant achieved the highest F1 scores across all three aligners (0.800–0.875), reflecting its comparatively high precision in the presence of RNA editing-induced mismatches (Fig. 4A). Increasing RNA editing annotation completeness progressively improved precision and F1 scores for all callers while leaving recall unchanged, as simulated SNP positions did not overlap with RNA editing sites. The largest improvements were observed for GATK HaplotypeCaller, whose F1 scores increased from 0.761–0.772 without filtering to 0.880–0.898 with complete RNA editing annotation. In contrast, DeepVariant showed more modest improvements (F1 = 0.800–0.875 versus 0.828–0.892), indicating greater robustness to incomplete editing annotation. Notably, with complete RNA editing annotation, GATK HaplotypeCaller achieved the highest F1 scores across all three aligners, demonstrating that the relative performance of SNP callers depends strongly on the completeness of available RNA editing annotations.

False-positive SNP calls revealed marked caller-specific susceptibility to RNA editing (Supplementary Fig. S9A; Supplementary Table 3). In the absence of filtering, simulated RNA editing sites accounted for approximately 73.2–77.8% of GATK HaplotypeCaller false positives, but only 24.3–36.6% of DeepVariant false positives across the three aligners. With increasing annotation completeness, editing-related false positives declined and the residual errors were increasingly dominated by calls mismapped to other chromosomes and, for some pipelines, other on-target errors. For example, inter-chromosomal mismapping accounted for approximately 78–91% of the residual GATK false positives after complete editing-site filtering. These results identify RNA editing as a major but method-dependent source of spurious germline SNP calls.

Nonetheless, filtering editing sites does not eliminate alignment-related errors.

The extent of RNA editing-induced confounding also differed substantially among genomic regions (Supplementary Fig. S10). Under STAR alignment, GATK HaplotypeCaller F1 increased from 0.782 to 0.961 in UTRs and from 0.771 to 0.916 in introns between 0% and 100% annotation completeness, compared with a smaller increase in CDS (0.920 to 0.948).

DeepVariant showed a more modest improvement in UTRs (0.928 to 0.949), consistent with its greater robustness to incomplete editing annotation. Performance in noncoding exons was particularly sensitive to aligner choice: even with complete editing annotation, DeepVariant F1 ranged from 0.397 under BWA to 0.835 under HISAT2 and 0.872 under STAR. These results indicate that editing-site filtering mitigates one source of error but does not eliminate differences associated with genomic context and alignment strategy.

We next stratified germline SNP detection by variant allele fraction (VAF) and read coverage (Supplementary Fig. S11). Recall generally increased with both allelic fraction and coverage, with low-VAF variants remaining difficult to recover at limited depth. Importantly, high coverage did not by itself resolve the false-positive signal caused by RNA editing. Under STAR alignment, among GATK HaplotypeCaller predictions with estimated VAFs of 0.15–0.30 and read depth ≥100, precision increased from 0.229 without editing-site filtering to 0.968 after complete filtering. DeepVariant generally maintained higher baseline precision in low-VAF strata, consistent with its stronger overall performance when editing annotations were incomplete. Together, these analyses show that RNA editing-induced mismatches can persist in deeply covered loci and especially complicate interpretation of lower-allele-fraction SNP calls.

For germline indel detection, GATK HaplotypeCaller achieved the highest overall F1 score under each aligner (0.758–0.836; Fig. 4B), primarily reflecting its higher recall. DeepVariant approached GATK HaplotypeCaller under STAR and HISAT2, whereas BCFtools and Strelka2 were generally more limited by sensitivity. Genomic-region-stratified analyses revealed additional heterogeneity (Supplementary Fig. S9B): GATK HaplotypeCaller achieved the highest F1 scores in UTRs across all three aligners (0.822–0.910), but its CDS performance was lower (0.413–0.574), reflecting reduced precision. In CDS, DeepVariant achieved the highest F1 under STAR (0.667), whereas BCFtools ranked highest under BWA (0.445) and Strelka2 ranked highest under HISAT2 (0.603). These regional differences show that overall indel-calling performance can obscure substantial variation in accuracy across genomic contexts.

### Benchmarking somatic SNV detection

Finally, we benchmarked somatic SNV detection using Monopogen (Dou et al. 2024) and SComatic (Muyas et al. 2024) on STARsolo-aligned (Kaminow et al. 2021) scRNA-seq reads, evaluating SComatic both with and without a panel of normals (PoN). Germline SNPs incorrectly identified as somatic SNVs were counted as false positives, as somatic mutation detection methods are specifically intended to distinguish somatic from germline variation. Of 4,800 designed somatic SNVs, 2,313 were observed in at least two cells and retained for evaluation. To quantify the effects of incomplete RNA editing annotation, predicted somatic SNVs were filtered post hoc using nested subsets representing 0%, 25%, 50%, 75% or 100% of the simulated editing sites (Fig. 5A).

**Fig. 5.**
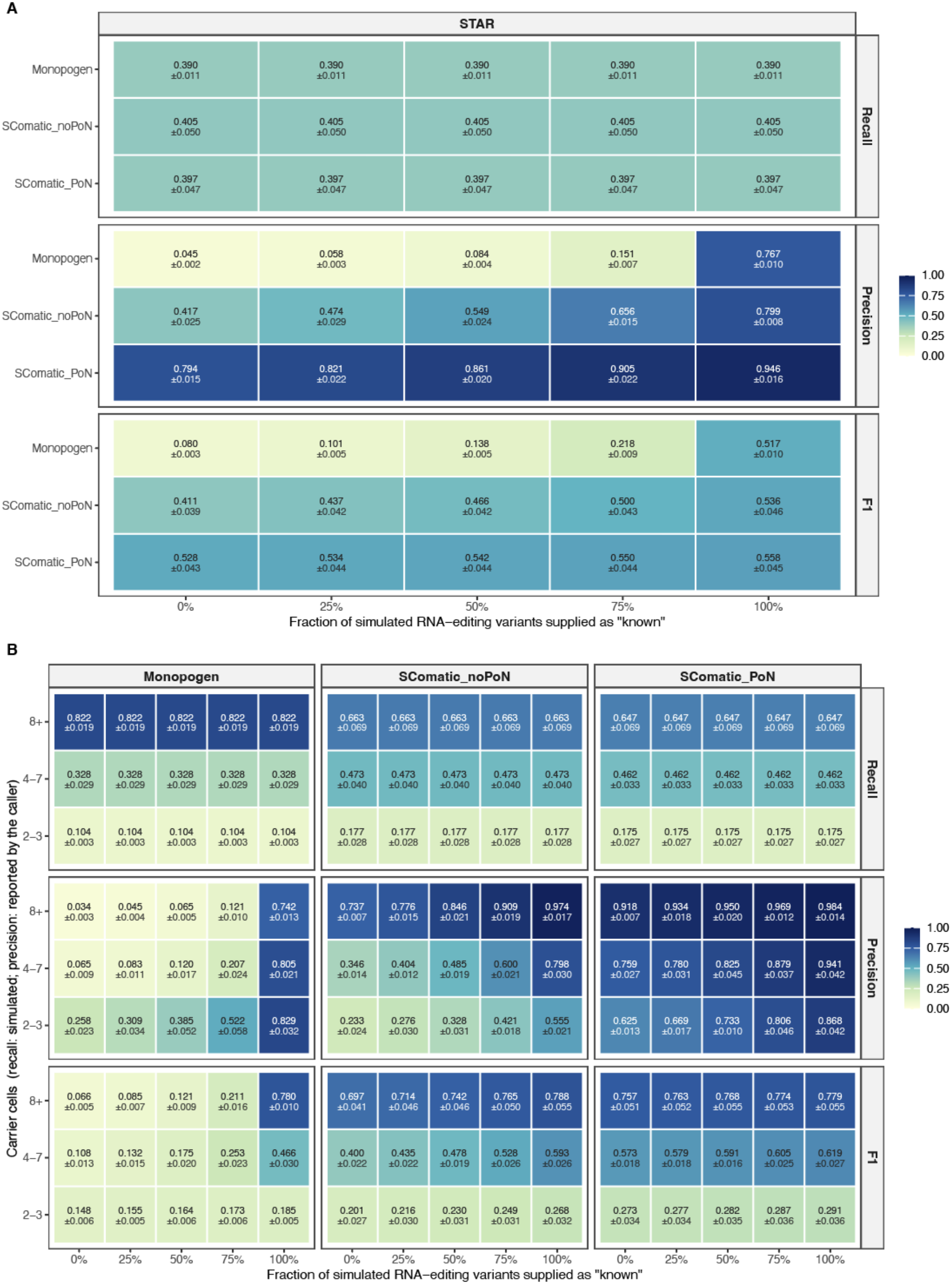
Benchmarking somatic SNV detection across RNA editing annotation completeness and mutation carrier-cell abundance. (A) Overall recall, precision, and F1 scores for Monopogen and SComatic, with SComatic evaluated with or without a panel of normals (PoN). Performance was assessed after post hoc removal of predicted SNVs overlapping nested subsets comprising 0%, 25%, 50%, 75% or 100% of simulated RNA editing sites. (B) Recall, precision, and F1 scores stratified by the number of mutation-carrying cells (2–3, 4–7 and ≥8). Recall was stratified by the simulated carrier-cell count, whereas precision was stratified by the carrier-cell count reported by each caller. Within each replicate, the values labeled F1 are harmonic means of these two values and are not standard F1 scores (Methods). Germline SNPs reported as somatic mutations were counted as false positives. Of 4,800 designed somatic SNVs, 2,313 were observed in at least two cells and retained for evaluation. All analyses used STARsolo alignments. Three independent simulation replicates were evaluated separately, pooling chromosomes 1, 2, 3 and 19 within each replicate. Values indicate mean ± standard deviation across replicates.

Somatic SNV recall was unaffected by post hoc editing-site filtering: Monopogen achieved a recall of 0.390, compared with 0.405 for SComatic without PoN and 0.397 for SComatic with PoN (Fig. 5A). Before filtering, precision was 0.045 for Monopogen and 0.417 for SComatic without a PoN. This difference is consistent with SComatic’s exclusion of candidates with significant alternative-allele support in multiple cell populations, which can suppress false somatic calls arising from shared RNA editing. Adding the PoN, which filters sites with recurrent non-reference signals in normal samples, increased SComatic precision to 0.794 even before editing-site filtering. With complete editing-site annotation, precision reached 0.767 for Monopogen, 0.799 for SComatic without a PoN and 0.946 for SComatic with a PoN. The corresponding F1 scores increased from 0.080 to 0.517 for Monopogen, from 0.411 to 0.536 for SComatic without a PoN and from 0.528 to 0.558 for SComatic with a PoN.

We further examined the effect of mutation carrier-cell abundance on detection (Fig. 5B). For mutations present in 2–3 cells, recall was 0.104 for Monopogen and 0.175–0.177 for SComatic. Recall increased with carrier-cell abundance, and Monopogen achieved higher sensitivity for mutations present in at least eight cells (0.822 versus 0.647–0.663 for SComatic). However, among predictions assigned to the ≥8-cell category, Monopogen precision remained lower even after complete editing-site filtering (0.742, compared with 0.974 for SComatic without PoN and 0.984 with PoN). Under complete filtering, the corresponding bin-wise F1 scores in the ≥8-cell category were 0.780 for Monopogen, 0.788 for SComatic without a PoN and 0.779 for SComatic with a PoN. In the 2–3-cell category, F1 scores remained low for Monopogen (0.185), SComatic without a PoN (0.268) and SComatic with a PoN (0.291). Together, these results show that removing editing-associated false positives improves prediction reliability but does not overcome the sensitivity limitations associated with mutations carried by few cells.

Genomic-region-stratified analyses revealed substantial variation in somatic SNV precision (Supplementary Fig. S12). Monopogen achieved relatively high baseline precision in coding sequences (0.763), rising to 0.957 with complete editing-site filtering. In contrast, baseline precision was much lower in UTRs (0.057), noncoding exons (0.006), intronic regions (0.003) and intergenic regions (0.027). Complete filtering substantially improved UTR precision (to 0.858), but precision remained limited in noncoding exons (0.105), introns (0.276) and intergenic regions (0.200), indicating that removal of editing-associated calls did not eliminate other errors. SComatic also benefited from editing-site filtering, particularly outside coding sequences, and PoN further improved precision. For example, in intronic regions, SComatic precision increased from 0.060 to 0.262 without PoN and from 0.316 to 0.703 with PoN as annotation completeness increased from 0% to 100%. These findings highlight the disproportionate difficulty of somatic SNV identification in noncoding regions and the complementary value of editing-site filtering and PoN.

To identify the sources of false-positive somatic calls, we distinguished ubiquitous and cell-population-specific simulated RNA editing events, germline SNPs, inter-chromosomal mismapping and other on-target errors (Supplementary Fig. S13; Supplementary Table 4). Without filtering, 98.6% of Monopogen false positives are simulated RNA editing sites, mostly ubiquitous events (97.6% of all false positives). Editing events also constituted most SComatic false positives, accounting for approximately 81.9% without PoN and 78% with PoN. Notably, cell-population-specific RNA editing accounted for 42.4% and 37.6% of all false positives in SComatic without and with PoN, respectively. This is consistent with cell-population-specific RNA editing resembling somatic variation. After complete editing-site filtering, germline SNPs accounted for 86.6% of remaining SComatic false positives without PoN and 47.7% with PoN, with the rest primarily attributable to other on-target errors and inter-chromosomal mismapping. Collectively, these analyses show that Monopogen is especially vulnerable to ubiquitous RNA editing, whereas the smaller residual false-positive sets produced by SComatic include a substantial contribution from cell-population-specific editing; annotation filtering and PoN mitigate these errors through complementary mechanisms.

## Discussion

In this study, we developed scVarSim, a unified simulation framework that generates realistic scRNA-seq reads with cell-level ground truth for SNPs, indels, somatic mutations and RNA editing events. By jointly modeling gene expression, genomic read coverage, transcript splicing, allele-specific expression, somatic clonal structures and sequencing-error profiles, scVarSim reproduces key characteristics of real scRNA-seq data. This framework enables systematic evaluation of variant-calling and RNA editing detection methods under conditions that are difficult to establish using experimental datasets.

Our benchmarks show that genetic variants and RNA editing sites are major sources of false positives in each other’s detection, so the accuracy of both depends substantially on annotation completeness. The relative performance of individual methods varied with the availability of reference annotations and across genomic contexts, suggesting that method rankings obtained under a single condition may not generalize across experimental settings. In somatic mutation detection, RNA editing filtering likewise improved precision, although sensitivity remained strongly dependent on the number of mutation-bearing cells. Moreover, confounding remained pronounced even at well-covered sites, particularly among low-allele-frequency variants, indicating that higher read coverage alone cannot reliably distinguish genetic variation from RNA editing. These findings indicate that genetic variant calling and RNA editing detection should not be treated as independent problems, and that each should incorporate annotations of the other.

Beyond benchmarking existing methods, scVarSim provides a flexible platform for investigating factors that are difficult to disentangle experimentally. Its ability to independently simulate germline variants, RNA editing events and clonally structured somatic mutations enables controlled evaluation of how sequencing characteristics and biological heterogeneity influence detection accuracy. Such analyses may facilitate the development of computational approaches that better distinguish genetic variation from post-transcriptional modifications and improve the detection of somatic mutations present in small cell populations.

Several limitations should be considered. First, all three simulation replicates were based on a single 10x Genomics 3′ scRNA-seq dataset from GM12878 and covered chromosomes 1, 2, 3 and 19. We selected GM12878 for its independently curated Genome in a Bottle germline call set. Refitting scVarSim to data from other donors and tissues would test the generality of the observed caller rankings. Second, we simulated an independent clonal phylogeny within each cell cluster, confining each somatic mutation to a single population. This assumption may favor SComatic, which used cluster labels to exclude candidates detected in multiple populations, over Monopogen, which was run without these labels. Allowing clones to span transcriptionally distinct populations would test how the two callers perform when true somatic mutations are shared across cell states.

In summary, scVarSim provides a ground-truth-aware framework for investigating the challenges of nucleotide-level inference from scRNA-seq data. Our findings emphasize the dependence of detection accuracy on annotation completeness and genomic context, while highlighting opportunities for developing more reliable methods for characterizing genetic and post-transcriptional variation from single-cell transcriptomes.

## Methods

### scVarSim overview

scVarSim is a reference data-driven simulation framework that generates synthetic single-cell RNA-seq (scRNA-seq) reads while providing ground truth for genetic variants, including single-nucleotide polymorphisms (SNPs), insertions and deletions (indels), and somatic mutations, as well as RNA editing events. Using aligned scRNA-seq reads as input, scVarSim jointly models gene expression, genomic read coverage, transcript splicing, allele-specific expression, somatic clonal structure, and sequencing error profiles. The simulation framework consists of three major stages: (1) preprocessing and empirical parameter estimation, (2) modeling of gene expression, read coverage, allelic structure and clonal structure, and (3) embedding of genetic variants, RNA editing events, and sequencing errors.

In the first stage, scVarSim processes the input BAM file and gene annotations to construct gene-by-cell and intergene-by-cell UMI count matrices. Genetic variants, RNA editing sites, and sequencing error profiles could be inferred from the input data or supplied by the user. In the second stage, scVarSim generates synthetic UMI count matrices and sequencing reads using models fitted to the reference data, while assigning allelic origins to reads and simulating somatic clonal structures within cell populations. In the third stage, genetic variants are embedded into the synthetic reads according to their haplotypic assignments and, for somatic mutations, clonal membership. RNA editing events are introduced probabilistically according to their site-specific editing levels and cell-population specificity, independently of haplotypic origin. Sequencing errors are incorporated using empirically estimated substitution profiles.

Throughout this process, scVarSim records reference- and alternative-allele-supporting read counts to construct ground-truth annotations at both single-cell and pseudobulk resolution.

### scVarSim method

The procedure below is for simulating data from UMI-based scRNA-seq technologies such as 10x Chromium (Zheng et al. 2017) and Drop-seq (Macosko et al. 2015).

#### 1. Pre-processing and empirical parameter estimation

To preprocess real scRNA-seq data for model training, scVarSim takes as input an aligned BAM file together with a gene annotation file in GTF format. To accurately capture the informative signals present in both gene-associated (‘genes’) and intergenic regions (‘intergenes’) of scRNA-seq data, scVarSim adopts the preprocessing strategy established in scReadSim. Using genomic coordinates from the annotation, the reference genome is partitioned into genes and intergenes. Aligned reads are then summarized into two matched feature-by-cell UMI count matrices: a gene-by-cell matrix and an intergene-by-cell matrix. These matrices share identical cell identities and column ordering.

Unless specified by the user, scVarSim infers genetic variants, RNA editing sites, and sequencing error profiles directly from the input scRNA-seq data. Alternatively, users may provide pre-computed genetic variants and RNA editing annotations or sequencing-error models. To infer nucleotide-level events, scVarSim enumerates mismatches between aligned reads and the reference genome and matches them to external reference databases according to genomic position and reference and alternative alleles. Matches to dbSNP, COSMIC, and DARNED are designated as ground-truth germline variants (SNPs and indels), somatic mutations, and RNA editing sites, respectively. These categories are defined to be mutually exclusive; when annotations overlap, events are assigned hierarchically to germline variants, followed by RNA editing sites and then somatic mutations. Sequencing errors are characterized from aggregated reads as position-specific nucleotide substitution probabilities across the read, yielding an empirical error profile for subsequent read simulation. The specific procedures used to infer genetic variants, RNA editing sites, and sequencing error profiles are described below.

Genetic variants are called from the input BAM file using bcftools (v1.21; mpileup followed by call -mv), with allele frequencies (AFs) estimated from reads aggregated across all cells. Variant calls are then intersected with external reference databases: sites matching dbSNP are designated as germline SNPs or indels, whereas sites matching COSMIC are designated as somatic mutations. For simulation, variants with AF > 0.9 are classified as homozygous, whereas those with lower AF are treated as heterozygous. When haplotype information is unavailable, heterozygous variants are randomly assigned to one of the two alleles.

Alternatively, users may provide variants with predefined allelic assignments to specify particular haplotype configurations.

Candidate RNA editing sites are identified from the input BAM file using samtools mpileup, with minimum base and mapping quality thresholds of 20. Sites supported by at least three reads carrying the reference allele and three reads carrying the alternative allele are retained and intersected with DARNED to define a high-confidence set of RNA editing sites. For each retained site, the corresponding RNA editing level is estimated from the same input BAM file.

Sequencing error profiles are estimated from the input reads using the fgbio ErrorRateByReadPosition function, which calculates position-specific nucleotide substitution probabilities across read cycles. Known variant and RNA editing sites are not masked in this step. The resulting substitution matrix is used to introduce sequencing errors into the simulated reads

#### 2. Modeling of gene expression, read coverage, allelic structure, and clonal structure

To generate the gene- and intergene-by-cell UMI count matrices for synthetic cells, scVarSim trains the count simulator scDesign2 (Sun et al. 2021) on the pre-processed gene- and intergene-by-cell UMI count matrices from real data, respectively. Specifically, scDesign2 involves two steps: (1) model fitting on the real data count matrix and (2) generation of a synthetic count matrix by sampling synthetic cells from the fitted model. Using scDesign2, scVarSim generates synthetic gene-by-cell and intergene-by-cell count matrices from the real gene-by-cell and intergene-by-cell count matrices, respectively. Since scDesign2 requires cells to be in discrete cell populations, scVarSim addresses this requirement by pre-clustering the cells using the gene-by-cell count matrix and Louvain clustering (in the Seurat R package [Hao et al. 2024]) if cells do not have predefined cell population labels.

Based on the synthetic gene- and intergene-by-cell UMI count matrices together with the original input BAM file, scVarSim trains the read simulator scReadSim (Yan et al. 2023) to generate realistic synthetic scRNA-seq reads. For 10x Genomics data, each paired-end read consists of one read (read 2) containing the RNA sequence information and a barcode read (read 1) encoding the cell barcode and UMI. For each feature (gene or intergene) in each synthetic cell, scReadSim samples real UMIs from the input data with replacement and, for each sampled UMI, resamples the associated read 2 start positions (with small random positional shifts). However, because scReadSim does not explicitly model transcript splicing structure, scVarSim extends this framework to preserve transcript splicing patterns.

Specifically, for each simulated read 2, instead of reconstructing synthetic reads from contiguous genomic intervals in scReadSim, scVarSim randomly samples an exon-block structure from real reads with the same genomic start position and assembles the synthetic sequence accordingly. In parallel, synthetic read 1 is generated by concatenating a simulated cell barcode and UMI and is paired with the corresponding synthetic read 2.

To model allele-specific expression, scVarSim samples a single allelic expression ratio for each gene or intergene from an empirical reference distribution. For the simulations presented in this study, the distribution was derived from King et al. (2026). For each gene or intergene in each cell, scVarSim groups reads by UMI and samples one haplotype per group according to the allelic ratio of that gene or intergene. All reads in the group therefore share the same allelic origin. Haplotype assignments are obtained from phased variant annotations when available; otherwise, heterozygous variants are randomly assigned to one of the two haplotypes. This procedure enables the simulation of gene-level allelic imbalance while preserving haplotypic consistency within individual reads.

To simulate somatic mutations with clonal structure, scVarSim generates an independent clonal phylogeny for each cell population (cluster), ensuring that each somatic mutation is confined to a single cell population. The cell-population labels are established during the gene expression modeling step, where Louvain clustering is applied to the reference gene expression matrix when predefined labels are unavailable, and the resulting labels are assigned to simulated cells. For each cell cluster containing N cells, the number of terminal nodes (leaves), L, was determined by rounding √(N/20) to the nearest integer, with a minimum of 3 and a maximum of 8 leaves. Following SimSCSnTree (Mallory and Nakhleh 2022), tree topologies are generated using the Aldous beta-splitting model (β = 0, corresponding to the Yule model), with branch lengths sampled from an exponential distribution with mean 1. Both internal and terminal nodes represent clones. Following the cell-to-clone assignment framework of cardelino (McCarthy et al. 2020), clone proportions are sampled from a symmetric Dirichlet distribution (α = 1), and cells are assigned to clones through multinomial sampling.

Under the infinite-sites assumption (Posada 2020), each somatic mutation arises on a single branch and is inherited by all cells belonging to that clone and its descendant clones.

Following an approach adapted from SimSCSnTree, mutations are allocated to branches with probabilities proportional to branch length, using multinomial sampling to maintain a fixed total number of mutations. Branch weights are further adjusted by the relative population size to distribute mutations across cell populations proportionally to their cell counts. Mutation positions are sampled uniformly from expressed candidate sites, excluding positions overlapping other simulated variant classes. To ensure that each mutation is observable in the simulated data, selected sites must have at least one alternative-allele-supporting read from the corresponding carrier cells. Mutations are introduced into reads originating from the mutation-bearing haplotype (haplotype 0) in these cells. For each mutation, scVarSim records both the true carrier cells, defined by clonal inheritance, and the observed carrier cells, defined as those with at least one alternative-allele-supporting read.

#### 3. Embedding of genetic variants, RNA editing sites, and sequencing errors

For simplicity, we use the term *read* to refer to the synthetic read 2 (RNA sequence read). For each synthetic read *r_ij_*, corresponding to the *i*-th read in cell *j*, scVarSim records its genomic interval *t_ij_*, strand *s_ij_*, and alleles *l_ij_* ∈{0, 1}.

The embedding of genetic variants, RNA editing events, and sequencing errors is performed in the following order.

a) For each gene or intergene *g*, scVarSim samples an allelic expression ratio *a_g_* from the empirical reference distribution. Within each cell, scVarSim groups reads assigned to *g* by UMI and samples one of the two haplotypes for each group according to *a_g_*. All reads *r_ij_* in the group share the sampled haplotype as their allelic origin *l_ij_*. Given the genomic interval *t_ij_* of *r_ij_*, scVarSim identifies all preprocessed SNPs, indels, somatic mutations, and RNA editing sites whose genomic coordinates overlap the read interval. From the overlapping events, scVarSim retains only those whose strand annotation matches *s_ij_* and whose allelic assignment is consistent with the read’s allele *l_ij_*. RNA editing sites are allowed on both alleles, whereas heterozygous SNPs, indels, and somatic mutations are restricted to the assigned allele.
b) For each retained event *v*, scVarSim computes its relative position within the read sequence, denoted as *p_v_*.
c) Indels are embedded first to ensure coordinate consistency. For each indel satisfying the criteria in steps (a)–(b), the read sequence is modified according to the alternative allele. After indel insertion or deletion, the relative positions *p_v_* of downstream genetic variants and RNA editing sites within the same read are updated accordingly.
d) Sequencing errors are optionally introduced according to empirically estimated, position-specific nucleotide substitution profiles. For each read position *k* with reference nucleotide *n*, scVarSim defines the total sequencing error probability *p_k_* as the sum of the empirically estimated substitution probabilities from the reference nucleotide *n* to the three alternative nucleotides at that position. Using *p_k_*, scVarSim first samples whether a sequencing error occurs at position *k*. Conditional on an error occurring, the reference nucleotide *n* is replaced by one of the remaining three nucleotides, sampled from the normalized empirical substitution distribution *P*_*error*_(⋅∣*n*, *k*). Base quality (Phred) scores are then computed as *Q*_*k*_ =− 10*log*_10_(*p*_*k*_) and subsequently encoded as ASCII characters using the standard FASTQ convention (Phred+33), ensuring compatibility with downstream alignment and analysis tools.
e) For each SNP, somatic mutation, or RNA editing site *v* overlapping read *r*_*ij*_, the nucleotide at position *p*_*v*_ is changed only if it still matches the reference allele.

a. If *v* is a SNP, the nucleotide is replaced by the alternative allele.
b. If *v* is a somatic mutation: each somatic mutation is assigned to a clone and inherited by its descendant clones, according to the simulated clonal phylogeny. In cells belonging to these clones, the alternative allele is introduced only into reads from the haplotype carrying the mutation. Each somatic mutation is restricted to a single cell population.
c. If *v* is an RNA editing site, the nucleotide is edited from the reference allele to the edited allele with probability equal to the site-specific RNA editing level α_*v*_. Editing is sampled independently for each read. By default, all RNA editing sites are modeled as ubiquitous, with editing introduced probabilistically into reads from all cell populations. scVarSim also supports cell-population-specific RNA editing, in which each designated site is assigned to a randomly selected cell population. For these sites, editing is restricted to reads originating from the assigned cell population, whereas reads from all other cell populations remain unedited at the corresponding positions.

f) For each SNP, indel, somatic mutation, and RNA editing site, scVarSim records the number of reads supporting the reference and alternative alleles at both the pseudobulk and single-cell levels. RNA editing levels and allelic ratios are calculated as

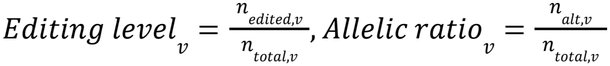

g) The mutated read sequences and corresponding quality scores are written to FASTQ files. Ground-truth annotations, including per-cell RNA editing levels and SNP/indel/somatic mutation allelic ratios, are output alongside the simulated reads.

In summary, scVarSim outputs (i) paired FASTQ files containing synthetic scRNA-seq reads, (ii) a matched feature-by-cell UMI count matrix, (iii) RNA editing ground-truth matrices at both the single-cell and pseudobulk levels, and (iv) per-site allelic ratio matrices for SNPs, indels, and somatic mutations at both the single-cell and pseudobulk levels. Together, these outputs enable comprehensive and controlled benchmarking of RNA editing detection and variant calling methods under realistic single-cell conditions with known ground truth.

### Preprocessing of GM12878 scRNA-seq data

The GM12878 10x Genomics Chromium 3′ v2 scRNA-seq data were generated by Osorio et al. (2019) (SRA: SRR8551677). We retained the first 26 nt of read 1 (16-nt cell barcode and 10-nt UMI) and the first 96 nt of read 2 (cDNA). Template-switch oligonucleotide and 3′ poly(A) sequences were trimmed from read 2 using cutadapt v5.2 (Martin 2011), and the processed reads were aligned to GRCh38.p13 with STAR v2.7.10b in STARsolo mode. Two classes of reads were excluded from the input BAM files to simplify read reconstruction. First, we removed reads that were both soft-clipped and spliced, because the ambiguous genomic origin of the soft-clipped sequence prevents reliable assignment of ground truth. Second, we excluded reads spanning introns longer than 10 kb.

### Construction of ground truth for benchmarking

To avoid circularity in benchmarking, we defined ground truth using independent, high-confidence external reference datasets rather than calls generated by the methods being evaluated. Benchmarking was performed using scVarSim trained on 10x Genomics 3′ scRNA-seq data from the human lymphoblastoid cell line GM12878. Ground-truth SNPs and indels, RNA editing sites, and somatic mutations were constructed separately as described below.

SNPs and indels. Ground-truth germline variants were obtained from the phased GM12878 variant calls generated by the Genome in a Bottle (GIAB) Consortium. Variants were restricted to sites covered by at least three reads in the input scRNA-seq data to ensure that they were observable under the simulated coverage profile. Genomic coordinates, reference and alternative alleles, and haplotype assignments were obtained from the GIAB call set. To model allele-specific expression, an allelic ratio was sampled for each gene from an empirical distribution derived from (King et al. 2026), and the same ratio was assigned to all heterozygous variants within that gene.

RNA editing sites. Candidate RNA editing sites were obtained from the DARNED database. Because DARNED annotations were originally reported on the hg19 reference genome, genomic coordinates were converted to GRCh38 using liftOver (Hinrichs et al. 2006). We retained sites covered by at least three reads on the annotated strand in the input GM12878 scRNA-seq data.

Genomic coordinates and reference and edited alleles were obtained from DARNED, whereas site-specific RNA editing levels were sampled from an empirical distribution derived from the same data. RNA editing was modeled independently of haplotypic origin. For benchmarking, 10% of the input RNA editing sites were randomly selected and designated as cell-population-specific, whereas the remaining 90% were modeled as ubiquitous across all cell populations.

Somatic mutations. Candidate somatic SNVs were obtained from the COSMIC v104 GRCh38 catalog. Candidate sites were restricted to biallelic single-nucleotide substitutions with a pseudobulk coverage of at least 10 reads in the simulated data, and sites overlapping ground-truth germline variants or RNA editing sites were excluded. For each chromosome, 200 coding and 200 non-coding SNVs were randomly sampled. Each mutation was assigned to a single allele and restricted to one selected cell population.

### Benchmark of RNA editing detection tools

RNA editing detection benchmarking was performed using scVarSim-simulated scRNA-seq reads with known ground-truth editing sites. Synthetic reads were aligned to the reference genome using three representative aligners: STAR (v2.7.10b), BWA (v0.7.18), and HISAT2 (v2.2.0). For STAR, paired read1 (barcode/UMI) and read2 (RNA sequence) FASTQ files were aligned using STARsolo. BWA was run in MEM mode for general benchmarking, and additionally in ALN/SAMSE mode to generate BAM files compatible with RED-ML. HISAT2 was executed in single-end mode on read2 using default parameters. All BAM files were coordinate-sorted and indexed using samtools (v1.19.2). All tools were run using one CPU core.

RNA editing detection was carried out using four established pipelines: REDItools2 (v2.0), JACUSA2 (v2.0.4), SPRINT (v0.1.8), and RED-ML. REDItools2 was run in single-sample mode on each aligned BAM file. SPRINT was applied using sprint_from_bam.py with an hg38 repeat annotation. JACUSA2 was executed in call-1 mode after recomputing MD tags with samtools calmd. RED-ML was run using its standard workflow with auxiliary resources, including Alu repeat annotations, and simple repeat tracks.

For REDItools2, JACUSA2, and SPRINT, a minimum mapping quality of 20 and a minimum base quality of 30 were enforced. RED-ML does not support user-defined base or mapping quality thresholds and was run with its default internal filters.

To evaluate the impact of incomplete germline SNP annotation on RNA editing detection, we assessed five levels of SNP annotation completeness (0%, 25%, 50%, 75%, and 100%). All RNA editing detection tools were executed without access to the simulated ground-truth SNP positions. Predicted RNA editing sites from each pipeline were subsequently filtered by excluding calls overlapping the corresponding SNP positions. This position-based filtering was applied identically to all tools. Because simulated SNP positions did not overlap with ground-truth RNA editing sites, SNP filtering affected precision but not recall. Performance was evaluated independently for three simulation replicates, pooling chromosomes 1, 2, 3, and 19 within each replicate, and results were summarized as the mean ± standard deviation across replicates.

Predicted RNA editing sites from each aligner–caller combination were standardized to a unified representation defined by chromosome, genomic position, reference allele, and alternative allele, and evaluated against scVarSim ground truth. Ground-truth RNA editing sites were restricted to simulated RNA editing events with adequate pseudobulk read support (edited reads ≥ 3 and total depth ≥ 6). Performance was evaluated after applying identical coverage filtering criteria to all aligner–caller combinations (default: edited reads ≥ 3 and total depth ≥ 6).

To further assess RNA editing detection performance across editing levels and read coverage, we stratified recall and precision jointly by RNA editing level and read coverage (Supplementary Fig. S7). For this analysis, we applied relaxed thresholds of at least one alternative-supporting read (AC ≥ 1) and a minimum read depth of two (DP ≥ 2). Recall was evaluated using bins defined by ground-truth editing levels and read depths, whereas precision was evaluated using bins defined by caller-estimated editing levels and read depths.

### Benchmark of variant calling tools

Germline variant calling performance was evaluated using scVarSim-simulated scRNA-seq reads containing ground-truth SNPs, indels, and somatic mutations. Four widely used germline variant callers were benchmarked: DeepVariant (v1.4.0), GATK HaplotypeCaller (GATK v4), BCFtools (v1.21), and Strelka2 (v2.9.10), in combination with STAR, BWA, and HISAT2, using the same alignment strategies described for RNA editing detection. All tools were run using eight CPU cores where supported.

Prior to variant calling, read groups were added to all BAM files using GATK AddOrReplaceReadGroups. For spliced alignments generated by STAR and HISAT2, BAM files were further processed using GATK SplitNCigarReads to produce RNA-aware alignments suitable for variant calling.

GATK HaplotypeCaller was run on the processed BAM files with a minimum mapping quality of 20 and a base quality threshold of 30. Strelka2 was executed in RNA mode (--rna) using configureStrelkaGermlineWorkflow.py. Only variants with FILTER=PASS were retained for evaluation. BCFtools variant calling was performed using bcftools mpileup with a minimum mapping quality of 20, minimum base quality of 30, and a maximum read depth of 1,000,000, followed by bcftools call -mv.

DeepVariant was executed using a Singularity container with a customized RNA-seq model trained on GTEx data (DeepVariant-inception_v3-1.4.0+data-rnaseq_standard). All BAM files were processed using the WES model type, and variant calling was performed with multi-shard execution. Output VCF files were compressed and indexed using bcftools.

To ensure consistent variant representation across callers, both the ground-truth VCF and all query VCFs were subjected to unified normalization and filtering procedures prior to evaluation. All VCF files were first compressed and indexed if necessary. Indels were then left-aligned and trimmed using bcftools norm with the reference genome, producing normalized VCFs with harmonized representations across methods. Following normalization, both truth and query VCFs were filtered to retain only variants with FILTER=PASS, restricting evaluation to high-confidence calls.

Germline SNP and indel calling performance was evaluated by comparing predicted variants with scVarSim ground truth using exact matching of chromosome, genomic position, reference allele, and alternative allele. Ground-truth SNPs were restricted to simulated germline variants with an allele fraction greater than 0.1 and a minimum pseudobulk read depth of 2, whereas ground-truth indels were required to have a minimum read depth of 2. Simulated SNPs with VAF ≤0.1 were therefore present in the reads but outside the evaluation set, and calls matching them were counted as false positives. These calls were rare: 1–45 per caller–aligner combination across the three replicates, or at most 0.34% of false-positive SNP calls (Supplementary Table 3). To investigate the impact of incomplete RNA editing annotation on SNP detection, all variant callers were run without access to the simulated RNA editing annotations, and predicted SNPs were subsequently filtered using nested subsets containing 0%, 25%, 50%, 75%, or 100% of simulated RNA editing positions. The same post hoc position-based filtering procedure was applied to all caller–aligner combinations. Because simulated RNA editing positions did not overlap with ground-truth germline SNPs, filtering removed only false-positive predictions and did not alter recall. Performance was evaluated separately for three simulation replicates, pooling the four chromosomes within each replicate. Because the evaluated germline variant callers are not necessarily designed to distinguish germline from somatic variants, simulated somatic mutation sites were excluded from the germline variant calling evaluation rather than counted as false positives.

Somatic SNV detection performance was evaluated using Monopogen and SComatic on STARsolo-aligned scRNA-seq reads, with SComatic assessed both with and without a panel of normals (PoN). Predicted somatic SNVs overlapping simulated germline SNPs were counted as false positives, reflecting the objective of somatic mutation detection to distinguish somatic from germline variants. To investigate the impact of RNA editing annotation completeness, predicted somatic SNVs were post hoc filtered against nested subsets containing 0%, 25%, 50%, 75%, or 100% of simulated RNA editing positions. The simulated ground-truth RNA editing annotations were not supplied to either caller during variant detection. Of the 4,800 designed somatic SNVs, 2,313 were observed in at least two cells and retained for benchmarking; sites observed in only one cell were excluded from both ground-truth and predicted call sets. Performance was further stratified by mutation carrier-cell abundance using three groups: 2–3, 4–7, and ≥8 cells. Recall was stratified according to the number of observed carrier cells in the simulation ground truth, whereas precision was stratified according to the carrier-cell count reported by each caller. F1 scores were calculated as the harmonic mean of the corresponding precision and recall values.

For each of three independent simulation replicates, results were pooled across chromosomes 1, 2, 3, and 19, and the mean ± standard deviation was reported.

For SComatic, reads were separated by cell population using SplitBamCellTypes (--max_nM 5, --max_NH 1, --min_MQ 20, --n_trim 0), followed by BaseCellCounter with minimum mapping and base qualities of 20 and 30, respectively. Somatic SNVs were then identified using the two-stage BaseCellCalling procedure with no RNA editing database, with the PoN additionally supplied in the PoN-informed setting. Monopogen was run using the featureInfo, cellScan, and LDrefinement steps with the phased 1000 Genomes GRCh38 reference panel. Both pipelines were run with eight processes or threads.

### Validation of simulated data

#### Gene expression validation

To assess whether scVarSim preserves expression-level characteristics of real scRNA-seq data, we performed count-level comparisons between synthetic and real datasets at both the feature and cell levels. At the feature level, we evaluated distributions of summary statistics computed across cells for each feature, including mean expression, variance, coefficient of variation, and feature-level zero proportion, defined as the fraction of cells in which the feature had zero observed UMIs. At the cell level, we examined distributions of library size per cell and cell-level zero proportion, defined as the fraction of features with zero counts within each cell.

To assess correlation structure, we computed pairwise Pearson correlations among the top 100 most highly expressed genes in both real and synthetic data and visualized them as heatmaps. We further compared low-dimensional structure by performing PCA followed by UMAP on concatenated real and synthetic gene-by-cell count matrices. UMAP was constructed using the top 30 principal components, and cells were labeled by data source. Mixing between real and synthetic cells was quantified using the median integration local inverse Simpson’s index (miLISI; Korsunsky et al. 2019) across cells (see “Evaluation metrics”).

#### Haplotype validation

We evaluated the haplotype structure of simulated reads using WhatsHap (v2.8). For each chromosome, heterozygous SNPs and their haplotype assignments were obtained from the simulator’s ground-truth annotations, which were based on phased Genome in a Bottle (GIAB) GM12878 variants. Two VCF files were constructed: an unphased VCF containing heterozygous genotypes (0/1) and a ground-truth phased VCF containing the corresponding haplotype assignments (0|1 or 1|0). WhatsHap phase was applied to the simulated BAM files using the unphased VCF and GRCh38 reference genome, with the --ignore-read-groups option and a minimum mapping quality of 20. The same procedure was applied to the real GM12878 BAM files using the corresponding heterozygous variants. Phased outputs were compared with the ground-truth haplotypes using WhatsHap compare. Phasing yield was defined as the proportion of input heterozygous SNPs successfully phased by WhatsHap, and phase-block sizes were quantified as the number of heterozygous SNPs within each block containing at least two variants. Simulated phasing yields were averaged across the three replicates for each chromosome, whereas real-data phasing was evaluated once per chromosome.

#### Validation of variant allele frequencies

To evaluate the accuracy of nucleotide-level event embedding, we compared ground-truth VAFs recorded during simulation with observed VAFs independently estimated from aligned simulated reads at the pseudobulk level. Observed VAFs were calculated from STAR aligned simulated BAM files using nucleotide-level read counts obtained with pysam. Bases with Phred quality scores below 15 were excluded. For RNA editing sites, only reads matching the annotated strand were included, whereas all covering reads were considered for SNPs and somatic SNVs. Observed VAFs were defined as the number of alternative-allele-supporting reads divided by the total number of qualifying reads covering each site. Ground-truth and observed measurements were matched within each chromosome and simulation replicate before pooling. Concordance was evaluated separately for RNA editing sites, SNPs and somatic SNVs using Pearson and Spearman correlation coefficients.

#### Validation of splice-junction usage

To determine whether scVarSim preserves transcript splicing patterns, we compared splice-junction-spanning read counts between real and simulated BAM files. Junctions were identified from skipped-reference operations (N) in aligned read CIGAR strings and represented by their chromosome and intron start and end coordinates.

Unmapped, secondary and supplementary alignments were excluded using samtools view -F 0x904, and only reads with mapping quality ≥30 were retained. Junctions spanning introns shorter than 30 bp were excluded to avoid artifacts caused by short alignment gaps. For each junction detected in both real and simulated datasets, the number of supporting reads was counted independently. Read counts were compared using Pearson and Spearman correlations calculated on the original count scale, with logarithmic axes used for visualization. Each chromosome–replicate combination was evaluated separately before pooling the matched junction observations.

#### Validation of allele-specific expression

Gene-level allele-specific expression was independently quantified from simulated reads using phASER (v1.2.0). For each chromosome and simulation replicate, phased heterozygous SNPs from the ground-truth VCF were provided to phASER together with the aligned simulated BAM file. phASER was run in single-end mode with a minimum mapping quality of 30, minimum base quality of 13 and inclusion of unphased variants. Haplotype-specific read counts were aggregated to the gene level using phaser_gene_ae.py and the corresponding gene intervals, retaining genes supported by at least 20 haplotypic reads. The observed gene-level allelic ratio was calculated as aCount/(aCount + bCount), where aCount and bCount represent the numbers of reads assigned to the two haplotypes. These estimates were compared with the ground-truth gene-level allelic ratios sampled by scVarSim, with haplotype orientation matched between the two measurements.

Concordance was evaluated using Pearson and Spearman correlations across matched gene–replicate observations.

#### Validation of position-specific mismatch profiles

To evaluate whether scVarSim reproduces the empirical sequencing error patterns of real scRNA-seq data, we compared position-specific nucleotide mismatch profiles between real and simulated reads. Mismatch profiles were estimated from the input scRNA-seq BAM files using fgbio ErrorRateByReadPosition, which calculates nucleotide substitution rates at each sequencing cycle relative to the reference genome. For validation, nucleotide mismatch rates were compared between real and simulated data across the 96-bp read length. Because mismatches relative to the reference genome may arise from genuine genetic variants and RNA editing events in addition to sequencing errors, these profiles were interpreted as overall nucleotide mismatch patterns rather than sequencing errors alone.

## Evaluation metrics

● Precision, Recall, and F1 score

For RNA editing detection and genetic variant calling benchmarks, performance was evaluated at the site level by comparing predicted events against scVarSim ground truth. Let *TP* denote the number of true positives, *FP* the number of false positives, and *FN* the number of false negatives. Precision, recall, and F1 score were defined as

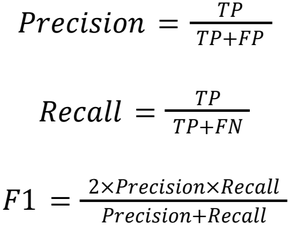

In Fig. 5B and Supplementary Figs. S7 and S11, recall and precision were grouped using simulated and caller-reported values, respectively. Because the two groups may contain different sites, their harmonic mean is not a standard F1 score.

● miLISI

To quantify how well synthetic cells mix with real cells in low-dimensional embeddings, we used the integration local inverse Simpson’s Index (iLISI). For each cell, iLISI measures the effective number of datasets represented in its local neighborhood. An iLISI value of 1 indicates that all neighboring cells originate from a single dataset, whereas an iLISI value of 2 indicates equal representation from two datasets, corresponding to perfect mixing. Global mixing performance was summarized using the median iLISI (miLISI) across all cells, with values closer to 2 indicating near-perfect integration between real and synthetic datasets

### Genomic-context annotation

Genomic regions were annotated using GENCODE v42 (primary assembly). Gene, exon, coding sequence (CDS), and untranslated region (UTR) annotations were converted into non-overlapping genomic intervals. Each ground-truth site and predicted genetic variant or RNA editing site was assigned to one of five mutually exclusive categories according to the following precedence: CDS, UTR, noncoding exon, intronic, and intergenic. Noncoding exons were defined as annotated exonic regions outside CDS and UTR intervals, intronic regions as positions within gene boundaries but outside annotated exons, and intergenic regions as positions outside annotated gene boundaries. The same coordinate-based annotation procedure was applied to ground-truth sites and predictions to ensure consistent genomic classification.

## Data availability

● 10x Genomics 3′ scRNA-seq data from the human lymphoblastoid cell line GM12878 (GEO accession number GSM3596321)
● The reference genome file (assembly version GRCh38.p13) was obtained from GENCODE: https://ftp.ebi.ac.uk/pub/databases/gencode/Gencode_human/release_42/
● Reference RNA editing site annotations: Human reference RNA editing sites were downloaded from DARNED at https://darned.ucc.ie/static/downloads/hg19.txt
● Reference SNPs: Human SNPs annotations were retrieved from dbSNP, available at https://ftp.ncbi.nih.gov/snp/organisms/human_9606_b151_GRCh38p7/VCF/00-common_all.vcf.gz
● Reference somatic mutation database (COSMIC): Coding variants: https://cancer.sanger.ac.uk/cosmic/download/cosmic/v104/genomescreensmutantvcfnormal Non-coding variants: https://cancer.sanger.ac.uk/cosmic/download/cosmic/v104/noncodingvariantsvcfnormal
● Repeat and problematic regions: Repeat annotations were downloaded from http://hgdownload.soe.ucsc.edu/goldenPath/hg38/database/rmsk.txt.gz
● GM12878 GIAB high-confidence variant calls: https://ftp-trace.ncbi.nlm.nih.gov/ReferenceSamples/giab/release/NA12878_HG001/NISTv3.3.2/GRCh38/
● Source Data files sufficient to generate the figures and Supplementary Figs. are provided with this paper through Zenodo: https://doi.org/10.5281/zenodo.25065467.

## Code availability

The scVarSim package is available at https://github.com/gxiaolab/scVarSim. The tutorials are available at https://github.com/gxiaolab/scVarSim/tree/main/tutorials. In the tutorials, we described the input and output formats, simulation parameters and example data for each functionality of scVarSim. The source code for reproducing the results is available in the Zenodo repository at: https://doi.org/10.5281/zenodo.25065467.

