## Supplementary Figures for "scVarSim enables nucleotide-resolution simulation of single-cell transcriptomes"

### Supplementary Information

#### Supplemental Tables

##### Supplementary Table 1. Genomic annotation and repeat-element distributions of input and scVarSim-simulated genetic variants and RNA editing sites.

Counts of SNPs, indels, somatic SNVs and RNA editing sites, stratified by genomic region and repeat-element annotation across chromosomes 1, 2, 3 and 19. The *Input* column reports the number of input sites, whereas *Rep1–Rep3* report the numbers of simulated sites in each replicate, pooled across the four chromosomes. The *Union of 12* column reports the number of unique genomic sites across all 12 chromosome–replicate simulations (four chromosomes × three replicates). A site was considered simulated if at least one read carried the alternative allele. RNA editing sites were further classified as ubiquitous or cell-population-specific. These categories were mutually exclusive within each replicate but could overlap across replicates because editing categories were assigned independently for each replicate. Consequently, of the 41,704 unique simulated RNA editing sites, 41,562 were classified as UB and 3,364 as CP in at least one replicate, with 3,222 sites appearing in both categories across different replicates. Total counts include all annotation categories, including those omitted from the figure.

##### Supplementary Table 2. Sources of false-positive RNA editing calls across germline SNP annotation completeness.

Absolute counts and relative contributions of false-positive RNA editing calls for four RNA editing detection tools (REDItools2, JACUSA2, RED-ML, and SPRINT) combined with three aligners (BWA, HISAT2, and STAR). False-positive calls were classified into four categories: simulated germline SNPs, simulated somatic mutations, inter-chromosomal mismapping, and other on-target errors. Germline SNP annotation completeness was varied from 0% to 100% in 25% increments by post hoc removal of predictions overlapping nested subsets of simulated germline SNP sites. Simulated somatic mutations identified as RNA editing events were considered false positives. Each simulation replicate was evaluated separately across chromosomes 1, 2, 3, and 19, and category-specific counts were subsequently pooled across three replicates. Columns indicate the RNA editing detection tool (Method), aligner (Aligner), SNP annotation completeness (mask_pct), false-positive category (origin), total category-specific false-positive count (n), mean count per replicate (n_per_rep), percentage of total false positives (pct_of_total), total false-positive count (fp_total), and number of replicates (n_replicates).

##### Supplementary Table 3. Sources of false-positive germline SNP calls across RNA editing annotation completeness.

Absolute counts and relative contributions of false-positive germline SNP calls for four variant callers (GATK HaplotypeCaller, Strelka2, BCFtools and DeepVariant) combined with three aligners (BWA, HISAT2 and STAR). False positives were classified into five categories: ubiquitous RNA editing sites, cell-population-specific RNA editing sites, inter-chromosomal mismapping, simulated germline SNPs below the evaluation variant allele fraction (VAF) cutoff ($\leq 0.1$), and other on-target errors. Predictions at simulated somatic mutation positions were excluded from the germline evaluation. RNA editing annotation completeness was varied from 0% to 100% in 25% increments by post hoc filtering against nested subsets of simulated RNA editing sites. Counts were pooled across three simulation replicates, each comprising chromosomes 1, 2, 3 and 19. Columns report the variant caller (Method), aligner (Aligner), annotation completeness (mask_pct), false-positive category (origin), total false-positive count in that category (n), average count per replicate (n_per_rep), percentage of all false positives (pct_of_total), total false-positive count (fp_total) and number of replicates (n_replicates).

**Supplementary Table 4. Sources of false-positive somatic SNV calls across RNA editing annotation completeness.**

Absolute counts and relative contributions of false-positive somatic SNV calls generated by Monopogen and SComatic, with SComatic evaluated with and without a panel of normals (PoN). False positives were classified into five categories: ubiquitous RNA editing sites, cell-population-specific RNA editing sites, simulated germline SNPs, inter-chromosomal mismapping, and other on-target errors. All analyses used STARsolo alignments. RNA editing annotation completeness was varied from 0% to 100% in 25% increments by post hoc filtering against nested subsets of simulated RNA editing sites. Counts were pooled across three simulation replicates, each comprising chromosomes 1, 2, 3 and 19. Columns report the caller configuration (Method), aligner (Aligner), annotation completeness (mask_pct), false-positive category (origin), total false-positive count in that category (n), average count per replicate (n_per_rep), percentage of all false positives (pct_of_total), total false-positive count (fp_total) and number of replicates (n_replicates).

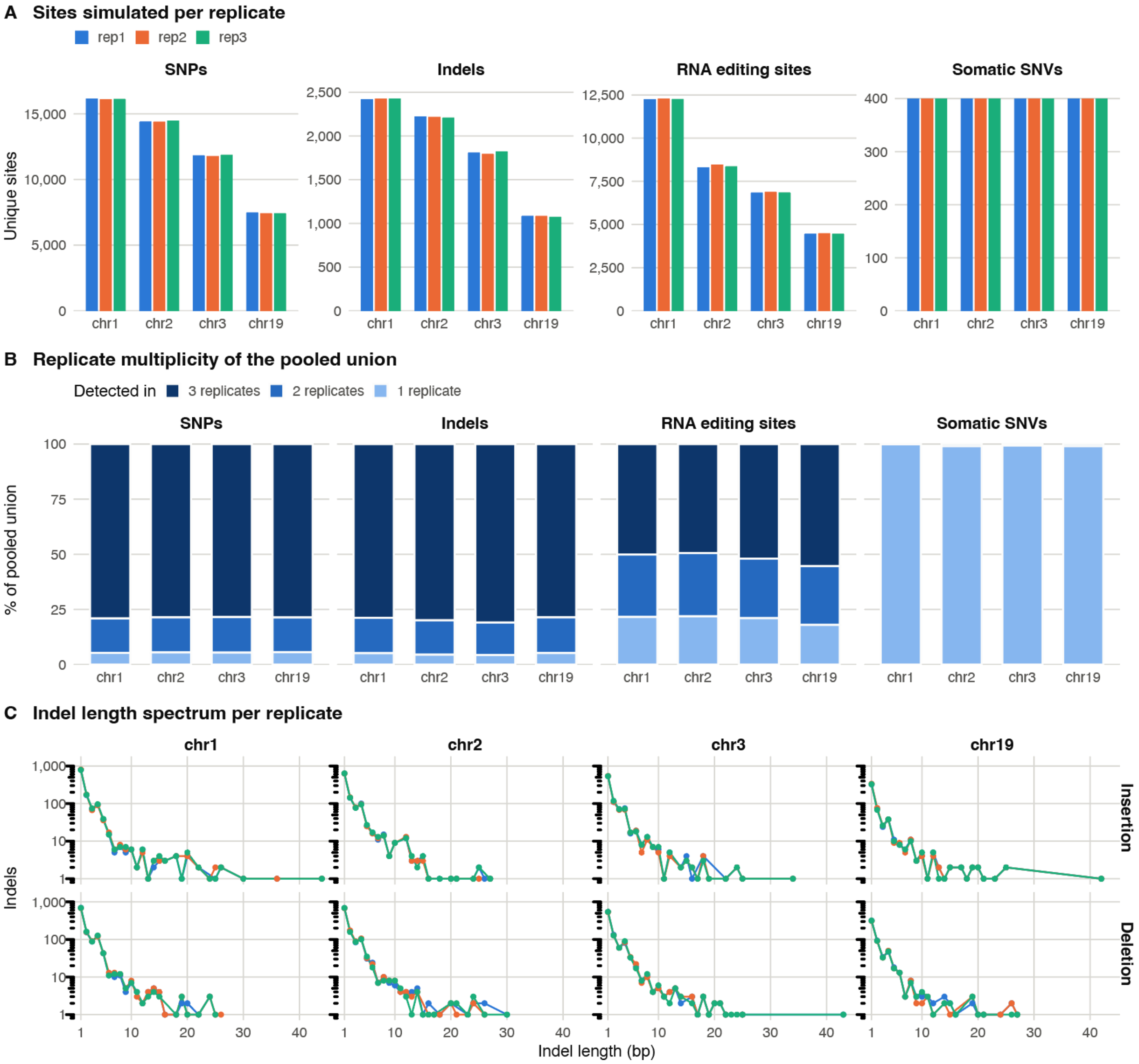



**Fig. S1 Overview of three independent scVarSim simulation replicates**

Three simulation replicates were generated for each of four chromosomes (chr1, chr2, chr3, and chr19). (A) Number of SNPs, indels, RNA editing sites, and somatic SNVs in each replicate, stratified by chromosome. (B) Replicate multiplicity of unique sites pooled across the three replicates for each chromosome. Stacked bars show the proportion of sites shared across all three replicates, present in two replicates, or unique to a single replicate. (C) Length distributions of simulated insertions and deletions across the four chromosomes. Lines represent the three simulation replicates, with insertion and deletion lengths shown separately. The x-axis indicates indel length in base pairs, and the y-axis indicates the number of indels on a logarithmic scale.

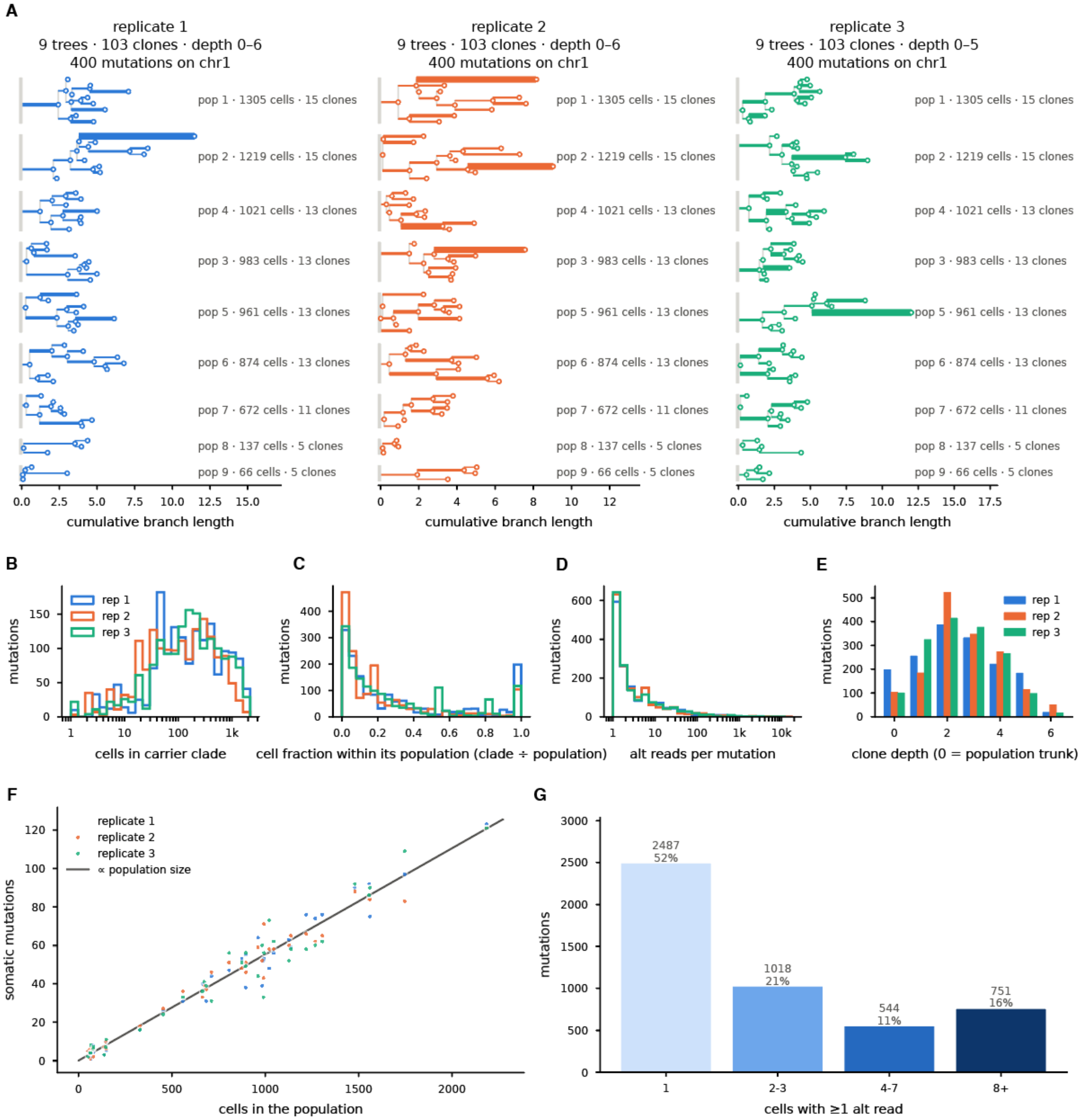



**Fig. S2 Characterization of simulated somatic clonal structures in scVarSim.**

Somatic clonal structures were simulated across three replicates for each of four chromosomes (chr1, chr2, chr3 and chr19), with 400 somatic SNVs per chromosome per replicate. Each somatic mutation was confined to a single cell population (cluster) and inherited by cells belonging to the mutation-bearing clone and its descendants. (A) Representative clonal phylogenies from chromosome 1, illustrating the simulated clonal structures across three replicates. The number of cells and clones in each population is indicated, and the horizontal axis represents cumulative branch length. The thickness of each horizontal branch segment is proportional to the number of somatic mutations assigned to the corresponding clone.

(B) Distribution of carrier-clade sizes, defined as the number of cells belonging to the clone in which a mutation arises and its descendant clones, irrespective of sequencing coverage.

(C) Distribution of carrier-clade fractions, calculated as the number of cells in the carrier clade divided by the total number of cells in the corresponding population. (D) Distribution of alternative-allele-supporting read counts per simulated somatic mutation. (E) Distribution of clone depths at which somatic mutations arise, with depth 0 representing the population trunk. (F) Relationship between cell population size and the number of assigned somatic mutations. Points represent individual populations across simulation replicates, and the black line indicates the expected mutation allocation proportional to population size. (G) Distribution of the number of cells with at least one alternative-allele-supporting read per somatic mutation, grouped into 1, 2–3, 4–7 and $\geq 8$ cells. Unlike the ground-truth carrier-clade sizes shown in panel B, these counts reflect the mutations represented in the simulated sequencing reads and are substantially reduced by sparse transcriptomic coverage. Bars indicate mutation counts, with percentages shown above. Panels B–G summarize 4,800 simulated mutation instances across 12 chromosome–replicate simulations. Colors in panels B–F distinguish the three simulation replicates.

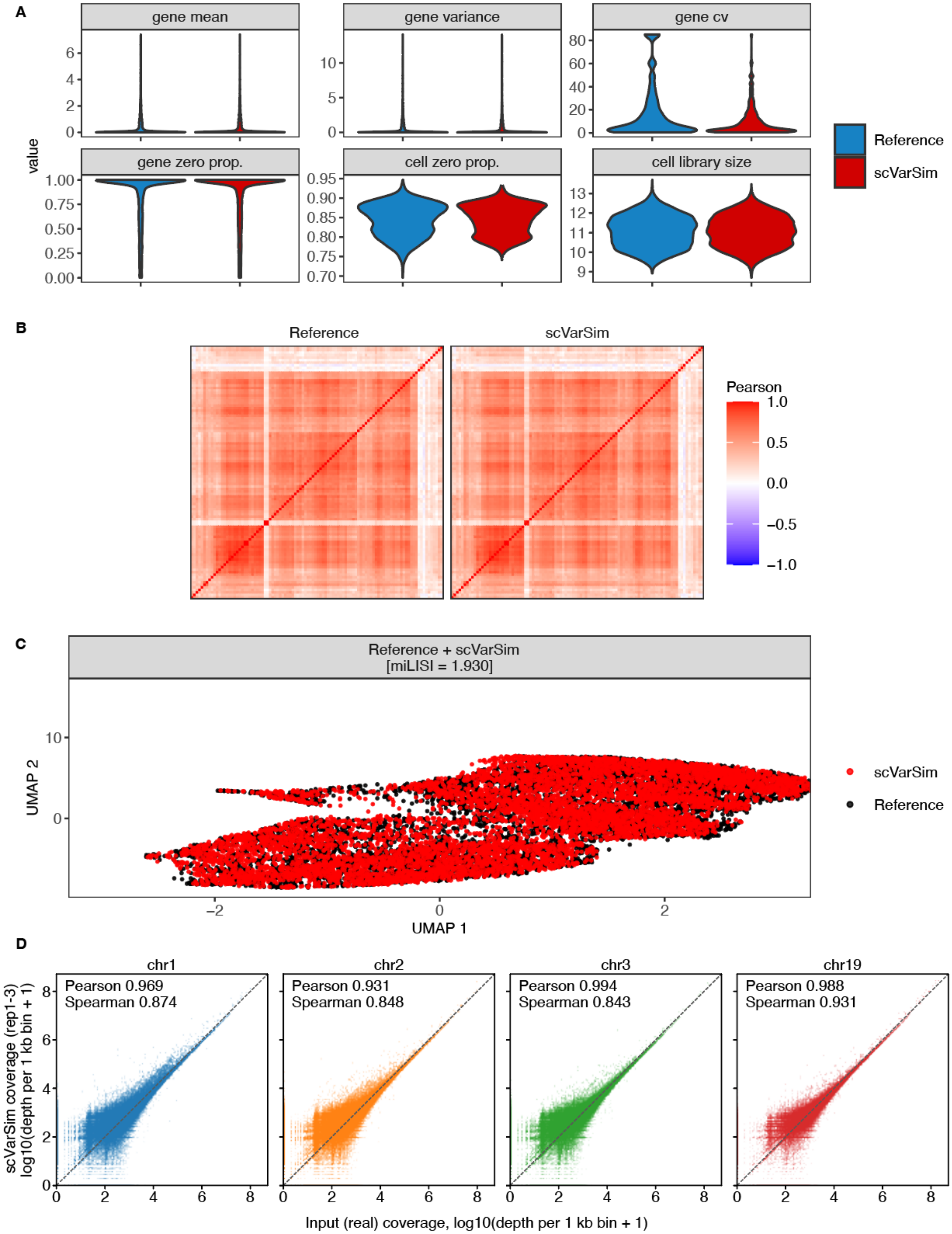


**Fig. S3 scVarSim preserves the gene expression and genome-wide read coverage of real scRNA-seq data**

Panels A–C show the first simulation replicate of chromosome 1 as a representative example. (A) Comparison of gene- and cell-level expression statistics between real and simulated scRNA-seq data. Metrics include mean gene expression, variance, coefficient of variation, gene-level zero proportion, cell-level zero proportion, and total UMI counts per cell. Distributions are shown separately for real and simulated datasets. (B) Pairwise gene–gene correlation matrices computed for top 100 highly expressed genes in real and simulated datasets. (C) UMAP visualization of pooled real and scVarSim-simulated cells. Similarity between real and synthetic cells in the embedded space is quantified using the median of the integration local inverse Simpson’s index (miLISI; range: 1–2), with higher values indicating greater mixing and 2 denoting perfect mixing. (D) Genome-wide read coverage in reference versus scVarSim-simulated data for chromosomes 1, 2, 3 and 19 across three replicates. Each chromosome was divided into consecutive, non-overlapping 1-kb windows, and pseudobulk coverage was calculated as the summed per-base read depth in each window. Each point represents one window, plotted as log10(depth + 1). Pearson and Spearman correlation coefficients are shown for each chromosome.

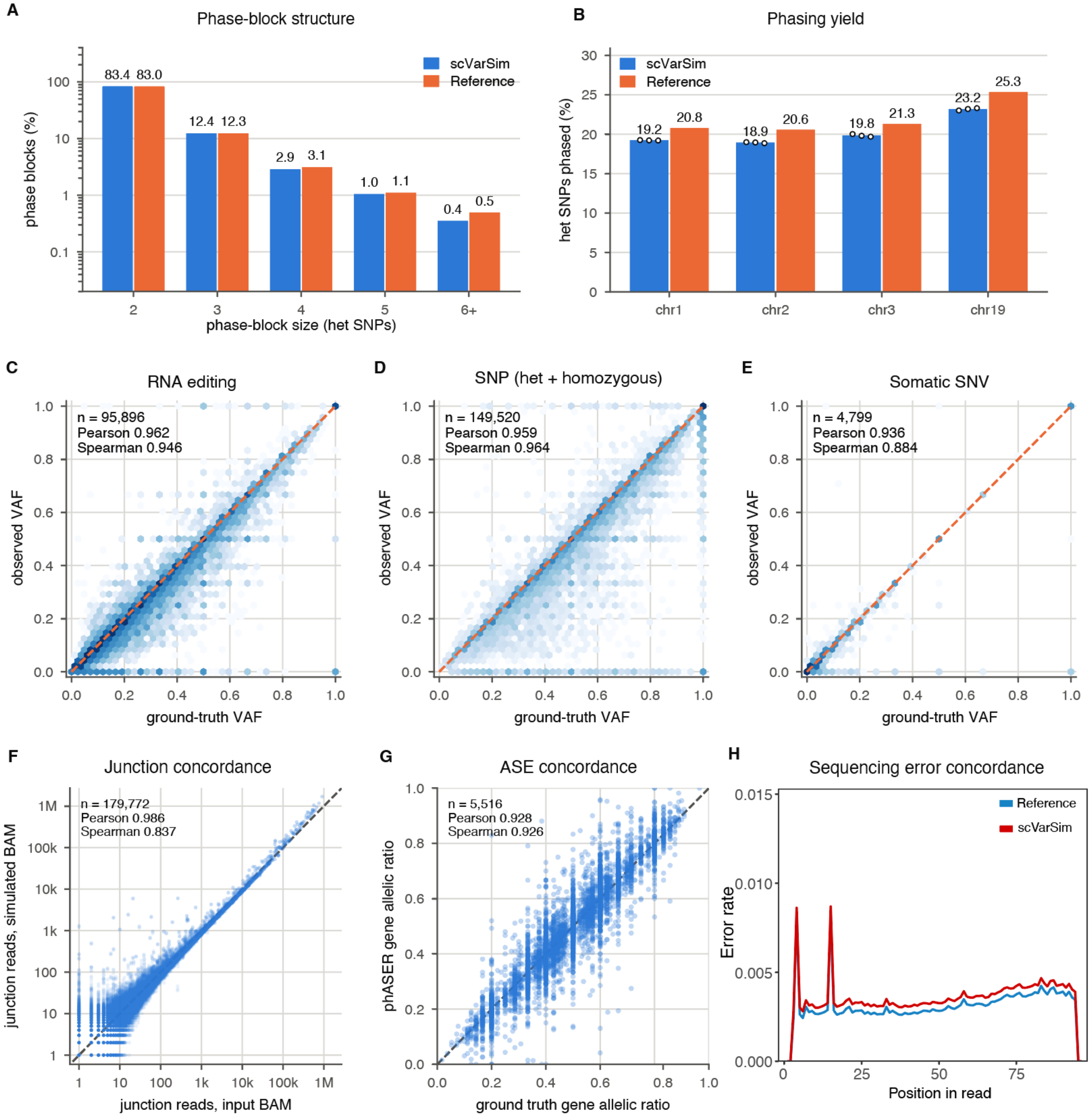


**Fig. S4 Validation of haplotype structure, variant allele frequencies and read-level characteristics of scVarSim-simulated scRNA-seq data.**

Validation was performed across three simulation replicates for each of four chromosomes (chr1, chr2, chr3 and chr19). (A) Distribution of phase-block sizes inferred by WhatsHap from real and simulated scRNA-seq reads. Phase-block size is defined as the number of heterozygous SNPs within a phased block. Bars represent the percentage of phase blocks in each size category. (B) Phasing yield, defined as the percentage of heterozygous SNPs successfully phased by WhatsHap, across the four chromosomes. Bars represent the mean phasing yield across three simulation replicates or the corresponding value from real data, with individual simulation replicates indicated by dots. (C–E) Concordance between ground-truth variant allele frequencies

(VAFs) recorded during simulation and observed VAFs estimated from aligned simulated reads for (C) RNA editing sites (n = 95,896), (D) heterozygous and homozygous SNPs (n = 149,520) and (E) somatic SNVs (n = 4,799). Sites represent the union across three simulation replicates, with each site–replicate combination treated as a separate observation. (F) Concordance of splice-junction-spanning read counts between real and simulated scRNA-seq data (n = 179,772 junction–replicate observations). Each point represents a splice junction detected in both datasets, with read counts displayed on logarithmic axes. (G) Concordance between simulated ground-truth gene-level allelic ratios and allele-specific expression ratios independently estimated from the simulated data using phASER (n = 5,516 gene–replicate observations). (H) Comparison of position-specific nucleotide mismatch rates between real and simulated sequencing reads.

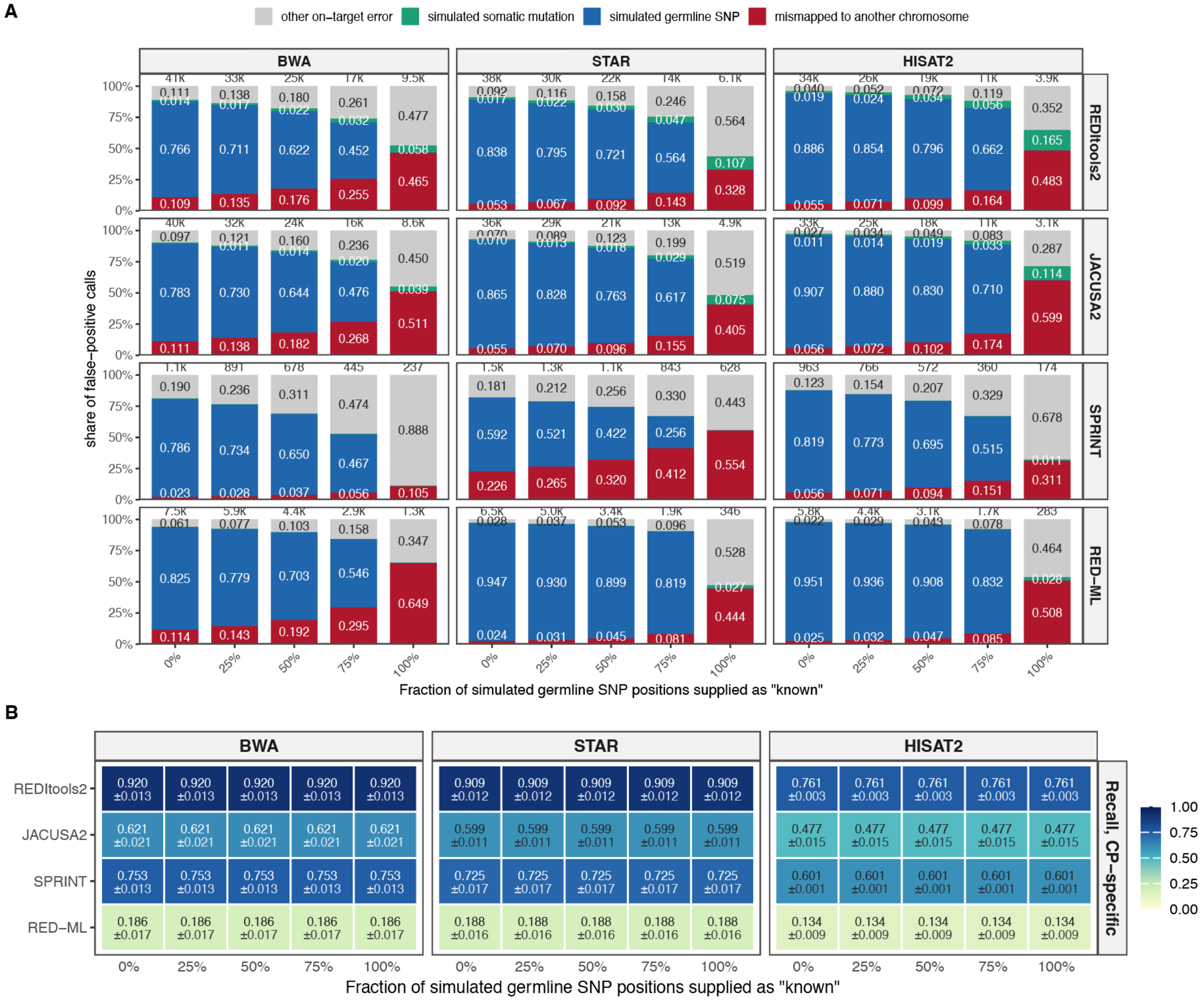


**Fig. S5 Effects of SNP annotation completeness on false-positive RNA editing calls and cell-population-specific RNA editing detection performance.**

(A) Composition of false-positive RNA editing calls across different levels of SNP annotation completeness. False positives were classified into four categories: simulated germline SNPs, simulated somatic mutations, reads mismapped to another chromosome, and other on-target errors. Other on-target errors were defined as false-positive calls located on the simulated chromosomes (chr1, chr2, chr3, and chr19) that could not be attributed to any of the other specified error categories. For each replicate, false-positive calls were pooled across the four chromosomes, and the proportion attributable to each category was calculated. Stacked bars represent the mean proportions across three simulation replicates, with the mean total number of false-positive calls shown above each bar. Category-specific false-positive counts are provided in Supplementary Table 2. (B) Performance of RNA editing detection tools for cell-population-specific RNA editing sites across different levels of SNP annotation completeness. Heatmaps show recall for cell-population-specific editing sites. Values represent the mean ± standard deviation across three simulation replicates. Evaluation was restricted to sites with at least three alternative reads and a minimum read depth of six in both ground truth and detected calls.

**Recall**

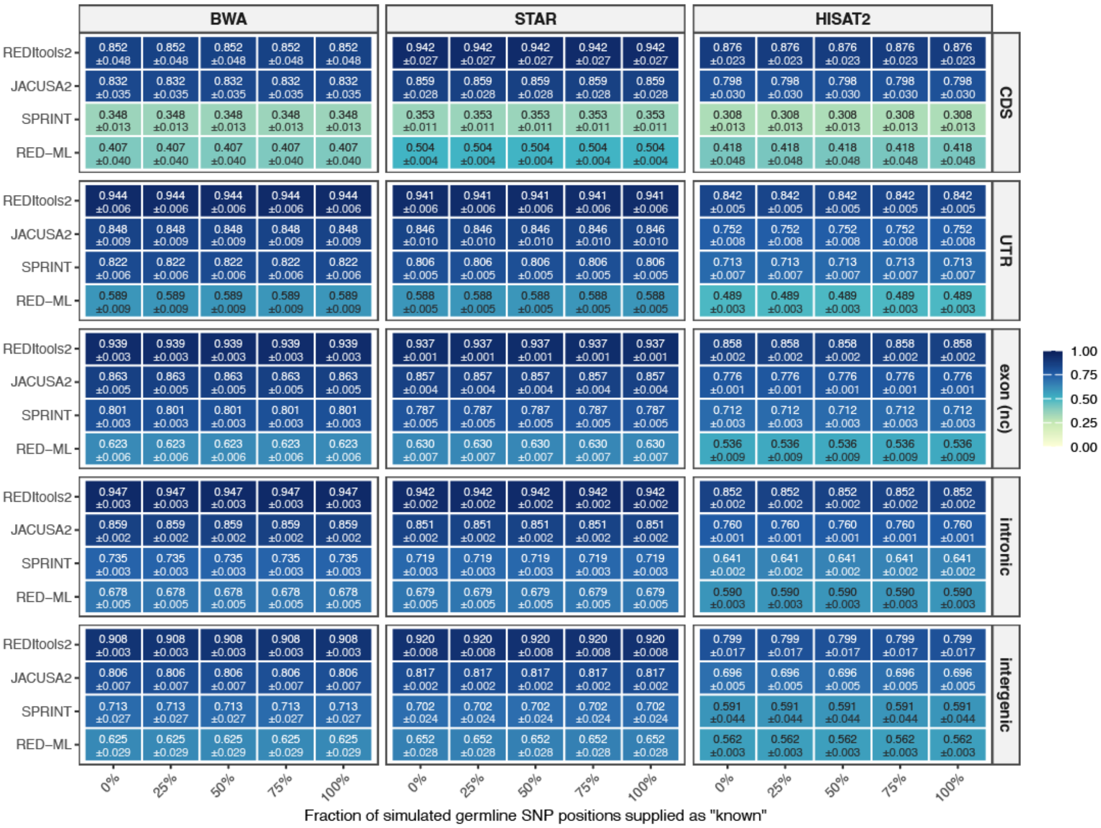

| | BWA | | | | | STAR | | | | | HISAT2 | | | | | |
|---|---|---|---|---|---|---|---|---|---|---|---|---|---|---|---|---|
| | 0% | 25% | 50% | 75% | 100% | 0% | 25% | 50% | 75% | 100% | 0% | 25% | 50% | 75% | 100% | |
| REDItools2 | 0.852 ±0.048 | 0.852 ±0.048 | 0.852 ±0.048 | 0.852 ±0.048 | 0.852 ±0.048 | 0.942 ±0.027 | 0.942 ±0.027 | 0.942 ±0.027 | 0.942 ±0.027 | 0.942 ±0.027 | 0.876 ±0.023 | 0.876 ±0.023 | 0.876 ±0.023 | 0.876 ±0.023 | 0.876 ±0.023 | CDS |
| JACUSA2 | 0.832 ±0.035 | 0.832 ±0.035 | 0.832 ±0.035 | 0.832 ±0.035 | 0.832 ±0.035 | 0.859 ±0.028 | 0.859 ±0.028 | 0.859 ±0.028 | 0.859 ±0.028 | 0.859 ±0.028 | 0.798 ±0.030 | 0.798 ±0.030 | 0.798 ±0.030 | 0.798 ±0.030 | 0.798 ±0.030 | |
| SPRINT | 0.348 ±0.013 | 0.348 ±0.013 | 0.348 ±0.013 | 0.348 ±0.013 | 0.348 ±0.013 | 0.353 ±0.011 | 0.353 ±0.011 | 0.353 ±0.011 | 0.353 ±0.011 | 0.353 ±0.011 | 0.308 ±0.013 | 0.308 ±0.013 | 0.308 ±0.013 | 0.308 ±0.013 | 0.308 ±0.013 | |
| RED–ML | 0.407 ±0.040 | 0.407 ±0.040 | 0.407 ±0.040 | 0.407 ±0.040 | 0.407 ±0.040 | 0.504 ±0.004 | 0.504 ±0.004 | 0.504 ±0.004 | 0.504 ±0.004 | 0.504 ±0.004 | 0.418 ±0.048 | 0.418 ±0.048 | 0.418 ±0.048 | 0.418 ±0.048 | 0.418 ±0.048 | |
| REDItools2 | 0.944 ±0.006 | 0.944 ±0.006 | 0.944 ±0.006 | 0.944 ±0.006 | 0.944 ±0.006 | 0.941 ±0.006 | 0.941 ±0.006 | 0.941 ±0.006 | 0.941 ±0.006 | 0.941 ±0.006 | 0.842 ±0.005 | 0.842 ±0.005 | 0.842 ±0.005 | 0.842 ±0.005 | 0.842 ±0.005 | UTR |
| JACUSA2 | 0.848 ±0.009 | 0.848 ±0.009 | 0.848 ±0.009 | 0.848 ±0.009 | 0.848 ±0.009 | 0.846 ±0.010 | 0.846 ±0.010 | 0.846 ±0.010 | 0.846 ±0.010 | 0.846 ±0.010 | 0.752 ±0.008 | 0.752 ±0.008 | 0.752 ±0.008 | 0.752 ±0.008 | 0.752 ±0.008 | |
| SPRINT | 0.822 ±0.006 | 0.822 ±0.006 | 0.822 ±0.006 | 0.822 ±0.006 | 0.822 ±0.006 | 0.806 ±0.005 | 0.806 ±0.005 | 0.806 ±0.005 | 0.806 ±0.005 | 0.806 ±0.005 | 0.713 ±0.007 | 0.713 ±0.007 | 0.713 ±0.007 | 0.713 ±0.007 | 0.713 ±0.007 | |
| RED–ML | 0.589 ±0.009 | 0.589 ±0.009 | 0.589 ±0.009 | 0.589 ±0.009 | 0.589 ±0.009 | 0.588 ±0.005 | 0.588 ±0.005 | 0.588 ±0.005 | 0.588 ±0.005 | 0.588 ±0.005 | 0.489 ±0.003 | 0.489 ±0.003 | 0.489 ±0.003 | 0.489 ±0.003 | 0.489 ±0.003 | |
| REDItools2 | 0.939 ±0.003 | 0.939 ±0.003 | 0.939 ±0.003 | 0.939 ±0.003 | 0.939 ±0.003 | 0.937 ±0.001 | 0.937 ±0.001 | 0.937 ±0.001 | 0.937 ±0.001 | 0.937 ±0.001 | 0.858 ±0.002 | 0.858 ±0.002 | 0.858 ±0.002 | 0.858 ±0.002 | 0.858 ±0.002 | exon (nc) |
| JACUSA2 | 0.863 ±0.005 | 0.863 ±0.005 | 0.863 ±0.005 | 0.863 ±0.005 | 0.863 ±0.005 | 0.857 ±0.004 | 0.857 ±0.004 | 0.857 ±0.004 | 0.857 ±0.004 | 0.857 ±0.004 | 0.776 ±0.001 | 0.776 ±0.001 | 0.776 ±0.001 | 0.776 ±0.001 | 0.776 ±0.001 | |
| SPRINT | 0.801 ±0.003 | 0.801 ±0.003 | 0.801 ±0.003 | 0.801 ±0.003 | 0.801 ±0.003 | 0.787 ±0.005 | 0.787 ±0.005 | 0.787 ±0.005 | 0.787 ±0.005 | 0.787 ±0.005 | 0.712 ±0.003 | 0.712 ±0.003 | 0.712 ±0.003 | 0.712 ±0.003 | 0.712 ±0.003 | |
| RED–ML | 0.623 ±0.006 | 0.623 ±0.006 | 0.623 ±0.006 | 0.623 ±0.006 | 0.623 ±0.006 | 0.630 ±0.007 | 0.630 ±0.007 | 0.630 ±0.007 | 0.630 ±0.007 | 0.630 ±0.007 | 0.536 ±0.009 | 0.536 ±0.009 | 0.536 ±0.009 | 0.536 ±0.009 | 0.536 ±0.009 | |
| REDItools2 | 0.947 ±0.003 | 0.947 ±0.003 | 0.947 ±0.003 | 0.947 ±0.003 | 0.947 ±0.003 | 0.942 ±0.002 | 0.942 ±0.002 | 0.942 ±0.002 | 0.942 ±0.002 | 0.942 ±0.002 | 0.852 ±0.002 | 0.852 ±0.002 | 0.852 ±0.002 | 0.852 ±0.002 | 0.852 ±0.002 | intronic |
| JACUSA2 | 0.859 ±0.002 | 0.859 ±0.002 | 0.859 ±0.002 | 0.859 ±0.002 | 0.859 ±0.002 | 0.851 ±0.002 | 0.851 ±0.002 | 0.851 ±0.002 | 0.851 ±0.002 | 0.851 ±0.002 | 0.760 ±0.001 | 0.760 ±0.001 | 0.760 ±0.001 | 0.760 ±0.001 | 0.760 ±0.001 | |
| SPRINT | 0.735 ±0.003 | 0.735 ±0.003 | 0.735 ±0.003 | 0.735 ±0.003 | 0.735 ±0.003 | 0.719 ±0.003 | 0.719 ±0.003 | 0.719 ±0.003 | 0.719 ±0.003 | 0.719 ±0.003 | 0.641 ±0.002 | 0.641 ±0.002 | 0.641 ±0.002 | 0.641 ±0.002 | 0.641 ±0.002 | |
| RED–ML | 0.678 ±0.005 | 0.678 ±0.005 | 0.678 ±0.005 | 0.678 ±0.005 | 0.678 ±0.005 | 0.679 ±0.005 | 0.679 ±0.005 | 0.679 ±0.005 | 0.679 ±0.005 | 0.679 ±0.005 | 0.590 ±0.003 | 0.590 ±0.003 | 0.590 ±0.003 | 0.590 ±0.003 | 0.590 ±0.003 | |
| REDItools2 | 0.908 ±0.003 | 0.908 ±0.003 | 0.908 ±0.003 | 0.908 ±0.003 | 0.908 ±0.003 | 0.920 ±0.008 | 0.920 ±0.008 | 0.920 ±0.008 | 0.920 ±0.008 | 0.920 ±0.008 | 0.799 ±0.017 | 0.799 ±0.017 | 0.799 ±0.017 | 0.799 ±0.017 | 0.799 ±0.017 | intergenic |
| JACUSA2 | 0.806 ±0.007 | 0.806 ±0.007 | 0.806 ±0.007 | 0.806 ±0.007 | 0.806 ±0.007 | 0.817 ±0.002 | 0.817 ±0.002 | 0.817 ±0.002 | 0.817 ±0.002 | 0.817 ±0.002 | 0.696 ±0.005 | 0.696 ±0.005 | 0.696 ±0.005 | 0.696 ±0.005 | 0.696 ±0.005 | |
| SPRINT | 0.713 ±0.027 | 0.713 ±0.027 | 0.713 ±0.027 | 0.713 ±0.027 | 0.713 ±0.027 | 0.702 ±0.024 | 0.702 ±0.024 | 0.702 ±0.024 | 0.702 ±0.024 | 0.702 ±0.024 | 0.591 ±0.044 | 0.591 ±0.044 | 0.591 ±0.044 | 0.591 ±0.044 | 0.591 ±0.044 | |
| RED–ML | 0.625 ±0.029 | 0.625 ±0.029 | 0.625 ±0.029 | 0.625 ±0.029 | 0.625 ±0.029 | 0.652 ±0.028 | 0.652 ±0.028 | 0.652 ±0.028 | 0.652 ±0.028 | 0.652 ±0.028 | 0.562 ±0.003 | 0.562 ±0.003 | 0.562 ±0.003 | 0.562 ±0.003 | 0.562 ±0.003 | |



**Precision**

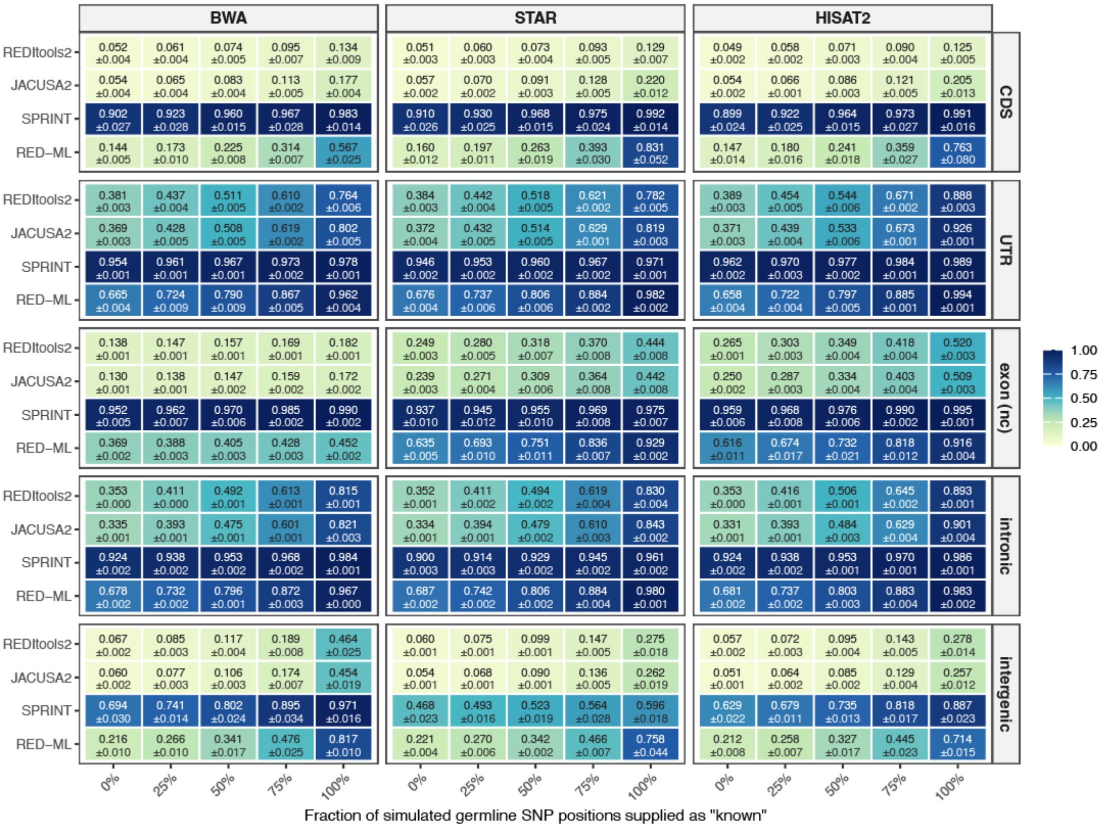

| | BWA | | | | | STAR | | | | | HISAT2 | | | | | |
|---|---|---|---|---|---|---|---|---|---|---|---|---|---|---|---|---|
| | 0% | 25% | 50% | 75% | 100% | 0% | 25% | 50% | 75% | 100% | 0% | 25% | 50% | 75% | 100% | |
| REDItools2 | 0.052 ±0.004 | 0.061 ±0.004 | 0.074 ±0.005 | 0.095 ±0.007 | 0.134 ±0.009 | 0.051 ±0.003 | 0.060 ±0.003 | 0.073 ±0.004 | 0.093 ±0.005 | 0.129 ±0.007 | 0.049 ±0.002 | 0.058 ±0.002 | 0.071 ±0.003 | 0.090 ±0.004 | 0.125 ±0.005 | CDS |
| JACUSA2 | 0.054 ±0.004 | 0.065 ±0.004 | 0.083 ±0.004 | 0.113 ±0.005 | 0.177 ±0.004 | 0.057 ±0.002 | 0.070 ±0.002 | 0.091 ±0.003 | 0.128 ±0.005 | 0.220 ±0.012 | 0.054 ±0.002 | 0.066 ±0.001 | 0.086 ±0.003 | 0.121 ±0.005 | 0.205 ±0.013 | |
| SPRINT | 0.902 ±0.027 | 0.923 ±0.028 | 0.960 ±0.015 | 0.967 ±0.028 | 0.983 ±0.014 | 0.910 ±0.026 | 0.930 ±0.025 | 0.968 ±0.015 | 0.975 ±0.024 | 0.992 ±0.014 | 0.899 ±0.024 | 0.922 ±0.025 | 0.964 ±0.015 | 0.973 ±0.027 | 0.991 ±0.016 | |
| RED–ML | 0.144 ±0.005 | 0.173 ±0.010 | 0.225 ±0.008 | 0.314 ±0.007 | 0.567 ±0.025 | 0.160 ±0.012 | 0.197 ±0.011 | 0.263 ±0.019 | 0.393 ±0.030 | 0.831 ±0.052 | 0.147 ±0.014 | 0.180 ±0.016 | 0.241 ±0.018 | 0.359 ±0.027 | 0.763 ±0.080 | |
| REDItools2 | 0.381 ±0.003 | 0.437 ±0.004 | 0.511 ±0.005 | 0.610 ±0.002 | 0.764 ±0.006 | 0.384 ±0.003 | 0.442 ±0.004 | 0.518 ±0.005 | 0.621 ±0.002 | 0.782 ±0.005 | 0.389 ±0.003 | 0.454 ±0.005 | 0.544 ±0.006 | 0.671 ±0.002 | 0.888 ±0.003 | UTR |
| JACUSA2 | 0.369 ±0.003 | 0.428 ±0.005 | 0.508 ±0.005 | 0.619 ±0.002 | 0.802 ±0.005 | 0.372 ±0.004 | 0.432 ±0.005 | 0.514 ±0.005 | 0.629 ±0.001 | 0.819 ±0.003 | 0.371 ±0.003 | 0.439 ±0.004 | 0.533 ±0.006 | 0.673 ±0.001 | 0.926 ±0.001 | |
| SPRINT | 0.954 ±0.001 | 0.961 ±0.001 | 0.967 ±0.001 | 0.973 ±0.002 | 0.978 ±0.001 | 0.946 ±0.002 | 0.953 ±0.002 | 0.960 ±0.002 | 0.967 ±0.002 | 0.971 ±0.001 | 0.962 ±0.002 | 0.970 ±0.003 | 0.977 ±0.002 | 0.984 ±0.001 | 0.989 ±0.001 | |
| RED–ML | 0.665 ±0.004 | 0.724 ±0.009 | 0.790 ±0.009 | 0.867 ±0.005 | 0.962 ±0.004 | 0.676 ±0.004 | 0.737 ±0.006 | 0.806 ±0.006 | 0.884 ±0.002 | 0.982 ±0.002 | 0.658 ±0.004 | 0.722 ±0.004 | 0.797 ±0.005 | 0.885 ±0.001 | 0.994 ±0.001 | |
| REDItools2 | 0.138 ±0.001 | 0.147 ±0.001 | 0.157 ±0.001 | 0.169 ±0.001 | 0.182 ±0.001 | 0.249 ±0.003 | 0.280 ±0.005 | 0.318 ±0.007 | 0.370 ±0.008 | 0.444 ±0.008 | 0.265 ±0.001 | 0.303 ±0.003 | 0.349 ±0.004 | 0.418 ±0.004 | 0.520 ±0.003 | exon (nc) |
| JACUSA2 | 0.130 ±0.001 | 0.138 ±0.001 | 0.147 ±0.002 | 0.159 ±0.002 | 0.172 ±0.002 | 0.239 ±0.003 | 0.271 ±0.004 | 0.309 ±0.006 | 0.364 ±0.008 | 0.442 ±0.008 | 0.250 ±0.002 | 0.287 ±0.003 | 0.334 ±0.004 | 0.403 ±0.004 | 0.509 ±0.003 | |
| SPRINT | 0.952 ±0.005 | 0.962 ±0.007 | 0.970 ±0.006 | 0.985 ±0.002 | 0.990 ±0.002 | 0.937 ±0.010 | 0.945 ±0.012 | 0.955 ±0.010 | 0.969 ±0.008 | 0.975 ±0.007 | 0.959 ±0.006 | 0.968 ±0.008 | 0.976 ±0.006 | 0.990 ±0.002 | 0.995 ±0.001 | |
| RED–ML | 0.369 ±0.002 | 0.388 ±0.003 | 0.405 ±0.003 | 0.428 ±0.003 | 0.452 ±0.002 | 0.635 ±0.005 | 0.693 ±0.010 | 0.751 ±0.011 | 0.836 ±0.007 | 0.929 ±0.002 | 0.616 ±0.011 | 0.674 ±0.017 | 0.732 ±0.021 | 0.818 ±0.012 | 0.916 ±0.004 | |
| REDItools2 | 0.353 ±0.000 | 0.411 ±0.000 | 0.492 ±0.001 | 0.613 ±0.001 | 0.815 ±0.001 | 0.352 ±0.001 | 0.411 ±0.002 | 0.494 ±0.002 | 0.619 ±0.004 | 0.830 ±0.004 | 0.353 ±0.000 | 0.416 ±0.001 | 0.506 ±0.001 | 0.645 ±0.002 | 0.893 ±0.001 | intronic |
| JACUSA2 | 0.335 ±0.001 | 0.393 ±0.001 | 0.475 ±0.001 | 0.601 ±0.001 | 0.821 ±0.003 | 0.334 ±0.001 | 0.394 ±0.001 | 0.479 ±0.002 | 0.610 ±0.003 | 0.843 ±0.002 | 0.331 ±0.001 | 0.393 ±0.001 | 0.484 ±0.003 | 0.629 ±0.004 | 0.901 ±0.004 | |
| SPRINT | 0.924 ±0.002 | 0.938 ±0.002 | 0.953 ±0.002 | 0.968 ±0.002 | 0.984 ±0.001 | 0.900 ±0.003 | 0.914 ±0.003 | 0.929 ±0.002 | 0.945 ±0.002 | 0.961 ±0.002 | 0.924 ±0.002 | 0.938 ±0.002 | 0.953 ±0.001 | 0.970 ±0.001 | 0.986 ±0.001 | |
| RED–ML | 0.678 ±0.002 | 0.732 ±0.002 | 0.796 ±0.001 | 0.872 ±0.003 | 0.967 ±0.000 | 0.687 ±0.002 | 0.742 ±0.002 | 0.806 ±0.002 | 0.884 ±0.004 | 0.980 ±0.001 | 0.681 ±0.002 | 0.737 ±0.002 | 0.803 ±0.003 | 0.883 ±0.004 | 0.983 ±0.002 | |
| REDItools2 | 0.067 ±0.002 | 0.085 ±0.003 | 0.117 ±0.004 | 0.189 ±0.008 | 0.464 ±0.025 | 0.060 ±0.001 | 0.075 ±0.001 | 0.099 ±0.001 | 0.147 ±0.005 | 0.275 ±0.018 | 0.057 ±0.002 | 0.072 ±0.003 | 0.095 ±0.004 | 0.143 ±0.005 | 0.278 ±0.014 | intergenic |
| JACUSA2 | 0.060 ±0.002 | 0.077 ±0.003 | 0.106 ±0.003 | 0.174 ±0.007 | 0.454 ±0.019 | 0.054 ±0.001 | 0.068 ±0.001 | 0.090 ±0.001 | 0.136 ±0.005 | 0.262 ±0.019 | 0.051 ±0.001 | 0.064 ±0.002 | 0.085 ±0.002 | 0.129 ±0.004 | 0.257 ±0.012 | |
| SPRINT | 0.694 ±0.030 | 0.741 ±0.014 | 0.802 ±0.024 | 0.895 ±0.034 | 0.971 ±0.016 | 0.468 ±0.023 | 0.493 ±0.016 | 0.523 ±0.019 | 0.564 ±0.028 | 0.596 ±0.018 | 0.629 ±0.022 | 0.679 ±0.011 | 0.735 ±0.013 | 0.818 ±0.017 | 0.887 ±0.023 | |
| RED–ML | 0.216 ±0.010 | 0.266 ±0.010 | 0.341 ±0.017 | 0.476 ±0.025 | 0.817 ±0.010 | 0.221 ±0.004 | 0.270 ±0.006 | 0.342 ±0.002 | 0.466 ±0.007 | 0.758 ±0.044 | 0.212 ±0.008 | 0.258 ±0.007 | 0.327 ±0.017 | 0.445 ±0.023 | 0.714 ±0.015 | |

**Fig. S6 RNA editing detection performance across genomic regions under varying levels of SNP annotation completeness.**

Heatmaps showing recall (top), and precision (bottom) for four RNA editing detection tools (REDItools2, JACUSA2, SPRINT, and RED-ML) across three aligners (BWA, STAR, and HISAT2), stratified by genomic region: coding sequences (CDS), untranslated regions (UTRs), noncoding exons, introns, and intergenic regions. SNP annotation completeness was varied from 0% to 100% in 25% increments by applying post hoc filtering using nested subsets of unique simulated germline SNP positions. All tools were run without prior SNP information, and predicted RNA editing sites overlapping the selected SNP positions were subsequently excluded. Performance was evaluated at the site level using a minimum alternative allele count of 3 and read depth of 6. For each of three simulation replicates, results were pooled across chromosomes 1, 2, 3, and 19. Values indicate the mean ± standard deviation across replicates, with color intensity representing performance. Recall remained unchanged across SNP annotation completeness levels because simulated SNP positions did not overlap ground-truth RNA editing sites.

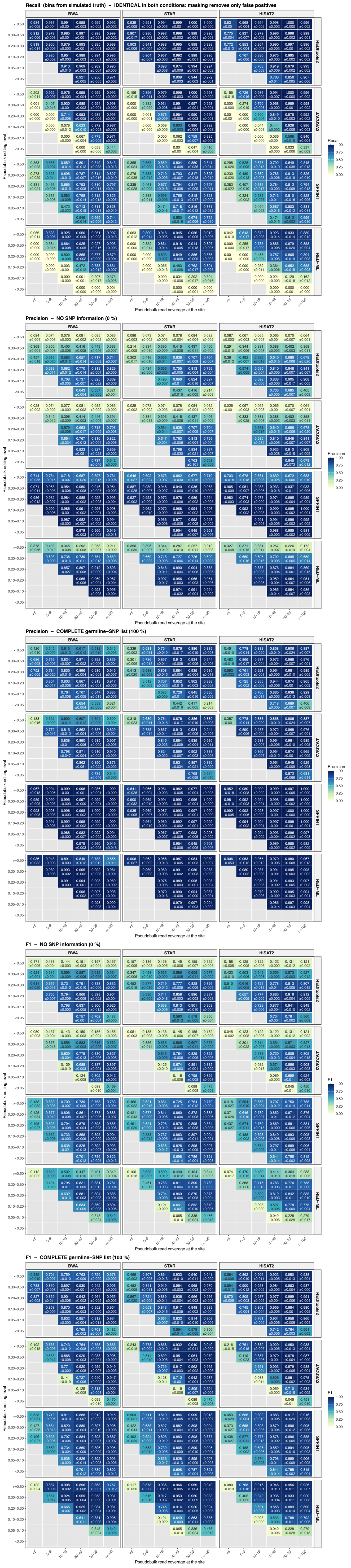

Recall (bins from simulated truth) – IDENTICAL in both conditions: masking removes only false positives
BWA STAR HISAT2
Pseudobulk editing level
REDItools2
>=0.50 0.934 ±0.005 0.983 ±0.004 0.991 ±0.001 0.998 ±0.003 0.999 ±0.002 0.992 ±0.002 0.939 ±0.009 0.991 ±0.002 0.994 ±0.003 0.999 ±0.001 1.000 ±0.000 1.000 ±0.000 0.831 ±0.001 0.968 ±0.004 0.994 ±0.002 0.998 ±0.002 1.000 ±0.000 0.996 ±0.002
0.30–0.50 0.912 ±0.006 0.972 ±0.003 0.985 ±0.001 0.997 ±0.001 0.998 ±0.001 0.999 ±0.002 0.907 ±0.017 0.980 ±0.003 0.992 ±0.002 0.998 ±0.002 0.998 ±0.001 0.998 ±0.001 0.775 ±0.004 0.937 ±0.007 0.979 ±0.002 0.996 ±0.002 0.998 ±0.002 0.999 ±0.001
0.20–0.30 0.919 ±0.014 0.950 ±0.006 0.979 ±0.003 0.993 ±0.001 0.995 ±0.001 0.998 ±0.001 0.903 ±0.006 0.941 ±0.004 0.988 ±0.004 0.995 ±0.001 0.998 ±0.002 0.998 ±0.002 0.772 ±0.012 0.853 ±0.004 0.954 ±0.007 0.990 ±0.003 0.997 ±0.001 0.996 ±0.002
0.10–0.20 0.920 ±0.002 0.951 ±0.003 0.988 ±0.003 0.994 ±0.001 0.995 ±0.002 0.904 ±0.007 0.957 ±0.003 0.992 ±0.001 0.998 ±0.001 0.996 ±0.001 0.767 ±0.006 0.880 ±0.006 0.975 ±0.003 0.995 ±0.002 0.995 ±0.002
0.05–0.10 0.913 ±0.010 0.969 ±0.003 0.989 ±0.004 0.990 ±0.003 0.898 ±0.008 0.974 ±0.006 0.994 ±0.001 0.994 ±0.002 0.763 ±0.008 0.919 ±0.009 0.979 ±0.002 0.993 ±0.002
<0.05 0.921 ±0.005 0.950 ±0.005 0.971 ±0.002 0.909 ±0.003 0.944 ±0.003 0.972 ±0.001 0.768 ±0.011 0.856 ±0.005 0.907 ±0.006
JACUSA2
>=0.50 0.202 ±0.014 0.922 ±0.007 0.976 ±0.003 0.995 ±0.004 0.999 ±0.002 0.992 ±0.002 0.196 ±0.015 0.896 ±0.011 0.979 ±0.004 0.996 ±0.003 1.000 ±0.000 0.998 ±0.002 0.155 ±0.016 0.726 ±0.016 0.936 ±0.009 0.991 ±0.007 1.000 ±0.000 0.996 ±0.002
0.30–0.50 0.001 ±0.001 0.407 ±0.016 0.930 ±0.001 0.985 ±0.002 0.994 ±0.001 0.998 ±0.002 0.000 ±0.000 0.382 ±0.020 0.931 ±0.008 0.991 ±0.001 0.997 ±0.001 0.998 ±0.001 0.000 ±0.000 0.274 ±0.019 0.790 ±0.008 0.968 ±0.002 0.989 ±0.001 0.998 ±0.002
0.20–0.30 0.000 ±0.000 0.000 ±0.000 0.714 ±0.008 0.953 ±0.005 0.985 ±0.005 0.995 ±0.001 0.000 ±0.000 0.001 ±0.001 0.676 ±0.009 0.954 ±0.006 0.990 ±0.003 0.996 ±0.001 0.001 ±0.001 0.000 ±0.000 0.500 ±0.007 0.849 ±0.010 0.978 ±0.003 0.992 ±0.002
0.10–0.20 0.000 ±0.000 0.078 ±0.012 0.623 ±0.010 0.972 ±0.003 0.987 ±0.003 0.000 ±0.000 0.069 ±0.006 0.603 ±0.002 0.986 ±0.004 0.992 ±0.003 0.000 ±0.000 0.044 ±0.008 0.444 ±0.002 0.928 ±0.005 0.986 ±0.003
0.05–0.10 0.000 ±0.000 0.067 ±0.004 0.779 ±0.005 0.971 ±0.003 0.000 ±0.000 0.062 ±0.003 0.759 ±0.007 0.985 ±0.005 0.000 ±0.000 0.036 ±0.001 0.568 ±0.018 0.940 ±0.004
<0.05 0.000 ±0.000 0.053 ±0.006 0.414 ±0.002 0.001 ±0.001 0.047 ±0.004 0.410 ±0.006 0.000 ±0.000 0.023 ±0.006 0.337 ±0.009
SPRINT
>=0.50 0.363 ±0.028 0.555 ±0.007 0.682 ±0.014 0.801 ±0.012 0.849 ±0.038 0.843 ±0.013 0.365 ±0.024 0.563 ±0.009 0.689 ±0.016 0.804 ±0.008 0.850 ±0.036 0.841 ±0.014 0.298 ±0.026 0.528 ±0.005 0.675 ±0.015 0.792 ±0.010 0.849 ±0.038 0.845 ±0.013
0.30–0.50 0.273 ±0.029 0.523 ±0.014 0.698 ±0.010 0.787 ±0.007 0.814 ±0.016 0.827 ±0.010 0.276 ±0.035 0.533 ±0.012 0.710 ±0.005 0.793 ±0.007 0.817 ±0.018 0.826 ±0.012 0.230 ±0.020 0.489 ±0.013 0.680 ±0.008 0.785 ±0.006 0.813 ±0.019 0.826 ±0.010
0.20–0.30 0.331 ±0.024 0.456 ±0.006 0.665 ±0.010 0.793 ±0.005 0.810 ±0.011 0.797 ±0.011 0.335 ±0.028 0.461 ±0.009 0.677 ±0.018 0.794 ±0.008 0.817 ±0.009 0.797 ±0.011 0.282 ±0.022 0.407 ±0.010 0.635 ±0.017 0.784 ±0.003 0.812 ±0.008 0.794 ±0.013
0.10–0.20 0.383 ±0.008 0.583 ±0.005 0.758 ±0.014 0.812 ±0.015 0.826 ±0.005 0.388 ±0.011 0.593 ±0.006 0.766 ±0.013 0.818 ±0.017 0.828 ±0.002 0.324 ±0.002 0.535 ±0.007 0.743 ±0.011 0.810 ±0.016 0.828 ±0.006
0.05–0.10 0.472 ±0.022 0.713 ±0.018 0.811 ±0.013 0.828 ±0.010 0.474 ±0.018 0.718 ±0.017 0.816 ±0.012 0.831 ±0.012 0.404 ±0.023 0.667 ±0.018 0.803 ±0.012 0.831 ±0.011
<0.05 0.546 ±0.014 0.669 ±0.006 0.744 ±0.012 0.550 ±0.016 0.674 ±0.006 0.752 ±0.010 0.474 ±0.015 0.612 ±0.002 0.696 ±0.010
RED–ML
>=0.50 0.066 ±0.014 0.833 ±0.006 0.925 ±0.002 0.950 ±0.009 0.961 ±0.003 0.907 ±0.015 0.063 ±0.012 0.800 ±0.014 0.918 ±0.005 0.945 ±0.006 0.956 ±0.005 0.912 ±0.006 0.042 ±0.010 0.643 ±0.017 0.872 ±0.008 0.923 ±0.014 0.933 ±0.014 0.889 ±0.012
0.30–0.50 0.000 ±0.000 0.384 ±0.015 0.864 ±0.008 0.925 ±0.005 0.927 ±0.016 0.903 ±0.003 0.000 ±0.000 0.352 ±0.014 0.861 ±0.014 0.918 ±0.005 0.914 ±0.018 0.897 ±0.005 0.000 ±0.000 0.255 ±0.017 0.735 ±0.009 0.885 ±0.008 0.879 ±0.020 0.853 ±0.004
0.20–0.30 0.000 ±0.000 0.000 ±0.000 0.500 ±0.008 0.865 ±0.002 0.877 ±0.009 0.879 ±0.004 0.000 ±0.000 0.000 ±0.000 0.603 ±0.007 0.849 ±0.009 0.856 ±0.009 0.865 ±0.008 0.001 ±0.001 0.000 ±0.000 0.455 ±0.004 0.757 ±0.005 0.805 ±0.019 0.804 ±0.008
0.10–0.20 0.000 ±0.000 0.003 ±0.001 0.472 ±0.012 0.788 ±0.012 0.831 ±0.007 0.000 ±0.000 0.065 ±0.013 0.483 ±0.008 0.762 ±0.017 0.801 ±0.005 0.000 ±0.000 0.052 ±0.011 0.364 ±0.006 0.652 ±0.015 0.658 ±0.008
0.05–0.10 0.000 ±0.000 0.001 ±0.001 0.207 ±0.017 0.373 ±0.025 0.000 ±0.000 0.034 ±0.006 0.202 ±0.017 0.304 ±0.016 0.000 ±0.000 0.021 ±0.003 0.129 ±0.018 0.162 ±0.012
<0.05 0.000 ±0.000 0.000 ±0.000 0.001 ±0.000 0.000 ±0.000 0.000 ±0.001 0.000 ±0.000 0.000 ±0.000 0.000 ±0.001 0.000 ±0.000
<5 5–9 10–19 20–49 50–99 >=100 <5 5–9 10–19 20–49 50–99 >=100 <5 5–9 10–19 20–49 50–99 >=100
Pseudobulk read coverage at the site
Recall
1.00
0.75
0.50
0.25
0.00

Precision – NO SNP information (0 %)
BWA STAR HISAT2
Pseudobulk editing level
REDItools2
>=0.50 0.094 ±0.004 0.074 ±0.003 0.078 ±0.002 0.081 ±0.002 0.085 ±0.002 0.085 ±0.002 0.086 ±0.003 0.073 ±0.002 0.074 ±0.003 0.078 ±0.004 0.084 ±0.004 0.082 ±0.002 0.087 ±0.003 0.067 ±0.003 0.065 ±0.003 0.065 ±0.001 0.070 ±0.007 0.064 ±0.001
0.30–0.50 0.368 ±0.001 0.350 ±0.003 0.400 ±0.008 0.416 ±0.005 0.449 ±0.006 0.393 ±0.007 0.214 ±0.005 0.334 ±0.010 0.395 ±0.009 0.415 ±0.005 0.437 ±0.011 0.406 ±0.002 0.291 ±0.010 0.344 ±0.006 0.381 ±0.008 0.388 ±0.003 0.402 ±0.003 0.358 ±0.011
0.20–0.30 0.457 ±0.019 0.516 ±0.020 0.583 ±0.012 0.657 ±0.014 0.717 ±0.009 0.714 ±0.007 0.302 ±0.017 0.416 ±0.010 0.565 ±0.014 0.638 ±0.007 0.707 ±0.009 0.704 ±0.007 0.381 ±0.012 0.482 ±0.007 0.585 ±0.019 0.640 ±0.015 0.686 ±0.006 0.678 ±0.020
0.10–0.20 0.633 ±0.011 0.682 ±0.012 0.770 ±0.014 0.819 ±0.004 0.829 ±0.006 0.434 ±0.006 0.605 ±0.023 0.755 ±0.005 0.813 ±0.004 0.799 ±0.004 0.574 ±0.005 0.695 ±0.004 0.810 ±0.005 0.848 ±0.007 0.841 ±0.007
0.05–0.10 0.708 ±0.005 0.737 ±0.007 0.825 ±0.022 0.869 ±0.006 0.495 ±0.007 0.698 ±0.011 0.824 ±0.016 0.827 ±0.007 0.698 ±0.006 0.838 ±0.005 0.905 ±0.017 0.908 ±0.005
<0.05 0.643 ±0.004 0.557 ±0.005 0.321 ±0.004 0.437 ±0.015 0.416 ±0.005 0.214 ±0.003 0.703 ±0.005 0.685 ±0.007 0.405 ±0.009
JACUSA2
>=0.50 0.028 ±0.002 0.074 ±0.002 0.077 ±0.002 0.081 ±0.002 0.085 ±0.002 0.085 ±0.002 0.029 ±0.002 0.073 ±0.002 0.074 ±0.003 0.078 ±0.004 0.084 ±0.004 0.082 ±0.002 0.026 ±0.001 0.067 ±0.003 0.065 ±0.003 0.065 ±0.001 0.070 ±0.007 0.064 ±0.001
0.30–0.50 0.349 ±0.012 0.396 ±0.009 0.414 ±0.003 0.446 ±0.006 0.391 ±0.007 0.334 ±0.013 0.395 ±0.009 0.415 ±0.005 0.437 ±0.011 0.406 ±0.002 0.333 ±0.025 0.381 ±0.008 0.388 ±0.003 0.402 ±0.003 0.358 ±0.011
0.20–0.30 0.579 ±0.008 0.653 ±0.017 0.718 ±0.009 0.708 ±0.008 0.561 ±0.014 0.638 ±0.007 0.707 ±0.009 0.704 ±0.007 0.581 ±0.017 0.640 ±0.015 0.686 ±0.006 0.678 ±0.020
0.10–0.20 0.654 ±0.034 0.767 ±0.013 0.816 ±0.004 0.822 ±0.006 0.647 ±0.001 0.763 ±0.006 0.813 ±0.004 0.799 ±0.004 0.635 ±0.032 0.810 ±0.005 0.848 ±0.007 0.841 ±0.007
0.05–0.10 0.823 ±0.051 0.827 ±0.023 0.859 ±0.002 0.798 ±0.030 0.834 ±0.021 0.827 ±0.007 0.923 ±0.028 0.910 ±0.015 0.908 ±0.005
<0.05 0.737 ±0.046 0.542 ±0.006 0.763 ±0.101 0.563 ±0.009 0.845 ±0.073 0.678 ±0.012
SPRINT
>=0.50 0.744 ±0.035 0.734 ±0.015 0.718 ±0.007 0.687 ±0.020 0.697 ±0.015 0.731 ±0.006 0.646 ±0.027 0.692 ±0.024 0.673 ±0.007 0.662 ±0.030 0.677 ±0.015 0.710 ±0.003 0.703 ±0.018 0.678 ±0.018 0.661 ±0.008 0.639 ±0.025 0.672 ±0.006 0.683 ±0.010
0.30–0.50 0.971 ±0.014 0.958 ±0.008 0.954 ±0.006 0.950 ±0.008 0.946 ±0.007 0.954 ±0.003 0.887 ±0.025 0.930 ±0.007 0.946 ±0.007 0.940 ±0.006 0.936 ±0.010 0.953 ±0.002 0.965 ±0.009 0.951 ±0.007 0.938 ±0.006 0.933 ±0.018 0.937 ±0.011 0.933 ±0.006
0.20–0.30 0.986 ±0.012 0.982 ±0.007 0.984 ±0.001 0.985 ±0.002 0.995 ±0.003 0.995 ±0.004 0.927 ±0.002 0.953 ±0.009 0.972 ±0.002 0.976 ±0.006 0.989 ±0.002 0.994 ±0.005 0.980 ±0.003 0.974 ±0.003 0.973 ±0.009 0.974 ±0.006 0.985 ±0.004 0.989 ±0.004
0.10–0.20 0.990 ±0.006 0.986 ±0.001 0.991 ±0.002 0.996 ±0.001 0.998 ±0.003 0.962 ±0.010 0.972 ±0.002 0.988 ±0.002 0.994 ±0.002 0.996 ±0.004 0.992 ±0.002 0.984 ±0.003 0.990 ±0.003 0.995 ±0.002 1.000 ±0.001
0.05–0.10 0.987 ±0.002 0.982 ±0.007 0.992 ±0.002 0.994 ±0.002 0.966 ±0.008 0.977 ±0.005 0.992 ±0.005 0.998 ±0.002 0.991 ±0.003 0.991 ±0.005 0.996 ±0.002 0.995 ±0.005
<0.05 0.979 ±0.003 0.960 ±0.005 0.919 ±0.018 0.954 ±0.006 0.945 ±0.007 0.903 ±0.006 0.988 ±0.002 0.985 ±0.002 0.981 ±0.009
RED–ML
>=0.50 0.378 ±0.056 0.402 ±0.012 0.345 ±0.008 0.292 ±0.008 0.253 ±0.007 0.211 ±0.002 0.356 ±0.039 0.396 ±0.007 0.344 ±0.012 0.287 ±0.010 0.257 ±0.011 0.212 ±0.003 0.327 ±0.048 0.371 ±0.015 0.331 ±0.014 0.267 ±0.007 0.226 ±0.014 0.172 ±0.004
0.30–0.50 0.693 ±0.009 0.736 ±0.016 0.739 ±0.011 0.754 ±0.013 0.689 ±0.006 0.669 ±0.023 0.718 ±0.008 0.727 ±0.006 0.726 ±0.014 0.690 ±0.003 0.660 ±0.016 0.695 ±0.016 0.702 ±0.005 0.695 ±0.005 0.650 ±0.014
0.20–0.30 0.857 ±0.027 0.897 ±0.008 0.912 ±0.009 0.893 ±0.004 0.846 ±0.011 0.890 ±0.004 0.904 ±0.008 0.885 ±0.005 0.838 ±0.023 0.876 ±0.004 0.884 ±0.001 0.869 ±0.015
0.10–0.20 0.965 ±0.006 0.969 ±0.004 0.967 ±0.004 0.907 ±0.017 0.956 ±0.003 0.965 ±0.003 0.951 ±0.006 0.909 ±0.025 0.952 ±0.004 0.964 ±0.007 0.951 ±0.006
0.05–0.10 0.995 ±0.005 0.996 ±0.004 0.974 ±0.032 0.991 ±0.004 0.994 ±0.002 0.985 ±0.014 0.984 ±0.007 0.986 ±0.003
<0.05
<5 5–9 10–19 20–49 50–99 >=100 <5 5–9 10–19 20–49 50–99 >=100 <5 5–9 10–19 20–49 50–99 >=100
Pseudobulk read coverage at the site
Precision
1.00
0.75
0.50
0.25
0.00

Precision – COMPLETE germline–SNP list (100 %)
BWA STAR HISAT2
Pseudobulk editing level
REDItools2
>=0.50 0.426 ±0.010 0.545 ±0.009 0.615 ±0.013 0.617 ±0.012 0.612 ±0.010 0.515 ±0.003 0.339 ±0.002 0.681 ±0.011 0.764 ±0.019 0.876 ±0.017 0.886 ±0.019 0.889 ±0.003 0.451 ±0.010 0.778 ±0.014 0.833 ±0.020 0.858 ±0.010 0.906 ±0.024 0.887 ±0.007
0.30–0.50 0.686 ±0.008 0.756 ±0.005 0.824 ±0.007 0.871 ±0.002 0.892 ±0.006 0.829 ±0.004 0.301 ±0.006 0.736 ±0.018 0.857 ±0.014 0.913 ±0.008 0.934 ±0.006 0.944 ±0.006 0.482 ±0.016 0.866 ±0.017 0.937 ±0.004 0.972 ±0.004 0.968 ±0.007 0.976 ±0.001
0.20–0.30 0.752 ±0.005 0.784 ±0.020 0.835 ±0.015 0.896 ±0.004 0.936 ±0.008 0.916 ±0.007 0.413 ±0.020 0.588 ±0.008 0.808 ±0.016 0.884 ±0.009 0.935 ±0.004 0.936 ±0.011 0.592 ±0.022 0.761 ±0.003 0.921 ±0.003 0.964 ±0.005 0.981 ±0.010 0.985 ±0.005
0.10–0.20 0.804 ±0.017 0.803 ±0.008 0.867 ±0.004 0.913 ±0.001 0.917 ±0.006 0.512 ±0.009 0.707 ±0.022 0.852 ±0.010 0.902 ±0.003 0.888 ±0.008 0.725 ±0.002 0.855 ±0.006 0.944 ±0.006 0.974 ±0.001 0.965 ±0.009
0.05–0.10 0.764 ±0.008 0.767 ±0.005 0.847 ±0.019 0.883 ±0.006 0.523 ±0.009 0.726 ±0.011 0.845 ±0.016 0.836 ±0.009 0.760 ±0.011 0.885 ±0.003 0.938 ±0.013 0.929 ±0.008
<0.05 0.654 ±0.004 0.558 ±0.005 0.321 ±0.004 0.442 ±0.016 0.417 ±0.005 0.214 ±0.003 0.718 ±0.005 0.689 ±0.007 0.406 ±0.009
JACUSA2
>=0.50 0.183 ±0.016 0.521 ±0.009 0.600 ±0.014 0.607 ±0.012 0.604 ±0.009 0.500 ±0.004 0.318 ±0.023 0.680 ±0.011 0.764 ±0.018 0.876 ±0.017 0.886 ±0.019 0.889 ±0.003 0.357 ±0.001 0.778 ±0.014 0.833 ±0.020 0.858 ±0.010 0.906 ±0.024 0.887 ±0.007
0.30–0.50 0.772 ±0.016 0.815 ±0.012 0.862 ±0.004 0.887 ±0.006 0.829 ±0.004 0.785 ±0.014 0.857 ±0.014 0.913 ±0.008 0.934 ±0.006 0.944 ±0.006 0.890 ±0.006 0.937 ±0.004 0.972 ±0.004 0.968 ±0.007 0.976 ±0.001
0.20–0.30 0.838 ±0.011 0.890 ±0.006 0.935 ±0.009 0.907 ±0.005 0.816 ±0.023 0.884 ±0.009 0.935 ±0.004 0.936 ±0.011 0.933 ±0.007 0.964 ±0.005 0.981 ±0.010 0.985 ±0.005
0.10–0.20 0.798 ±0.047 0.871 ±0.004 0.910 ±0.002 0.910 ±0.009 0.824 ±0.022 0.869 ±0.007 0.902 ±0.003 0.888 ±0.008 0.866 ±0.007 0.954 ±0.012 0.974 ±0.001 0.965 ±0.009
0.05–0.10 0.862 ±0.061 0.850 ±0.022 0.873 ±0.002 0.831 ±0.034 0.857 ±0.021 0.836 ±0.009 0.961 ±0.009 0.945 ±0.009 0.929 ±0.008
<0.05 0.739 ±0.046 0.545 ±0.006 0.768 ±0.099 0.564 ±0.010 0.872 ±0.068 0.681 ±0.011
SPRINT
>=0.50 0.967 ±0.018 0.994 ±0.005 0.999 ±0.001 0.996 ±0.001 0.986 ±0.001 1.000 ±0.000 0.841 ±0.026 0.966 ±0.004 0.981 ±0.003 0.982 ±0.005 0.977 ±0.004 0.998 ±0.003 0.952 ±0.018 0.980 ±0.008 0.990 ±0.002 0.999 ±0.002 0.997 ±0.005 1.000 ±0.000
0.30–0.50 0.989 ±0.005 0.990 ±0.003 0.996 ±0.003 0.997 ±0.000 0.999 ±0.001 1.000 ±0.000 0.900 ±0.032 0.969 ±0.010 0.991 ±0.003 0.993 ±0.001 0.996 ±0.004 1.000 ±0.000 0.981 ±0.010 0.992 ±0.003 0.994 ±0.001 0.998 ±0.002 0.998 ±0.002 1.000 ±0.000
0.20–0.30 0.993 ±0.008 0.993 ±0.003 0.996 ±0.003 0.998 ±0.002 1.000 ±0.000 1.000 ±0.000 0.935 ±0.005 0.969 ±0.007 0.987 ±0.003 0.993 ±0.003 0.997 ±0.001 1.000 ±0.000 0.992 ±0.005 0.992 ±0.006 0.993 ±0.002 0.997 ±0.001 1.000 ±0.000 1.000 ±0.000
0.10–0.20 0.991 ±0.006 0.992 ±0.002 0.995 ±0.002 0.999 ±0.002 1.000 ±0.000 0.964 ±0.010 0.980 ±0.004 0.992 ±0.002 0.997 ±0.001 0.999 ±0.000 0.994 ±0.002 0.994 ±0.001 0.997 ±0.001 0.998 ±0.001 1.000 ±0.001
0.05–0.10 0.988 ±0.002 0.982 ±0.007 0.992 ±0.002 0.994 ±0.002 0.967 ±0.007 0.977 ±0.005 0.992 ±0.005 0.998 ±0.002 0.994 ±0.002 0.993 ±0.004 0.996 ±0.002 0.997 ±0.003
<0.05 0.979 ±0.003 0.960 ±0.005 0.919 ±0.018 0.954 ±0.006 0.945 ±0.006 0.903 ±0.006 0.989 ±0.002 0.985 ±0.002 0.982 ±0.009
RED–ML
>=0.50 0.936 ±0.032 0.948 ±0.008 0.891 ±0.003 0.849 ±0.012 0.783 ±0.012 0.665 ±0.011 0.906 ±0.027 0.962 ±0.002 0.956 ±0.018 0.987 ±0.005 0.984 ±0.003 0.989 ±0.007 0.906 ±0.053 0.953 ±0.012 0.965 ±0.012 0.970 ±0.005 0.980 ±0.008 0.967 ±0.013
0.30–0.50 0.980 ±0.008 0.993 ±0.002 0.995 ±0.002 0.992 ±0.003 0.961 ±0.001 0.969 ±0.009 0.980 ±0.006 0.991 ±0.002 0.989 ±0.003 0.983 ±0.002 0.980 ±0.002 0.987 ±0.003 0.991 ±0.001 0.995 ±0.003 0.998 ±0.002
0.20–0.30 0.991 ±0.003 0.994 ±0.001 0.998 ±0.002 0.989 ±0.002 0.976 ±0.005 0.989 ±0.003 0.995 ±0.001 0.993 ±0.004 0.980 ±0.005 0.991 ±0.002 0.993 ±0.005 0.997 ±0.003
0.10–0.20 0.996 ±0.002 0.997 ±0.002 0.998 ±0.001 0.970 ±0.016 0.990 ±0.006 0.994 ±0.000 0.987 ±0.001 0.979 ±0.006 0.992 ±0.002 0.995 ±0.003 0.994 ±0.001
0.05–0.10 0.998 ±0.003 0.999 ±0.001 0.979 ±0.036 0.997 ±0.003 0.994 ±0.002 0.985 ±0.014 0.997 ±0.003 0.998 ±0.004
<0.05
<5 5–9 10–19 20–49 50–99 >=100 <5 5–9 10–19 20–49 50–99 >=100 <5 5–9 10–19 20–49 50–99 >=100
Pseudobulk read coverage at the site
Precision
1.00
0.75
0.50
0.25
0.00

F1 – NO SNP information (0 %)
BWA STAR HISAT2
Pseudobulk editing level
REDItools2
>=0.50 0.171 ±0.006 0.138 ±0.004 0.144 ±0.003 0.151 ±0.003 0.157 ±0.004 0.157 ±0.003 0.157 ±0.005 0.136 ±0.003 0.138 ±0.005 0.145 ±0.006 0.155 ±0.007 0.152 ±0.003 0.158 ±0.005 0.125 ±0.005 0.122 ±0.006 0.122 ±0.002 0.131 ±0.012 0.121 ±0.002
0.30–0.50 0.524 ±0.001 0.515 ±0.004 0.569 ±0.009 0.587 ±0.005 0.619 ±0.006 0.564 ±0.007 0.347 ±0.006 0.498 ±0.010 0.565 ±0.009 0.586 ±0.005 0.608 ±0.011 0.577 ±0.002 0.423 ±0.010 0.503 ±0.006 0.549 ±0.008 0.559 ±0.003 0.573 ±0.003 0.527 ±0.012
0.20–0.30 0.611 ±0.020 0.669 ±0.018 0.731 ±0.010 0.791 ±0.010 0.833 ±0.006 0.832 ±0.004 0.452 ±0.019 0.577 ±0.010 0.719 ±0.012 0.777 ±0.005 0.828 ±0.006 0.826 ±0.005 0.510 ±0.011 0.616 ±0.005 0.725 ±0.013 0.778 ±0.011 0.813 ±0.005 0.807 ±0.015
0.10–0.20 0.750 ±0.007 0.794 ±0.009 0.866 ±0.009 0.898 ±0.002 0.904 ±0.004 0.586 ±0.005 0.741 ±0.018 0.858 ±0.003 0.896 ±0.003 0.887 ±0.003 0.657 ±0.005 0.777 ±0.005 0.885 ±0.002 0.916 ±0.004 0.912 ±0.005
0.05–0.10 0.798 ±0.002 0.837 ±0.005 0.900 ±0.012 0.926 ±0.002 0.638 ±0.006 0.813 ±0.009 0.901 ±0.010 0.903 ±0.004 0.729 ±0.006 0.877 ±0.004 0.941 ±0.010 0.949 ±0.002
<0.05 0.757 ±0.001 0.702 ±0.004 0.482 ±0.005 0.590 ±0.013 0.578 ±0.005 0.350 ±0.004 0.734 ±0.004 0.761 ±0.002 0.560 ±0.009
JACUSA2
>=0.50 0.050 ±0.003 0.137 ±0.004 0.143 ±0.003 0.150 ±0.003 0.156 ±0.004 0.156 ±0.003 0.051 ±0.003 0.135 ±0.003 0.138 ±0.005 0.145 ±0.006 0.155 ±0.007 0.152 ±0.003 0.045 ±0.002 0.123 ±0.005 0.122 ±0.006 0.122 ±0.002 0.131 ±0.012 0.121 ±0.002
0.30–0.50 0.376 ±0.013 0.556 ±0.009 0.583 ±0.003 0.616 ±0.006 0.562 ±0.007 0.356 ±0.014 0.555 ±0.008 0.585 ±0.005 0.607 ±0.011 0.577 ±0.002 0.301 ±0.022 0.514 ±0.007 0.554 ±0.003 0.571 ±0.003 0.527 ±0.013
0.20–0.30 0.639 ±0.004 0.775 ±0.013 0.830 ±0.006 0.827 ±0.005 0.613 ±0.005 0.764 ±0.006 0.825 ±0.006 0.825 ±0.005 0.538 ±0.011 0.730 ±0.013 0.806 ±0.004 0.805 ±0.015
0.10–0.20 0.139 ±0.019 0.688 ±0.003 0.887 ±0.001 0.897 ±0.003 0.125 ±0.010 0.674 ±0.003 0.891 ±0.001 0.885 ±0.002 0.082 ±0.013 0.574 ±0.002 0.886 ±0.003 0.908 ±0.003
0.05–0.10 0.124 ±0.008 0.802 ±0.008 0.912 ±0.002 0.116 ±0.006 0.795 ±0.008 0.899 ±0.003 0.069 ±0.002 0.699 ±0.011 0.924 ±0.003
<0.05 0.099 ±0.010 0.469 ±0.001 0.089 ±0.008 0.475 ±0.008 0.045 ±0.011 0.450 ±0.010
SPRINT
>=0.50 0.488 ±0.032 0.632 ±0.008 0.700 ±0.007 0.739 ±0.009 0.765 ±0.020 0.783 ±0.004 0.466 ±0.022 0.621 ±0.015 0.681 ±0.006 0.725 ±0.017 0.754 ±0.012 0.770 ±0.004 0.418 ±0.027 0.594 ±0.010 0.668 ±0.004 0.707 ±0.012 0.750 ±0.014 0.755 ±0.011
0.30–0.50 0.425 ±0.034 0.677 ±0.012 0.806 ±0.008 0.861 ±0.007 0.875 ±0.006 0.886 ±0.007 0.421 ±0.043 0.677 ±0.009 0.811 ±0.006 0.860 ±0.006 0.872 ±0.008 0.885 ±0.006 0.371 ±0.026 0.646 ±0.010 0.789 ±0.007 0.852 ±0.011 0.871 ±0.012 0.876 ±0.004
0.20–0.30 0.495 ±0.027 0.623 ±0.006 0.794 ±0.008 0.879 ±0.004 0.893 ±0.008 0.885 ±0.006 0.491 ±0.029 0.621 ±0.009 0.798 ±0.012 0.876 ±0.005 0.895 ±0.006 0.884 ±0.005 0.437 ±0.027 0.574 ±0.011 0.769 ±0.015 0.869 ±0.000 0.891 ±0.006 0.881 ±0.006
0.10–0.20 0.552 ±0.008 0.733 ±0.003 0.858 ±0.009 0.895 ±0.009 0.904 ±0.002 0.553 ±0.012 0.737 ±0.005 0.863 ±0.008 0.897 ±0.011 0.904 ±0.001 0.488 ±0.002 0.693 ±0.006 0.849 ±0.008 0.893 ±0.009 0.905 ±0.003
0.05–0.10 0.638 ±0.021 0.826 ±0.013 0.892 ±0.007 0.903 ±0.006 0.635 ±0.017 0.828 ±0.013 0.895 ±0.009 0.907 ±0.008 0.574 ±0.023 0.797 ±0.011 0.889 ±0.008 0.906 ±0.004
<0.05 0.701 ±0.012 0.789 ±0.005 0.822 ±0.013 0.698 ±0.014 0.786 ±0.004 0.821 ±0.008 0.641 ±0.014 0.755 ±0.002 0.815 ±0.005
RED–ML
>=0.50 0.112 ±0.022 0.542 ±0.009 0.502 ±0.008 0.447 ±0.010 0.401 ±0.009 0.342 ±0.004 0.106 ±0.018 0.529 ±0.007 0.500 ±0.012 0.440 ±0.012 0.404 ±0.014 0.344 ±0.005 0.074 ±0.017 0.470 ±0.015 0.480 ±0.014 0.414 ±0.010 0.364 ±0.018 0.288 ±0.006
0.30–0.50 0.494 ±0.015 0.795 ±0.011 0.821 ±0.009 0.831 ±0.012 0.781 ±0.004 0.461 ±0.017 0.783 ±0.003 0.811 ±0.004 0.809 ±0.010 0.780 ±0.002 0.368 ±0.020 0.715 ±0.013 0.783 ±0.006 0.776 ±0.011 0.738 ±0.009
0.20–0.30 0.632 ±0.013 0.881 ±0.003 0.894 ±0.008 0.886 ±0.004 0.704 ±0.008 0.869 ±0.006 0.879 ±0.008 0.875 ±0.004 0.590 ±0.009 0.812 ±0.003 0.842 ±0.011 0.835 ±0.010
0.10–0.20 0.634 ±0.009 0.869 ±0.008 0.894 ±0.006 0.121 ±0.022 0.641 ±0.007 0.852 ±0.010 0.870 ±0.005 0.098 ±0.020 0.527 ±0.005 0.778 ±0.009 0.778 ±0.004
0.05–0.10 0.343 ±0.024 0.542 ±0.026 0.065 ±0.010 0.335 ±0.024 0.466 ±0.018 0.042 ±0.006 0.228 ±0.028 0.279 ±0.017
<0.05
<5 5–9 10–19 20–49 50–99 >=100 <5 5–9 10–19 20–49 50–99 >=100 <5 5–9 10–19 20–49 50–99 >=100
Pseudobulk read coverage at the site
F1
1.00
0.75
0.50
0.25
0.00

F1 – COMPLETE germline–SNP list (100 %)
BWA STAR HISAT2
Pseudobulk editing level
REDItools2
>=0.50 0.585 ±0.010 0.701 ±0.007 0.759 ±0.010 0.763 ±0.009 0.759 ±0.009 0.678 ±0.002 0.498 ±0.002 0.807 ±0.008 0.864 ±0.013 0.933 ±0.010 0.940 ±0.011 0.941 ±0.002 0.584 ±0.008 0.862 ±0.010 0.906 ±0.011 0.923 ±0.005 0.950 ±0.013 0.938 ±0.004
0.30–0.50 0.783 ±0.007 0.850 ±0.003 0.897 ±0.004 0.930 ±0.001 0.942 ±0.004 0.906 ±0.002 0.452 ±0.005 0.841 ±0.011 0.919 ±0.008 0.954 ±0.003 0.965 ±0.003 0.970 ±0.004 0.594 ±0.012 0.900 ±0.012 0.958 ±0.002 0.984 ±0.003 0.983 ±0.004 0.987 ±0.000
0.20–0.30 0.827 ±0.008 0.859 ±0.014 0.901 ±0.008 0.942 ±0.002 0.964 ±0.005 0.955 ±0.003 0.567 ±0.020 0.724 ±0.005 0.889 ±0.011 0.936 ±0.004 0.966 ±0.002 0.966 ±0.006 0.670 ±0.009 0.805 ±0.003 0.937 ±0.005 0.977 ±0.004 0.989 ±0.006 0.991 ±0.004
0.10–0.20 0.858 ±0.009 0.870 ±0.005 0.924 ±0.003 0.952 ±0.000 0.954 ±0.002 0.653 ±0.007 0.813 ±0.016 0.917 ±0.006 0.948 ±0.002 0.939 ±0.004 0.745 ±0.004 0.868 ±0.004 0.959 ±0.005 0.984 ±0.001 0.980 ±0.005
0.05–0.10 0.832 ±0.003 0.857 ±0.004 0.912 ±0.011 0.934 ±0.002 0.661 ±0.007 0.832 ±0.010 0.914 ±0.010 0.908 ±0.006 0.761 ±0.009 0.901 ±0.006 0.958 ±0.008 0.960 ±0.004
<0.05 0.765 ±0.002 0.703 ±0.004 0.482 ±0.005 0.594 ±0.014 0.579 ±0.005 0.350 ±0.004 0.742 ±0.006 0.764 ±0.003 0.561 ±0.009
JACUSA2
>=0.50 0.192 ±0.015 0.665 ±0.006 0.743 ±0.012 0.754 ±0.008 0.753 ±0.008 0.665 ±0.003 0.243 ±0.018 0.773 ±0.009 0.858 ±0.012 0.932 ±0.011 0.940 ±0.011 0.940 ±0.002 0.216 ±0.015 0.751 ±0.015 0.882 ±0.007 0.920 ±0.005 0.950 ±0.013 0.938 ±0.004
0.30–0.50 0.533 ±0.017 0.868 ±0.006 0.920 ±0.003 0.938 ±0.004 0.906 ±0.002 0.514 ±0.019 0.892 ±0.005 0.951 ±0.004 0.964 ±0.003 0.970 ±0.004 0.419 ±0.023 0.857 ±0.006 0.970 ±0.001 0.978 ±0.004 0.987 ±0.000
0.20–0.30 0.771 ±0.002 0.920 ±0.005 0.959 ±0.007 0.949 ±0.003 0.739 ±0.007 0.917 ±0.003 0.962 ±0.002 0.965 ±0.006 0.651 ±0.004 0.903 ±0.007 0.979 ±0.005 0.988 ±0.004
0.10–0.20 0.141 ±0.019 0.727 ±0.006 0.940 ±0.002 0.947 ±0.003 0.128 ±0.011 0.712 ±0.001 0.942 ±0.004 0.937 ±0.003 0.083 ±0.014 0.606 ±0.003 0.951 ±0.002 0.975 ±0.003
0.05–0.10 0.125 ±0.008 0.813 ±0.008 0.920 ±0.001 0.116 ±0.006 0.805 ±0.007 0.904 ±0.005 0.069 ±0.002 0.710 ±0.015 0.934 ±0.005
<0.05 0.099 ±0.010 0.470 ±0.001 0.089 ±0.008 0.475 ±0.008 0.045 ±0.011 0.451 ±0.010
SPRINT
>=0.50 0.528 ±0.031 0.712 ±0.005 0.811 ±0.010 0.888 ±0.007 0.912 ±0.022 0.915 ±0.008 0.509 ±0.021 0.711 ±0.006 0.810 ±0.012 0.884 ±0.005 0.909 ±0.020 0.913 ±0.007 0.453 ±0.029 0.686 ±0.004 0.802 ±0.010 0.883 ±0.005 0.917 ±0.024 0.916 ±0.008
0.30–0.50 0.427 ±0.035 0.684 ±0.013 0.820 ±0.008 0.880 ±0.004 0.897 ±0.010 0.906 ±0.006 0.422 ±0.044 0.688 ±0.011 0.827 ±0.003 0.882 ±0.004 0.898 ±0.012 0.904 ±0.007 0.373 ±0.027 0.655 ±0.011 0.808 ±0.006 0.879 ±0.004 0.896 ±0.012 0.905 ±0.006
0.20–0.30 0.496 ±0.027 0.625 ±0.006 0.797 ±0.006 0.884 ±0.004 0.895 ±0.007 0.887 ±0.007 0.492 ±0.029 0.624 ±0.009 0.803 ±0.012 0.883 ±0.004 0.898 ±0.006 0.887 ±0.007 0.438 ±0.027 0.577 ±0.011 0.775 ±0.013 0.878 ±0.002 0.896 ±0.005 0.885 ±0.008
0.10–0.20 0.553 ±0.009 0.734 ±0.004 0.860 ±0.009 0.896 ±0.009 0.905 ±0.003 0.553 ±0.012 0.739 ±0.005 0.865 ±0.009 0.899 ±0.010 0.905 ±0.001 0.488 ±0.002 0.695 ±0.006 0.852 ±0.008 0.894 ±0.010 0.905 ±0.003
0.05–0.10 0.638 ±0.020 0.826 ±0.014 0.892 ±0.008 0.903 ±0.006 0.636 ±0.017 0.828 ±0.013 0.895 ±0.009 0.907 ±0.008 0.574 ±0.023 0.798 ±0.011 0.889 ±0.008 0.906 ±0.005
<0.05 0.701 ±0.012 0.789 ±0.005 0.822 ±0.013 0.698 ±0.014 0.787 ±0.004 0.821 ±0.008 0.641 ±0.014 0.755 ±0.002 0.815 ±0.004
RED–ML
>=0.50 0.122 ±0.024 0.887 ±0.006 0.908 ±0.002 0.896 ±0.008 0.863 ±0.007 0.767 ±0.012 0.117 ±0.020 0.873 ±0.008 0.936 ±0.010 0.966 ±0.005 0.969 ±0.004 0.949 ±0.003 0.080 ±0.019 0.768 ±0.016 0.916 ±0.001 0.946 ±0.010 0.956 ±0.011 0.926 ±0.007
0.30–0.50 0.551 ±0.017 0.924 ±0.005 0.959 ±0.004 0.958 ±0.009 0.931 ±0.001 0.516 ±0.016 0.917 ±0.007 0.953 ±0.002 0.950 ±0.009 0.938 ±0.003 0.405 ±0.022 0.842 ±0.006 0.935 ±0.004 0.933 ±0.011 0.920 ±0.003
0.20–0.30 0.665 ±0.007 0.925 ±0.002 0.934 ±0.004 0.931 ±0.001 0.745 ±0.005 0.914 ±0.004 0.920 ±0.005 0.924 ±0.003 0.621 ±0.003 0.858 ±0.003 0.889 ±0.014 0.890 ±0.004
0.10–0.20 0.641 ±0.011 0.881 ±0.008 0.906 ±0.004 0.121 ±0.022 0.649 ±0.009 0.863 ±0.011 0.885 ±0.003 0.098 ±0.020 0.533 ±0.006 0.788 ±0.011 0.792 ±0.006
0.05–0.10 0.343 ±0.024 0.542 ±0.026 0.065 ±0.010 0.336 ±0.024 0.466 ±0.018 0.042 ±0.006 0.228 ±0.028 0.279 ±0.018
<0.05
<5 5–9 10–19 20–49 50–99 >=100 <5 5–9 10–19 20–49 50–99 >=100 <5 5–9 10–19 20–49 50–99 >=100
Pseudobulk read coverage at the site
F1
1.00
0.75
0.50
0.25
0.00

**Fig. S7 RNA editing detection performance across editing levels and read coverage.**

Heatmaps showing recall (top), precision (middle) and F1 scores (bottom) for four RNA editing detection tools (REDItools2, JACUSA2, SPRINT and RED-ML) combined with three aligners (BWA, STAR and HISAT2), stratified by pseudobulk RNA editing level and read coverage. Precision and F1 scores were evaluated without SNP filtering (0%) and with complete SNP annotation (100%), where all simulated germline SNP positions were used for post hoc filtering of predicted editing sites. Recall was identical under both conditions because SNP filtering removed only false-positive calls. Recall was stratified using ground-truth editing levels and read depths, whereas precision was stratified using caller-estimated values. The values labeled F1 are harmonic means of these two values and are not standard F1 scores (Methods). To include low-support editing events, the evaluation thresholds were relaxed to a minimum alternative-allele read count of 1 and total read depth of 2. For each of three simulation replicates, results were pooled across four chromosomes (chr1, chr2, chr3 and chr19). Heatmap values represent the mean ± standard deviation across replicates. Gray cells indicate bins containing fewer than 20 simulated sites or insufficient data for evaluation.

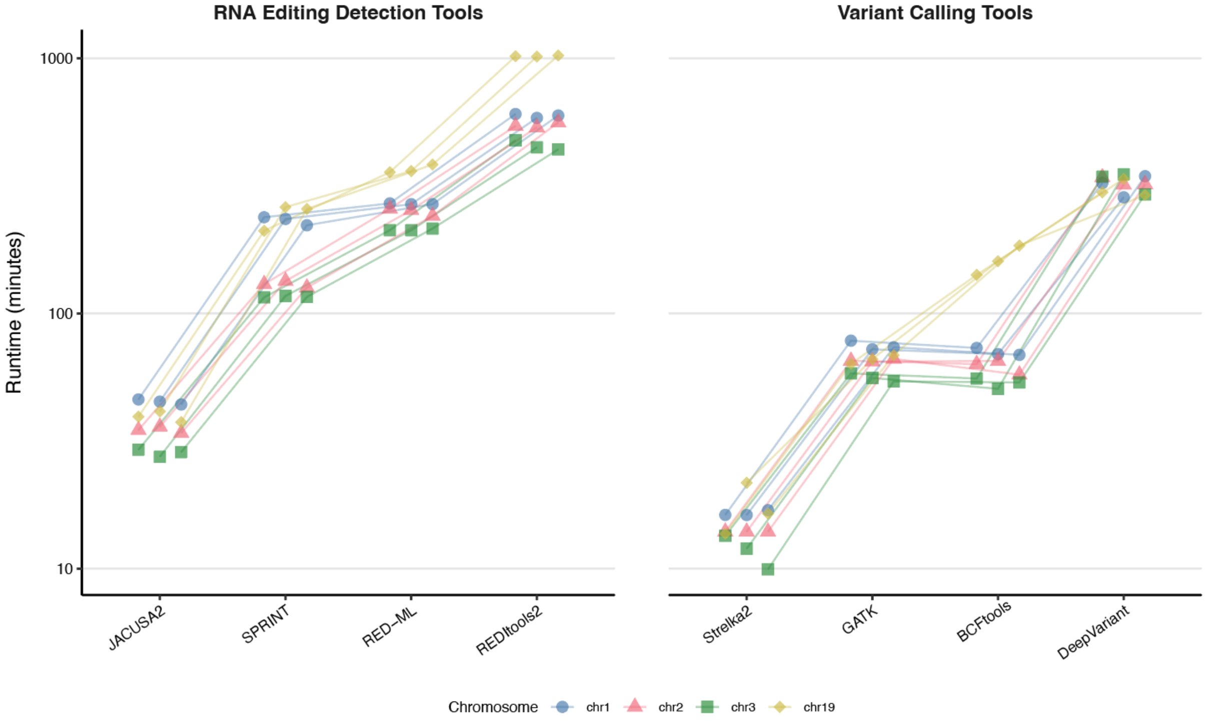


**Fig. S8 Runtime comparison of RNA editing detection and variant calling tools**

Wall-clock runtimes of four RNA editing detection tools (left) and four variant callers (right). Each point shows the total runtime of one tool on one chromosome–replicate dataset, summed over its three runs on BWA, STAR and HISAT2 alignments. Lines connect the same dataset across tools. RNA editing tools were run using one CPU core and variant callers using eight CPU cores. Runtimes are shown in minutes on a logarithmic scale.

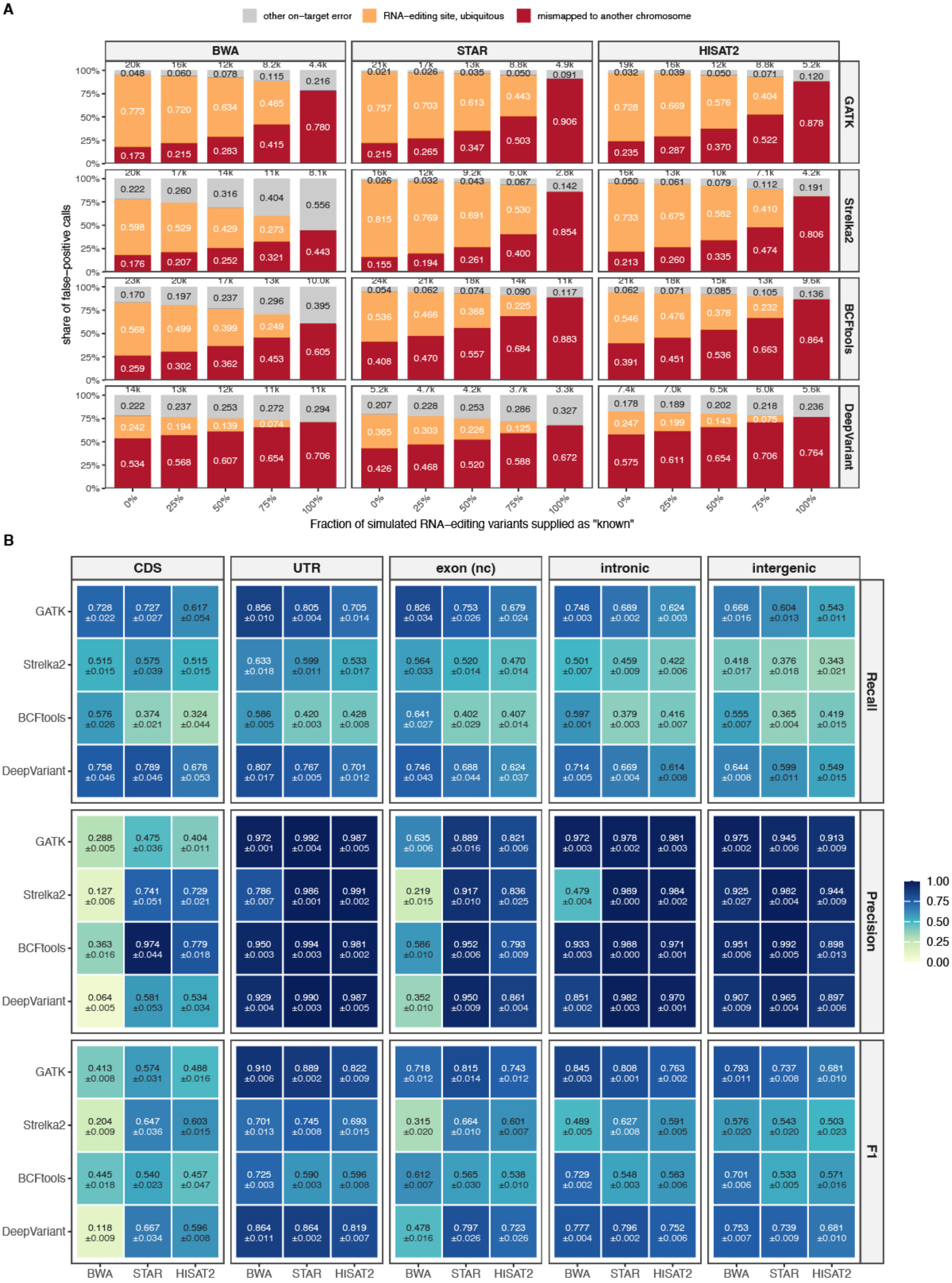

A
other on–target error
RNA–editing site, ubiquitous
mismapped to another chromosome
share of false–positive calls
BWA
STAR
HISAT2
GATK
100% 75% 50% 25% 0%
20k 16k 12k 8.2k 4.4k
0.048 0.060 0.078 0.115 0.216
0.773 0.720 0.634 0.465
0.173 0.215 0.283 0.415 0.780
21k 17k 13k 8.8k 4.9k
0.021 0.026 0.035 0.050 0.091
0.757 0.703 0.613 0.443
0.215 0.265 0.347 0.503 0.906
19k 16k 12k 8.8k 5.2k
0.032 0.039 0.050 0.071 0.120
0.728 0.669 0.576 0.404
0.235 0.287 0.370 0.522 0.878
Strelka2
100% 75% 50% 25% 0%
20k 17k 14k 11k 8.1k
0.222 0.260 0.316 0.404 0.556
0.598 0.529 0.429 0.273
0.176 0.207 0.252 0.321 0.443
16k 12k 9.2k 6.0k 2.8k
0.026 0.032 0.043 0.067 0.142
0.815 0.769 0.691 0.530
0.155 0.194 0.261 0.400 0.854
16k 13k 10k 7.1k 4.2k
0.050 0.061 0.079 0.112 0.191
0.733 0.675 0.582 0.410
0.213 0.260 0.335 0.474 0.806
BCFtools
100% 75% 50% 25% 0%
23k 20k 17k 13k 10.0k
0.170 0.197 0.237 0.296 0.395
0.568 0.499 0.399 0.249
0.259 0.302 0.362 0.453 0.605
24k 21k 18k 14k 11k
0.054 0.062 0.074 0.090 0.117
0.536 0.466 0.368 0.225
0.408 0.470 0.557 0.684 0.883
21k 18k 15k 13k 9.6k
0.062 0.071 0.085 0.105 0.136
0.546 0.476 0.378 0.232
0.391 0.451 0.536 0.663 0.864
DeepVariant
100% 75% 50% 25% 0%
14k 13k 12k 11k 11k
0.222 0.237 0.253 0.272 0.294
0.242 0.194 0.139 0.074
0.534 0.568 0.607 0.654 0.706
5.2k 4.7k 4.2k 3.7k 3.3k
0.207 0.228 0.253 0.286 0.327
0.365 0.303 0.226 0.125
0.426 0.468 0.520 0.588 0.672
7.4k 7.0k 6.5k 6.0k 5.6k
0.178 0.189 0.202 0.218 0.236
0.247 0.199 0.143 0.075
0.575 0.611 0.654 0.706 0.764
0% 25% 50% 75% 100%
0% 25% 50% 75% 100%
0% 25% 50% 75% 100%
Fraction of simulated RNA–editing variants supplied as "known"
B
CDS
UTR
exon (nc)
intronic
intergenic
Recall
GATK
0.728 ±0.022 0.727 ±0.027 0.617 ±0.054
0.856 ±0.010 0.805 ±0.004 0.705 ±0.014
0.826 ±0.034 0.753 ±0.026 0.679 ±0.024
0.748 ±0.003 0.689 ±0.002 0.624 ±0.003
0.668 ±0.016 0.604 ±0.013 0.543 ±0.011
Strelka2
0.515 ±0.015 0.575 ±0.039 0.515 ±0.015
0.633 ±0.018 0.599 ±0.011 0.533 ±0.017
0.564 ±0.033 0.520 ±0.014 0.470 ±0.014
0.501 ±0.007 0.459 ±0.009 0.422 ±0.006
0.418 ±0.017 0.376 ±0.018 0.343 ±0.021
BCFtools
0.576 ±0.026 0.374 ±0.021 0.324 ±0.044
0.586 ±0.005 0.420 ±0.003 0.428 ±0.008
0.641 ±0.027 0.402 ±0.029 0.407 ±0.014
0.597 ±0.001 0.379 ±0.003 0.416 ±0.007
0.555 ±0.007 0.365 ±0.004 0.419 ±0.015
DeepVariant
0.758 ±0.046 0.789 ±0.046 0.678 ±0.053
0.807 ±0.017 0.767 ±0.005 0.701 ±0.012
0.746 ±0.043 0.688 ±0.044 0.624 ±0.037
0.714 ±0.005 0.669 ±0.004 0.614 ±0.008
0.644 ±0.008 0.599 ±0.011 0.549 ±0.015
Precision
GATK
0.288 ±0.005 0.475 ±0.036 0.404 ±0.011
0.972 ±0.001 0.992 ±0.004 0.987 ±0.005
0.635 ±0.006 0.889 ±0.016 0.821 ±0.006
0.972 ±0.003 0.978 ±0.002 0.981 ±0.003
0.975 ±0.002 0.945 ±0.006 0.913 ±0.009
Strelka2
0.127 ±0.006 0.741 ±0.051 0.729 ±0.021
0.786 ±0.007 0.986 ±0.001 0.991 ±0.002
0.219 ±0.015 0.917 ±0.010 0.836 ±0.025
0.479 ±0.004 0.989 ±0.000 0.984 ±0.002
0.925 ±0.027 0.982 ±0.004 0.944 ±0.009
BCFtools
0.363 ±0.016 0.974 ±0.044 0.779 ±0.018
0.950 ±0.003 0.994 ±0.003 0.981 ±0.002
0.586 ±0.010 0.952 ±0.006 0.793 ±0.009
0.933 ±0.003 0.988 ±0.000 0.971 ±0.001
0.951 ±0.006 0.992 ±0.005 0.898 ±0.013
DeepVariant
0.064 ±0.005 0.581 ±0.053 0.534 ±0.034
0.929 ±0.004 0.990 ±0.003 0.987 ±0.005
0.352 ±0.010 0.950 ±0.009 0.861 ±0.004
0.851 ±0.002 0.982 ±0.003 0.970 ±0.001
0.907 ±0.009 0.965 ±0.004 0.897 ±0.006
F1
GATK
0.413 ±0.008 0.574 ±0.031 0.488 ±0.016
0.910 ±0.006 0.889 ±0.002 0.822 ±0.009
0.718 ±0.012 0.815 ±0.014 0.743 ±0.012
0.845 ±0.003 0.808 ±0.001 0.763 ±0.002
0.793 ±0.011 0.737 ±0.008 0.681 ±0.010
Strelka2
0.204 ±0.009 0.647 ±0.036 0.603 ±0.015
0.701 ±0.013 0.745 ±0.008 0.693 ±0.015
0.315 ±0.020 0.664 ±0.010 0.601 ±0.007
0.489 ±0.005 0.627 ±0.008 0.591 ±0.005
0.576 ±0.020 0.543 ±0.020 0.503 ±0.023
BCFtools
0.445 ±0.018 0.540 ±0.023 0.457 ±0.047
0.725 ±0.003 0.590 ±0.003 0.596 ±0.008
0.612 ±0.007 0.565 ±0.030 0.538 ±0.010
0.729 ±0.002 0.548 ±0.003 0.583 ±0.006
0.701 ±0.006 0.533 ±0.005 0.571 ±0.016
DeepVariant
0.118 ±0.009 0.667 ±0.034 0.596 ±0.008
0.864 ±0.011 0.864 ±0.002 0.819 ±0.007
0.478 ±0.016 0.797 ±0.026 0.723 ±0.026
0.777 ±0.004 0.796 ±0.002 0.752 ±0.006
0.753 ±0.007 0.739 ±0.009 0.681 ±0.010
BWA STAR HISAT2
BWA STAR HISAT2
BWA STAR HISAT2
BWA STAR HISAT2
BWA STAR HISAT2
1.00
0.75
0.50
0.25
0.00

**Fig. S9 Sources of false-positive SNP calls and genomic-region-specific indel detection performance.**

(A) Composition of false-positive germline SNP calls across five levels of RNA editing annotation completeness (0%, 25%, 50%, 75% and 100%). Categories accounting for less than 1% of false-positive calls are not labeled, so the plot shows three categories: ubiquitous RNA editing sites, reads mismapped to another chromosome, and other on-target errors. Other on-target errors were defined as false-positive calls located on the simulated chromosomes (chr1, chr2, chr3, and chr19) that could not be attributed to any of the other specified error categories. For each replicate, false-positive calls were pooled across the four chromosomes, and the proportion attributable to each category was calculated. Stacked bars represent the mean proportions across three simulation replicates, with the mean total number of false-positive calls shown above each bar. All category-specific false-positive counts pooled across three simulation replicates are provided in Supplementary Table 3. (B) Germline indel detection performance stratified by genomic annotation categories, including coding sequences (CDS), untranslated regions (UTRs), noncoding exons (exon nc), introns and intergenic regions. Heatmaps show recall, precision and F1 scores for four variant callers (GATK HaplotypeCaller, Strelka2, BCFtools and DeepVariant) combined with three aligners (BWA, STAR and HISAT2). Heatmap values represent the mean ± standard deviation across three simulation replicates, with results pooled across chromosomes 1, 2, 3 and 19 within each replicate.

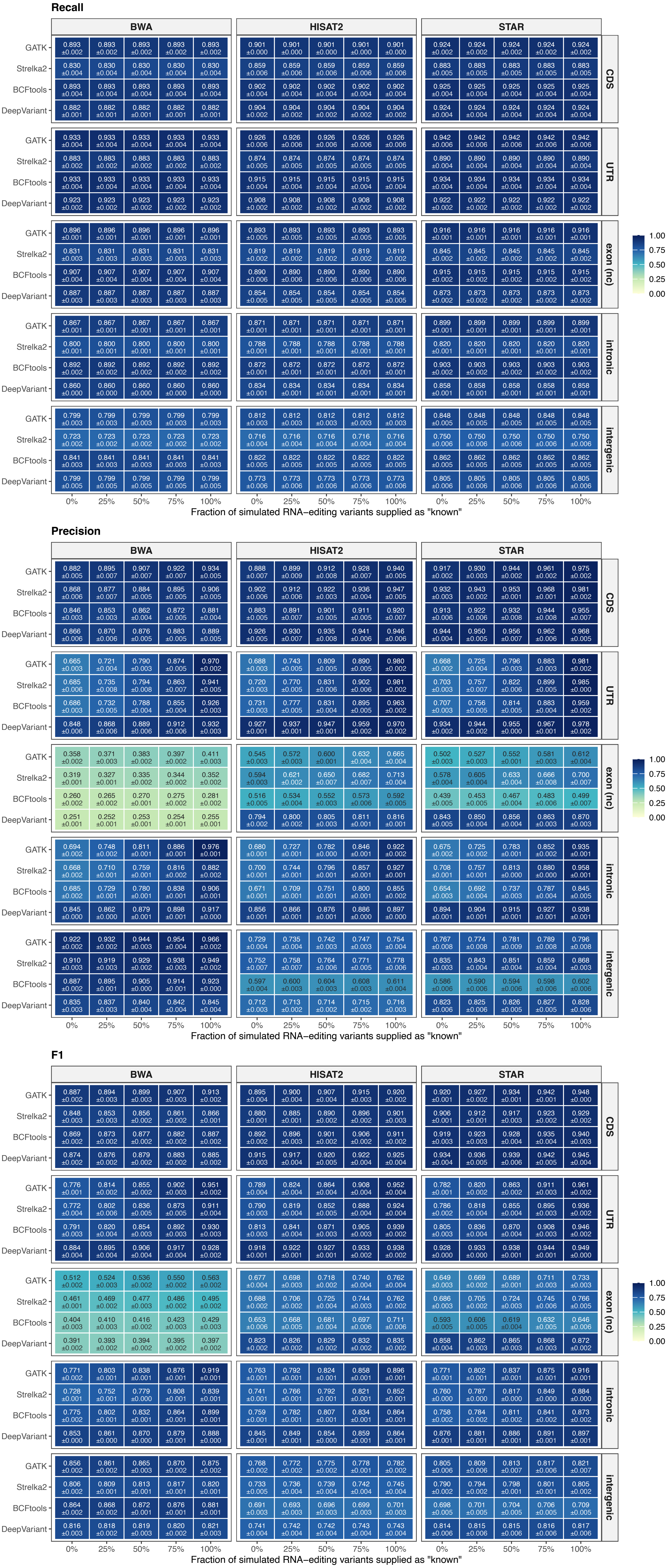

Recall
BWA HISAT2 STAR
CDS
GATK 0.893 ±0.002 0.893 ±0.002 0.893 ±0.002 0.893 ±0.002 0.893 ±0.002 0.901 ±0.000 0.901 ±0.000 0.901 ±0.000 0.901 ±0.000 0.901 ±0.000 0.924 ±0.002 0.924 ±0.002 0.924 ±0.002 0.924 ±0.002 0.924 ±0.002
Strelka2 0.830 ±0.004 0.830 ±0.004 0.830 ±0.004 0.830 ±0.004 0.830 ±0.004 0.859 ±0.006 0.859 ±0.006 0.859 ±0.006 0.859 ±0.006 0.859 ±0.006 0.883 ±0.005 0.883 ±0.005 0.883 ±0.005 0.883 ±0.005 0.883 ±0.005
BCFtools 0.893 ±0.004 0.893 ±0.004 0.893 ±0.004 0.893 ±0.004 0.893 ±0.004 0.902 ±0.004 0.902 ±0.004 0.902 ±0.004 0.902 ±0.004 0.902 ±0.004 0.925 ±0.004 0.925 ±0.004 0.925 ±0.004 0.925 ±0.004 0.925 ±0.004
DeepVariant 0.882 ±0.001 0.882 ±0.001 0.882 ±0.001 0.882 ±0.001 0.882 ±0.001 0.904 ±0.002 0.904 ±0.002 0.904 ±0.002 0.904 ±0.002 0.904 ±0.002 0.924 ±0.004 0.924 ±0.004 0.924 ±0.004 0.924 ±0.004 0.924 ±0.004
UTR
GATK 0.933 ±0.004 0.933 ±0.004 0.933 ±0.004 0.933 ±0.004 0.933 ±0.004 0.926 ±0.006 0.926 ±0.006 0.926 ±0.006 0.926 ±0.006 0.926 ±0.006 0.942 ±0.006 0.942 ±0.006 0.942 ±0.006 0.942 ±0.006 0.942 ±0.006
Strelka2 0.883 ±0.002 0.883 ±0.002 0.883 ±0.002 0.883 ±0.002 0.883 ±0.002 0.874 ±0.005 0.874 ±0.005 0.874 ±0.005 0.874 ±0.005 0.874 ±0.005 0.890 ±0.004 0.890 ±0.004 0.890 ±0.004 0.890 ±0.004 0.890 ±0.004
BCFtools 0.933 ±0.004 0.933 ±0.004 0.933 ±0.004 0.933 ±0.004 0.933 ±0.004 0.915 ±0.004 0.915 ±0.004 0.915 ±0.004 0.915 ±0.004 0.915 ±0.004 0.934 ±0.004 0.934 ±0.004 0.934 ±0.004 0.934 ±0.004 0.934 ±0.004
DeepVariant 0.923 ±0.002 0.923 ±0.002 0.923 ±0.002 0.923 ±0.002 0.923 ±0.002 0.908 ±0.002 0.908 ±0.002 0.908 ±0.002 0.908 ±0.002 0.908 ±0.002 0.922 ±0.002 0.922 ±0.002 0.922 ±0.002 0.922 ±0.002 0.922 ±0.002
exon (nc)
GATK 0.896 ±0.001 0.896 ±0.001 0.896 ±0.001 0.896 ±0.001 0.896 ±0.001 0.893 ±0.005 0.893 ±0.005 0.893 ±0.005 0.893 ±0.005 0.893 ±0.005 0.916 ±0.001 0.916 ±0.001 0.916 ±0.001 0.916 ±0.001 0.916 ±0.001
Strelka2 0.831 ±0.003 0.831 ±0.003 0.831 ±0.003 0.831 ±0.003 0.831 ±0.003 0.819 ±0.002 0.819 ±0.002 0.819 ±0.002 0.819 ±0.002 0.819 ±0.002 0.845 ±0.002 0.845 ±0.002 0.845 ±0.002 0.845 ±0.002 0.845 ±0.002
BCFtools 0.907 ±0.004 0.907 ±0.004 0.907 ±0.004 0.907 ±0.004 0.907 ±0.004 0.890 ±0.006 0.890 ±0.006 0.890 ±0.006 0.890 ±0.006 0.890 ±0.006 0.915 ±0.002 0.915 ±0.002 0.915 ±0.002 0.915 ±0.002 0.915 ±0.002
DeepVariant 0.887 ±0.003 0.887 ±0.003 0.887 ±0.003 0.887 ±0.003 0.887 ±0.003 0.854 ±0.005 0.854 ±0.005 0.854 ±0.005 0.854 ±0.005 0.854 ±0.005 0.873 ±0.002 0.873 ±0.002 0.873 ±0.002 0.873 ±0.002 0.873 ±0.002
intronic
GATK 0.867 ±0.001 0.867 ±0.001 0.867 ±0.001 0.867 ±0.001 0.867 ±0.001 0.871 ±0.001 0.871 ±0.001 0.871 ±0.001 0.871 ±0.001 0.871 ±0.001 0.899 ±0.001 0.899 ±0.001 0.899 ±0.001 0.899 ±0.001 0.899 ±0.001
Strelka2 0.800 ±0.001 0.800 ±0.001 0.800 ±0.001 0.800 ±0.001 0.800 ±0.001 0.788 ±0.001 0.788 ±0.001 0.788 ±0.001 0.788 ±0.001 0.788 ±0.001 0.820 ±0.001 0.820 ±0.001 0.820 ±0.001 0.820 ±0.001 0.820 ±0.001
BCFtools 0.892 ±0.002 0.892 ±0.002 0.892 ±0.002 0.892 ±0.002 0.892 ±0.002 0.872 ±0.001 0.872 ±0.001 0.872 ±0.001 0.872 ±0.001 0.872 ±0.001 0.903 ±0.002 0.903 ±0.002 0.903 ±0.002 0.903 ±0.002 0.903 ±0.002
DeepVariant 0.860 ±0.000 0.860 ±0.000 0.860 ±0.000 0.860 ±0.000 0.860 ±0.000 0.834 ±0.001 0.834 ±0.001 0.834 ±0.001 0.834 ±0.001 0.834 ±0.001 0.858 ±0.001 0.858 ±0.001 0.858 ±0.001 0.858 ±0.001 0.858 ±0.001
intergenic
GATK 0.799 ±0.003 0.799 ±0.003 0.799 ±0.003 0.799 ±0.003 0.799 ±0.003 0.812 ±0.003 0.812 ±0.003 0.812 ±0.003 0.812 ±0.003 0.812 ±0.003 0.848 ±0.005 0.848 ±0.005 0.848 ±0.005 0.848 ±0.005 0.848 ±0.005
Strelka2 0.723 ±0.002 0.723 ±0.002 0.723 ±0.002 0.723 ±0.002 0.723 ±0.002 0.716 ±0.004 0.716 ±0.004 0.716 ±0.004 0.716 ±0.004 0.716 ±0.004 0.750 ±0.006 0.750 ±0.006 0.750 ±0.006 0.750 ±0.006 0.750 ±0.006
BCFtools 0.841 ±0.003 0.841 ±0.003 0.841 ±0.003 0.841 ±0.003 0.841 ±0.003 0.822 ±0.005 0.822 ±0.005 0.822 ±0.005 0.822 ±0.005 0.822 ±0.005 0.862 ±0.005 0.862 ±0.005 0.862 ±0.005 0.862 ±0.005 0.862 ±0.005
DeepVariant 0.799 ±0.005 0.799 ±0.005 0.799 ±0.005 0.799 ±0.005 0.799 ±0.005 0.773 ±0.006 0.773 ±0.006 0.773 ±0.006 0.773 ±0.006 0.773 ±0.006 0.805 ±0.006 0.805 ±0.006 0.805 ±0.006 0.805 ±0.006 0.805 ±0.006
0% 25% 50% 75% 100% 0% 25% 50% 75% 100% 0% 25% 50% 75% 100%
Fraction of simulated RNA−editing variants supplied as "known"
1.00 0.75 0.50 0.25 0.00
Precision
BWA HISAT2 STAR
CDS
GATK 0.882 ±0.005 0.895 ±0.007 0.907 ±0.007 0.922 ±0.007 0.934 ±0.005 0.888 ±0.007 0.899 ±0.009 0.912 ±0.008 0.928 ±0.007 0.940 ±0.005 0.917 ±0.002 0.930 ±0.003 0.944 ±0.002 0.961 ±0.002 0.975 ±0.002
Strelka2 0.868 ±0.006 0.877 ±0.007 0.884 ±0.005 0.895 ±0.005 0.906 ±0.005 0.902 ±0.006 0.912 ±0.006 0.922 ±0.003 0.936 ±0.004 0.947 ±0.005 0.932 ±0.003 0.943 ±0.002 0.953 ±0.001 0.968 ±0.001 0.981 ±0.002
BCFtools 0.846 ±0.003 0.853 ±0.003 0.862 ±0.004 0.872 ±0.005 0.881 ±0.004 0.883 ±0.005 0.891 ±0.007 0.901 ±0.005 0.911 ±0.005 0.920 ±0.007 0.913 ±0.006 0.922 ±0.006 0.932 ±0.008 0.944 ±0.008 0.955 ±0.007
DeepVariant 0.866 ±0.006 0.870 ±0.006 0.876 ±0.005 0.883 ±0.005 0.889 ±0.005 0.926 ±0.005 0.930 ±0.007 0.935 ±0.008 0.941 ±0.006 0.946 ±0.006 0.944 ±0.004 0.950 ±0.005 0.956 ±0.007 0.962 ±0.006 0.968 ±0.005
UTR
GATK 0.665 ±0.003 0.721 ±0.004 0.790 ±0.003 0.874 ±0.005 0.970 ±0.002 0.688 ±0.003 0.743 ±0.005 0.809 ±0.005 0.890 ±0.005 0.980 ±0.002 0.668 ±0.002 0.725 ±0.004 0.796 ±0.003 0.883 ±0.003 0.981 ±0.002
Strelka2 0.685 ±0.006 0.735 ±0.008 0.794 ±0.008 0.863 ±0.007 0.941 ±0.005 0.720 ±0.003 0.770 ±0.005 0.831 ±0.006 0.902 ±0.006 0.981 ±0.002 0.703 ±0.003 0.757 ±0.007 0.822 ±0.006 0.899 ±0.005 0.985 ±0.000
BCFtools 0.686 ±0.003 0.732 ±0.005 0.788 ±0.004 0.855 ±0.004 0.926 ±0.003 0.731 ±0.003 0.777 ±0.005 0.831 ±0.004 0.895 ±0.005 0.963 ±0.002 0.707 ±0.003 0.756 ±0.005 0.814 ±0.005 0.883 ±0.004 0.959 ±0.002
DeepVariant 0.848 ±0.006 0.868 ±0.006 0.889 ±0.006 0.912 ±0.006 0.932 ±0.003 0.927 ±0.001 0.937 ±0.001 0.947 ±0.001 0.959 ±0.002 0.970 ±0.002 0.934 ±0.002 0.944 ±0.002 0.955 ±0.000 0.967 ±0.001 0.978 ±0.002
exon (nc)
GATK 0.358 ±0.002 0.371 ±0.003 0.383 ±0.002 0.397 ±0.002 0.411 ±0.003 0.545 ±0.003 0.572 ±0.003 0.600 ±0.001 0.632 ±0.004 0.665 ±0.004 0.502 ±0.003 0.527 ±0.003 0.552 ±0.001 0.581 ±0.003 0.612 ±0.004
Strelka2 0.319 ±0.001 0.327 ±0.001 0.335 ±0.002 0.344 ±0.002 0.352 ±0.002 0.594 ±0.003 0.621 ±0.002 0.650 ±0.007 0.682 ±0.007 0.713 ±0.004 0.578 ±0.004 0.605 ±0.004 0.633 ±0.004 0.666 ±0.008 0.700 ±0.007
BCFtools 0.260 ±0.002 0.265 ±0.002 0.270 ±0.001 0.275 ±0.002 0.281 ±0.002 0.516 ±0.005 0.534 ±0.004 0.552 ±0.003 0.573 ±0.006 0.592 ±0.005 0.439 ±0.005 0.453 ±0.005 0.467 ±0.004 0.483 ±0.006 0.499 ±0.007
DeepVariant 0.251 ±0.001 0.252 ±0.001 0.253 ±0.001 0.254 ±0.001 0.255 ±0.001 0.794 ±0.002 0.800 ±0.002 0.805 ±0.003 0.811 ±0.001 0.816 ±0.001 0.843 ±0.005 0.850 ±0.004 0.856 ±0.004 0.863 ±0.003 0.870 ±0.003
intronic
GATK 0.694 ±0.002 0.748 ±0.002 0.811 ±0.001 0.886 ±0.001 0.976 ±0.001 0.680 ±0.001 0.727 ±0.001 0.782 ±0.000 0.846 ±0.001 0.922 ±0.002 0.675 ±0.002 0.725 ±0.002 0.783 ±0.001 0.852 ±0.002 0.935 ±0.001
Strelka2 0.668 ±0.002 0.710 ±0.001 0.759 ±0.001 0.816 ±0.002 0.882 ±0.002 0.700 ±0.001 0.744 ±0.001 0.796 ±0.001 0.857 ±0.001 0.927 ±0.001 0.708 ±0.001 0.757 ±0.001 0.813 ±0.000 0.880 ±0.000 0.958 ±0.001
BCFtools 0.685 ±0.002 0.729 ±0.001 0.780 ±0.001 0.838 ±0.001 0.906 ±0.001 0.671 ±0.001 0.709 ±0.001 0.751 ±0.001 0.800 ±0.001 0.855 ±0.002 0.654 ±0.003 0.692 ±0.004 0.737 ±0.003 0.787 ±0.004 0.845 ±0.005
DeepVariant 0.845 ±0.000 0.862 ±0.000 0.879 ±0.001 0.898 ±0.001 0.917 ±0.000 0.856 ±0.001 0.866 ±0.001 0.876 ±0.001 0.886 ±0.000 0.897 ±0.000 0.894 ±0.001 0.904 ±0.001 0.915 ±0.001 0.927 ±0.001 0.938 ±0.001
intergenic
GATK 0.922 ±0.002 0.932 ±0.002 0.944 ±0.003 0.954 ±0.004 0.966 ±0.002 0.729 ±0.004 0.735 ±0.004 0.742 ±0.003 0.747 ±0.003 0.754 ±0.004 0.767 ±0.008 0.774 ±0.008 0.781 ±0.009 0.789 ±0.008 0.796 ±0.008
Strelka2 0.910 ±0.003 0.919 ±0.003 0.929 ±0.002 0.938 ±0.003 0.949 ±0.002 0.752 ±0.007 0.758 ±0.007 0.764 ±0.006 0.771 ±0.005 0.778 ±0.006 0.835 ±0.003 0.843 ±0.004 0.851 ±0.004 0.859 ±0.004 0.868 ±0.003
BCFtools 0.887 ±0.002 0.895 ±0.001 0.905 ±0.000 0.914 ±0.001 0.923 ±0.000 0.597 ±0.004 0.600 ±0.003 0.604 ±0.003 0.608 ±0.003 0.611 ±0.004 0.586 ±0.006 0.590 ±0.006 0.594 ±0.006 0.598 ±0.006 0.602 ±0.006
DeepVariant 0.835 ±0.003 0.837 ±0.003 0.840 ±0.004 0.842 ±0.004 0.845 ±0.004 0.712 ±0.003 0.713 ±0.002 0.714 ±0.002 0.715 ±0.002 0.716 ±0.003 0.823 ±0.006 0.825 ±0.006 0.826 ±0.005 0.827 ±0.005 0.828 ±0.006
0% 25% 50% 75% 100% 0% 25% 50% 75% 100% 0% 25% 50% 75% 100%
Fraction of simulated RNA−editing variants supplied as "known"
1.00 0.75 0.50 0.25 0.00
F1
BWA HISAT2 STAR
CDS
GATK 0.887 ±0.002 0.894 ±0.003 0.899 ±0.003 0.907 ±0.003 0.913 ±0.002 0.895 ±0.004 0.900 ±0.004 0.907 ±0.004 0.915 ±0.003 0.920 ±0.002 0.920 ±0.001 0.927 ±0.002 0.934 ±0.001 0.942 ±0.001 0.948 ±0.000
Strelka2 0.848 ±0.003 0.853 ±0.003 0.856 ±0.002 0.861 ±0.002 0.866 ±0.001 0.880 ±0.001 0.885 ±0.001 0.890 ±0.002 0.896 ±0.002 0.901 ±0.003 0.906 ±0.001 0.912 ±0.001 0.917 ±0.003 0.923 ±0.002 0.929 ±0.002
BCFtools 0.869 ±0.002 0.873 ±0.002 0.877 ±0.002 0.882 ±0.002 0.887 ±0.002 0.892 ±0.002 0.896 ±0.003 0.901 ±0.002 0.906 ±0.002 0.911 ±0.002 0.919 ±0.003 0.923 ±0.003 0.928 ±0.004 0.935 ±0.004 0.940 ±0.003
DeepVariant 0.874 ±0.002 0.876 ±0.002 0.879 ±0.002 0.883 ±0.002 0.885 ±0.002 0.915 ±0.003 0.917 ±0.004 0.920 ±0.005 0.922 ±0.004 0.925 ±0.004 0.934 ±0.004 0.936 ±0.005 0.939 ±0.006 0.942 ±0.005 0.945 ±0.004
UTR
GATK 0.776 ±0.001 0.814 ±0.002 0.855 ±0.002 0.902 ±0.003 0.951 ±0.002 0.789 ±0.004 0.824 ±0.004 0.864 ±0.004 0.908 ±0.004 0.952 ±0.004 0.782 ±0.001 0.820 ±0.002 0.863 ±0.002 0.911 ±0.003 0.961 ±0.002
Strelka2 0.772 ±0.004 0.802 ±0.006 0.836 ±0.005 0.873 ±0.005 0.911 ±0.004 0.790 ±0.003 0.819 ±0.004 0.852 ±0.005 0.888 ±0.004 0.924 ±0.004 0.786 ±0.002 0.818 ±0.004 0.855 ±0.004 0.895 ±0.003 0.936 ±0.002
BCFtools 0.791 ±0.003 0.820 ±0.004 0.854 ±0.003 0.892 ±0.003 0.930 ±0.003 0.813 ±0.003 0.841 ±0.004 0.871 ±0.003 0.905 ±0.003 0.939 ±0.002 0.805 ±0.003 0.836 ±0.004 0.870 ±0.004 0.908 ±0.003 0.946 ±0.002
DeepVariant 0.884 ±0.004 0.895 ±0.004 0.906 ±0.004 0.917 ±0.004 0.928 ±0.002 0.918 ±0.001 0.922 ±0.001 0.927 ±0.001 0.933 ±0.002 0.938 ±0.002 0.928 ±0.000 0.933 ±0.000 0.938 ±0.001 0.944 ±0.001 0.949 ±0.000
exon (nc)
GATK 0.512 ±0.002 0.524 ±0.003 0.536 ±0.002 0.550 ±0.002 0.563 ±0.002 0.677 ±0.004 0.698 ±0.003 0.718 ±0.002 0.740 ±0.004 0.762 ±0.004 0.649 ±0.003 0.669 ±0.002 0.689 ±0.001 0.711 ±0.003 0.733 ±0.003
Strelka2 0.461 ±0.001 0.469 ±0.002 0.477 ±0.003 0.486 ±0.002 0.495 ±0.002 0.688 ±0.002 0.706 ±0.002 0.725 ±0.004 0.744 ±0.003 0.762 ±0.002 0.686 ±0.003 0.705 ±0.002 0.724 ±0.003 0.745 ±0.006 0.766 ±0.005
BCFtools 0.404 ±0.003 0.410 ±0.003 0.416 ±0.002 0.423 ±0.003 0.429 ±0.003 0.653 ±0.006 0.668 ±0.005 0.681 ±0.004 0.697 ±0.006 0.711 ±0.006 0.593 ±0.005 0.606 ±0.005 0.619 ±0.004 0.632 ±0.005 0.646 ±0.006
DeepVariant 0.391 ±0.002 0.393 ±0.002 0.394 ±0.002 0.395 ±0.002 0.397 ±0.002 0.823 ±0.002 0.826 ±0.002 0.829 ±0.002 0.832 ±0.002 0.835 ±0.002 0.858 ±0.004 0.862 ±0.003 0.865 ±0.003 0.868 ±0.003 0.872 ±0.002
intronic
GATK 0.771 ±0.002 0.803 ±0.001 0.838 ±0.001 0.876 ±0.001 0.919 ±0.001 0.763 ±0.001 0.792 ±0.001 0.824 ±0.001 0.858 ±0.001 0.896 ±0.001 0.771 ±0.001 0.802 ±0.001 0.837 ±0.001 0.875 ±0.001 0.916 ±0.001
Strelka2 0.728 ±0.001 0.752 ±0.001 0.779 ±0.000 0.808 ±0.001 0.839 ±0.001 0.741 ±0.001 0.766 ±0.001 0.792 ±0.001 0.821 ±0.001 0.852 ±0.001 0.760 ±0.000 0.787 ±0.000 0.817 ±0.000 0.849 ±0.000 0.884 ±0.000
BCFtools 0.775 ±0.002 0.802 ±0.001 0.832 ±0.001 0.864 ±0.001 0.899 ±0.001 0.759 ±0.001 0.782 ±0.001 0.807 ±0.001 0.834 ±0.001 0.864 ±0.001 0.758 ±0.002 0.784 ±0.002 0.811 ±0.002 0.841 ±0.002 0.873 ±0.002
DeepVariant 0.853 ±0.000 0.861 ±0.000 0.870 ±0.000 0.879 ±0.001 0.888 ±0.000 0.845 ±0.001 0.849 ±0.001 0.854 ±0.000 0.859 ±0.001 0.864 ±0.001 0.876 ±0.001 0.881 ±0.001 0.886 ±0.001 0.891 ±0.001 0.897 ±0.001
intergenic
GATK 0.856 ±0.002 0.861 ±0.002 0.865 ±0.003 0.870 ±0.002 0.875 ±0.002 0.768 ±0.002 0.772 ±0.002 0.775 ±0.002 0.778 ±0.001 0.782 ±0.002 0.805 ±0.006 0.809 ±0.006 0.813 ±0.007 0.817 ±0.006 0.821 ±0.007
Strelka2 0.806 ±0.002 0.809 ±0.001 0.813 ±0.001 0.817 ±0.001 0.820 ±0.001 0.733 ±0.005 0.736 ±0.004 0.739 ±0.004 0.742 ±0.004 0.745 ±0.004 0.790 ±0.002 0.794 ±0.002 0.798 ±0.001 0.801 ±0.001 0.805 ±0.002
BCFtools 0.864 ±0.002 0.868 ±0.002 0.872 ±0.001 0.876 ±0.001 0.881 ±0.001 0.691 ±0.003 0.693 ±0.003 0.696 ±0.003 0.699 ±0.003 0.701 ±0.003 0.698 ±0.005 0.701 ±0.005 0.704 ±0.005 0.706 ±0.005 0.709 ±0.005
DeepVariant 0.816 ±0.003 0.818 ±0.002 0.819 ±0.003 0.820 ±0.002 0.821 ±0.003 0.741 ±0.004 0.742 ±0.004 0.742 ±0.004 0.743 ±0.004 0.743 ±0.004 0.814 ±0.006 0.815 ±0.006 0.815 ±0.006 0.816 ±0.006 0.817 ±0.006
0% 25% 50% 75% 100% 0% 25% 50% 75% 100% 0% 25% 50% 75% 100%
Fraction of simulated RNA−editing variants supplied as "known"
1.00 0.75 0.50 0.25 0.00

**Fig. S10 Genomic-region-specific SNP detection performance across RNA editing annotation completeness.**

Heatmaps showing recall, precision and F1 scores for four germline SNP callers (GATK HaplotypeCaller, Strelka2, BCFtools and DeepVariant) combined with three aligners (BWA, HISAT2 and STAR), stratified by genomic region: coding sequences (CDS), untranslated regions (UTRs), noncoding exons (exon nc), introns and intergenic regions. RNA editing annotation completeness was varied from 0% to 100% in 25% increments by post hoc removal of predicted variants overlapping nested subsets of simulated RNA editing sites. Recall remained unchanged across annotation completeness levels because filtering removed only false-positive calls. For each of three simulation replicates, results were pooled across chromosomes 1, 2, 3 and 19. Heatmap values represent the mean ± standard deviation across replicates.

#### Recall (bins from simulated truth) – IDENTICAL in both conditions: the filter removes only false positives

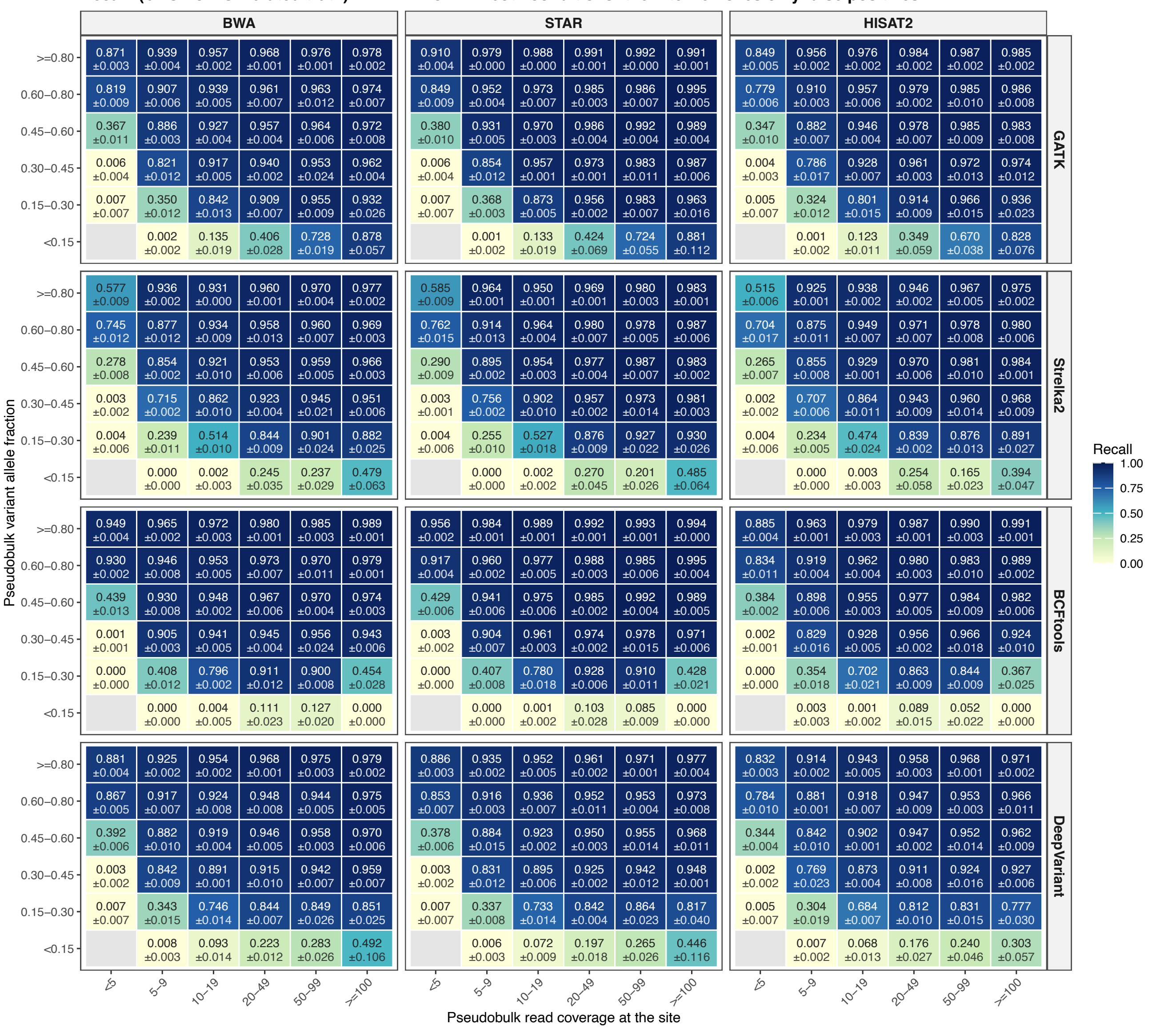


#### Precision (bins from the caller's own estimate) – NO editing filter (0 %)

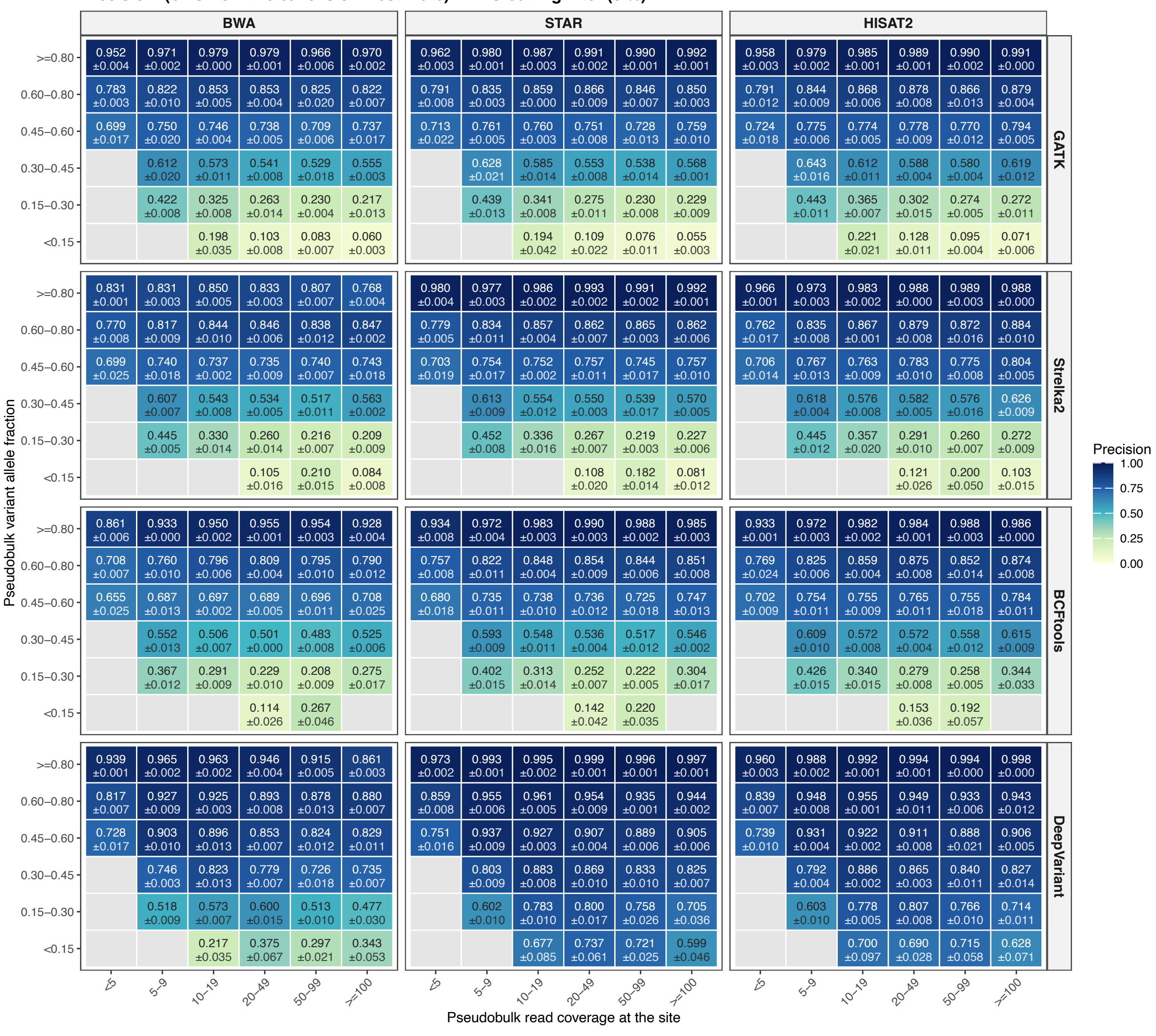


#### Precision (bins from the caller's own estimate) – known RNA–editing sites removed (100 %)

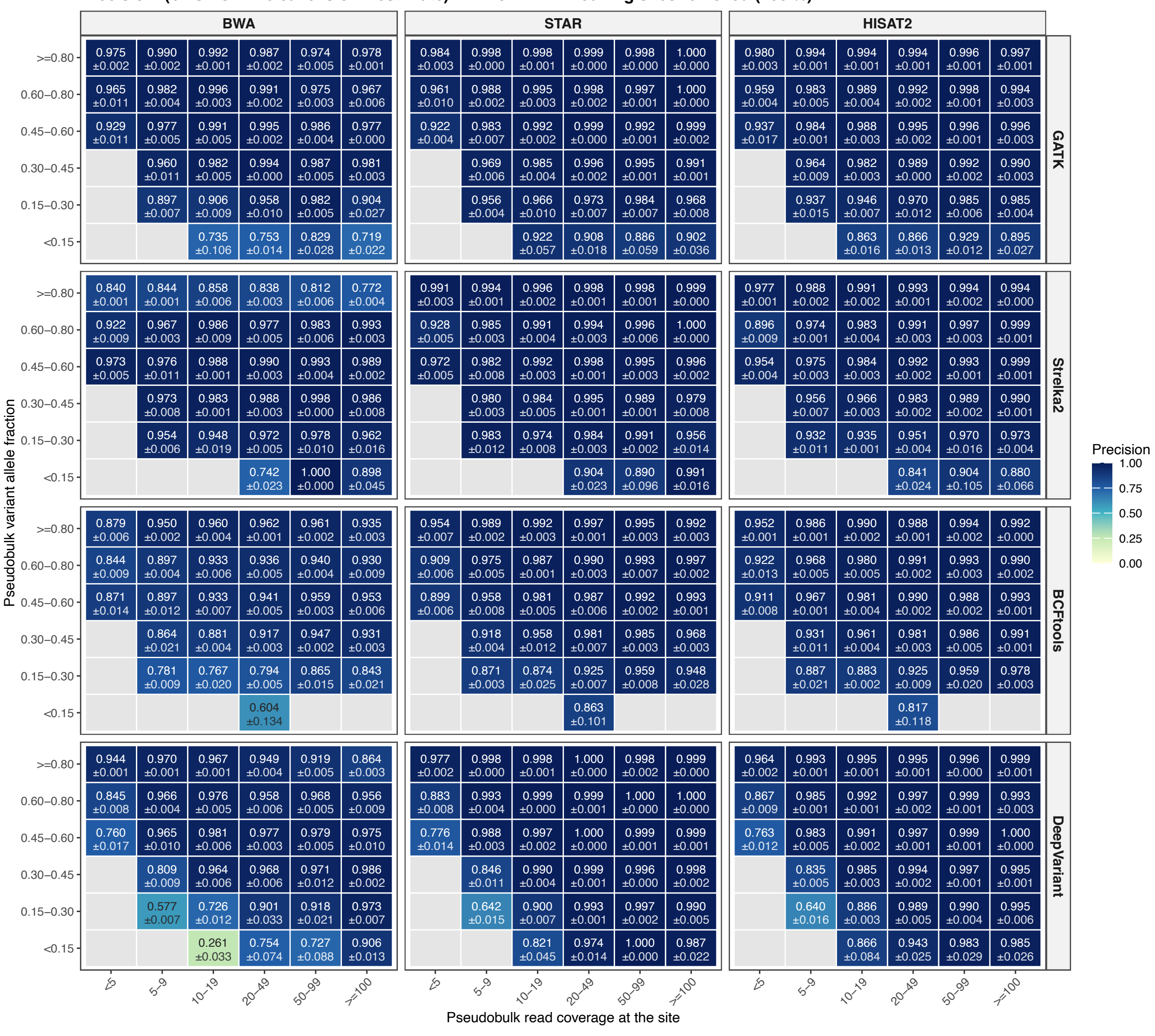


#### F1 – NO editing filter (0 %)

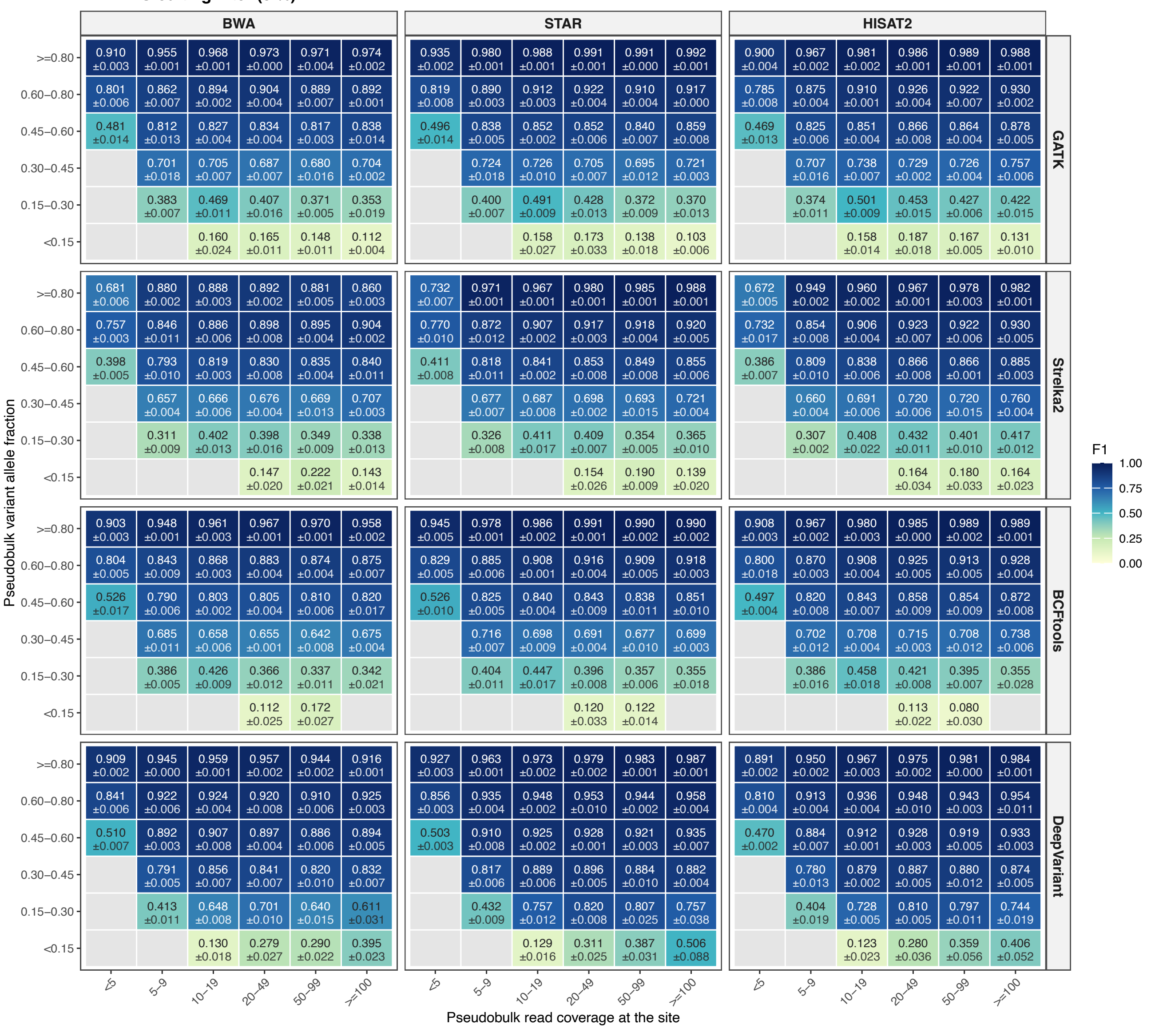


#### F1 – known RNA–editing sites removed (100 %)

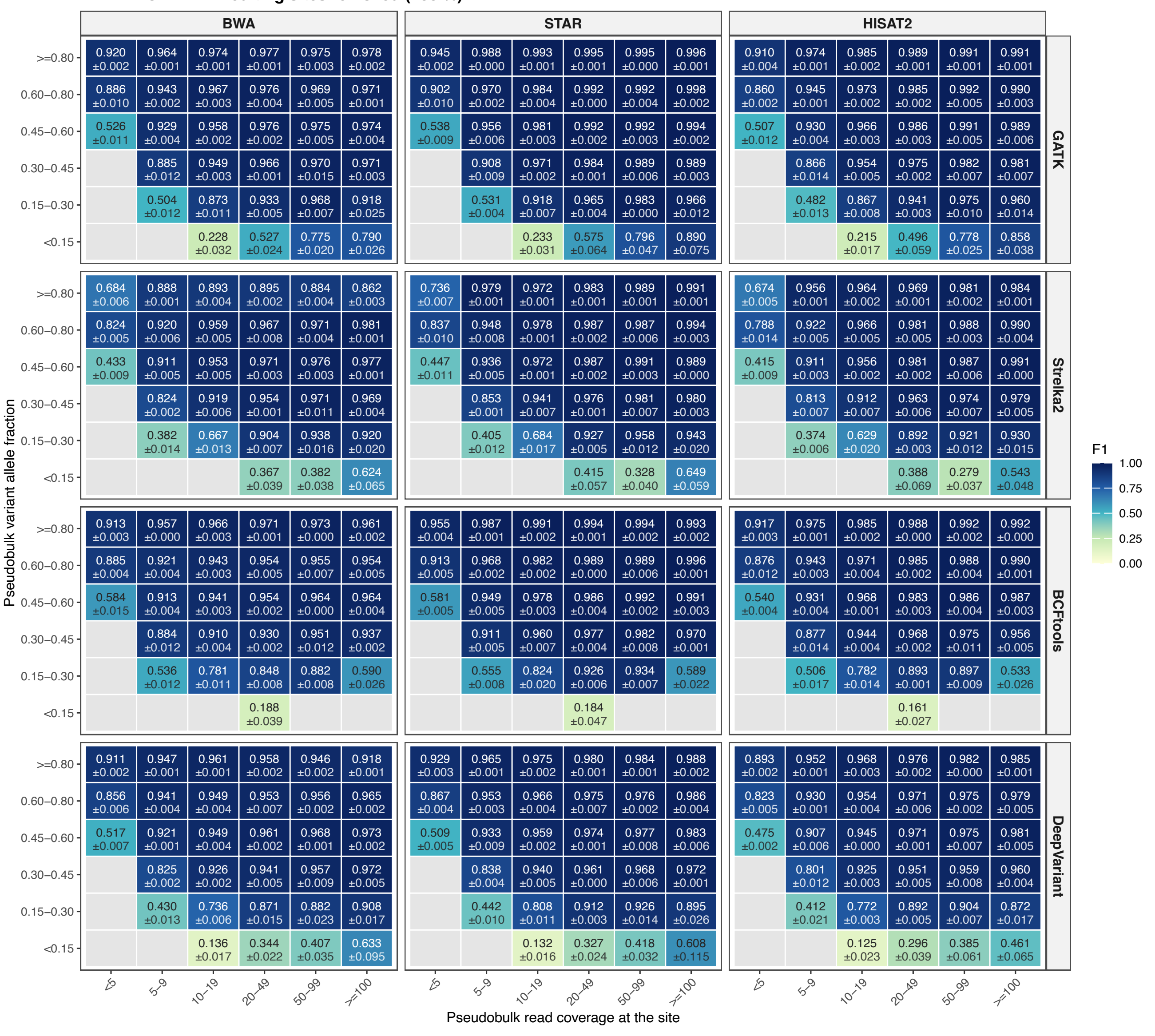

**Fig. S11 Effects of variant allele frequency, read coverage and RNA editing site filtering on germline SNP detection.**

Heatmaps showing recall, precision and F1 scores for four germline SNP callers (GATK HaplotypeCaller, Strelka2, BCFtools and DeepVariant) combined with three aligners (BWA, STAR and HISAT2), stratified by pseudobulk variant allele fraction and read coverage. Recall was evaluated using ground-truth allele fractions and coverage, whereas precision was stratified using caller-estimated values. The values labeled F1 are harmonic means of these two values and are not standard F1 scores (Methods). Performance was evaluated without RNA editing site filtering (0%) and after removing all simulated RNA editing sites from predicted calls (100%). Recall was identical under both conditions because RNA editing site filtering removed only false-positive calls. Evaluation required a minimum read depth of two. For each of three simulation replicates, results were pooled across chromosomes 1, 2, 3 and 19. Heatmap values represent the mean ± standard deviation across replicates. Gray cells indicate bins containing fewer than 20 simulated sites or insufficient data for evaluation.

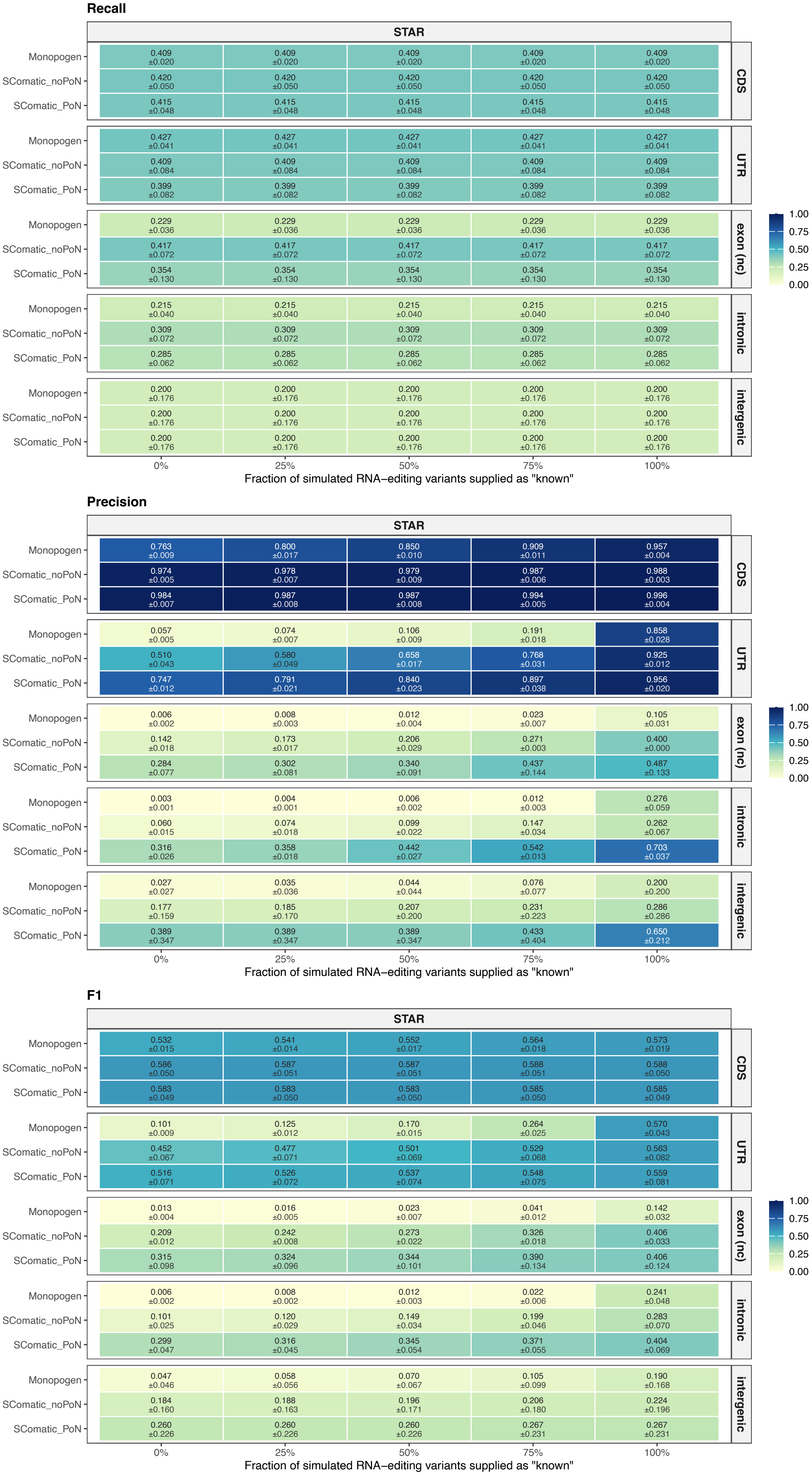

Recall
STAR
CDS
Monopogen 0.409 ±0.020 0.409 ±0.020 0.409 ±0.020 0.409 ±0.020 0.409 ±0.020
SComatic_noPoN 0.420 ±0.050 0.420 ±0.050 0.420 ±0.050 0.420 ±0.050 0.420 ±0.050
SComatic_PoN 0.415 ±0.048 0.415 ±0.048 0.415 ±0.048 0.415 ±0.048 0.415 ±0.048
UTR
Monopogen 0.427 ±0.041 0.427 ±0.041 0.427 ±0.041 0.427 ±0.041 0.427 ±0.041
SComatic_noPoN 0.409 ±0.084 0.409 ±0.084 0.409 ±0.084 0.409 ±0.084 0.409 ±0.084
SComatic_PoN 0.399 ±0.082 0.399 ±0.082 0.399 ±0.082 0.399 ±0.082 0.399 ±0.082
exon (nc)
Monopogen 0.229 ±0.036 0.229 ±0.036 0.229 ±0.036 0.229 ±0.036 0.229 ±0.036
SComatic_noPoN 0.417 ±0.072 0.417 ±0.072 0.417 ±0.072 0.417 ±0.072 0.417 ±0.072
SComatic_PoN 0.354 ±0.130 0.354 ±0.130 0.354 ±0.130 0.354 ±0.130 0.354 ±0.130
intronic
Monopogen 0.215 ±0.040 0.215 ±0.040 0.215 ±0.040 0.215 ±0.040 0.215 ±0.040
SComatic_noPoN 0.309 ±0.072 0.309 ±0.072 0.309 ±0.072 0.309 ±0.072 0.309 ±0.072
SComatic_PoN 0.285 ±0.062 0.285 ±0.062 0.285 ±0.062 0.285 ±0.062 0.285 ±0.062
intergenic
Monopogen 0.200 ±0.176 0.200 ±0.176 0.200 ±0.176 0.200 ±0.176 0.200 ±0.176
SComatic_noPoN 0.200 ±0.176 0.200 ±0.176 0.200 ±0.176 0.200 ±0.176 0.200 ±0.176
SComatic_PoN 0.200 ±0.176 0.200 ±0.176 0.200 ±0.176 0.200 ±0.176 0.200 ±0.176
0% 25% 50% 75% 100%
Fraction of simulated RNA−editing variants supplied as "known"
1.00 0.75 0.50 0.25 0.00
Precision
STAR
CDS
Monopogen 0.763 ±0.009 0.800 ±0.017 0.850 ±0.010 0.909 ±0.011 0.957 ±0.004
SComatic_noPoN 0.974 ±0.005 0.978 ±0.007 0.979 ±0.009 0.987 ±0.006 0.988 ±0.003
SComatic_PoN 0.984 ±0.007 0.987 ±0.008 0.987 ±0.008 0.994 ±0.005 0.996 ±0.004
UTR
Monopogen 0.057 ±0.005 0.074 ±0.007 0.106 ±0.009 0.191 ±0.018 0.858 ±0.028
SComatic_noPoN 0.510 ±0.043 0.580 ±0.049 0.658 ±0.017 0.768 ±0.031 0.925 ±0.012
SComatic_PoN 0.747 ±0.012 0.791 ±0.021 0.840 ±0.023 0.897 ±0.038 0.956 ±0.020
exon (nc)
Monopogen 0.006 ±0.002 0.008 ±0.003 0.012 ±0.004 0.023 ±0.007 0.105 ±0.031
SComatic_noPoN 0.142 ±0.018 0.173 ±0.017 0.206 ±0.029 0.271 ±0.003 0.400 ±0.000
SComatic_PoN 0.284 ±0.077 0.302 ±0.081 0.340 ±0.091 0.437 ±0.144 0.487 ±0.133
intronic
Monopogen 0.003 ±0.001 0.004 ±0.001 0.006 ±0.002 0.012 ±0.003 0.276 ±0.059
SComatic_noPoN 0.060 ±0.015 0.074 ±0.018 0.099 ±0.022 0.147 ±0.034 0.262 ±0.067
SComatic_PoN 0.316 ±0.026 0.358 ±0.018 0.442 ±0.027 0.542 ±0.013 0.703 ±0.037
intergenic
Monopogen 0.027 ±0.027 0.035 ±0.036 0.044 ±0.044 0.076 ±0.077 0.200 ±0.200
SComatic_noPoN 0.177 ±0.159 0.185 ±0.170 0.207 ±0.200 0.231 ±0.223 0.286 ±0.286
SComatic_PoN 0.389 ±0.347 0.389 ±0.347 0.389 ±0.347 0.433 ±0.404 0.650 ±0.212
0% 25% 50% 75% 100%
Fraction of simulated RNA−editing variants supplied as "known"
1.00 0.75 0.50 0.25 0.00
F1
STAR
CDS
Monopogen 0.532 ±0.015 0.541 ±0.014 0.552 ±0.017 0.564 ±0.018 0.573 ±0.019
SComatic_noPoN 0.586 ±0.050 0.587 ±0.051 0.587 ±0.051 0.588 ±0.051 0.588 ±0.050
SComatic_PoN 0.583 ±0.049 0.583 ±0.050 0.583 ±0.050 0.585 ±0.050 0.585 ±0.049
UTR
Monopogen 0.101 ±0.009 0.125 ±0.012 0.170 ±0.015 0.264 ±0.025 0.570 ±0.043
SComatic_noPoN 0.452 ±0.067 0.477 ±0.071 0.501 ±0.069 0.529 ±0.068 0.563 ±0.082
SComatic_PoN 0.516 ±0.071 0.526 ±0.072 0.537 ±0.074 0.548 ±0.075 0.559 ±0.081
exon (nc)
Monopogen 0.013 ±0.004 0.016 ±0.005 0.023 ±0.007 0.041 ±0.012 0.142 ±0.032
SComatic_noPoN 0.209 ±0.012 0.242 ±0.008 0.273 ±0.022 0.326 ±0.018 0.406 ±0.033
SComatic_PoN 0.315 ±0.098 0.324 ±0.096 0.344 ±0.101 0.390 ±0.134 0.406 ±0.124
intronic
Monopogen 0.006 ±0.002 0.008 ±0.002 0.012 ±0.003 0.022 ±0.006 0.241 ±0.048
SComatic_noPoN 0.101 ±0.025 0.120 ±0.029 0.149 ±0.034 0.199 ±0.046 0.283 ±0.070
SComatic_PoN 0.299 ±0.047 0.316 ±0.045 0.345 ±0.054 0.371 ±0.055 0.404 ±0.069
intergenic
Monopogen 0.047 ±0.046 0.058 ±0.056 0.070 ±0.067 0.105 ±0.099 0.190 ±0.168
SComatic_noPoN 0.184 ±0.160 0.188 ±0.163 0.196 ±0.171 0.206 ±0.180 0.224 ±0.196
SComatic_PoN 0.260 ±0.226 0.260 ±0.226 0.260 ±0.226 0.267 ±0.231 0.267 ±0.231
0% 25% 50% 75% 100%
Fraction of simulated RNA−editing variants supplied as "known"
1.00 0.75 0.50 0.25 0.00

**Fig. S12 Somatic SNV detection performance across genomic regions and RNA editing annotation completeness.** Recall, precision and F1 scores for Monopogen and SComatic, with or without a panel of normals (PoN), stratified by genomic region: coding sequence (CDS), untranslated region (UTR), noncoding exon (exon nc), intronic and intergenic regions. Performance was evaluated across five levels of simulated RNA editing annotation completeness (0%, 25%, 50%, 75% and 100%), with known editing sites removed from predicted calls post hoc. The benchmark included 2,313 somatic SNVs observed in at least two cells. Values represent mean ± standard deviation across three simulation replicates, with chromosomes 1, 2, 3 and 19 pooled within each replicate. All analyses used STARsolo alignments.

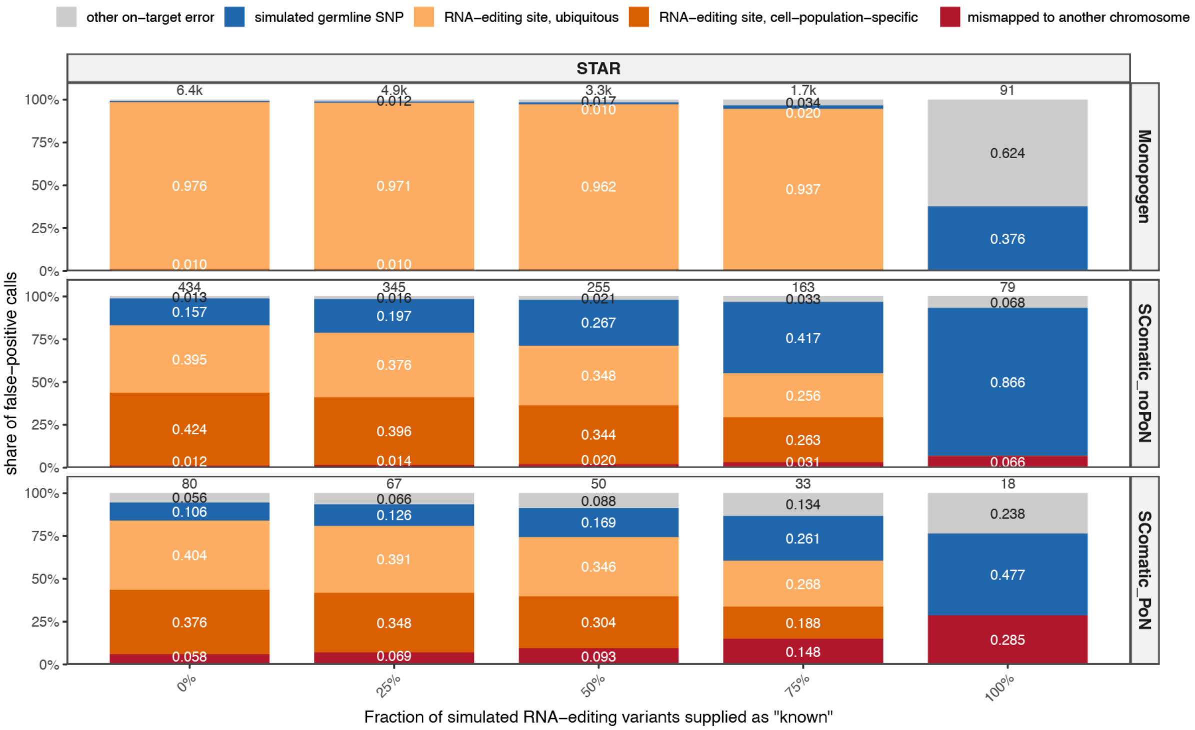


**Fig. S13 Sources of false-positive somatic SNV calls across RNA editing annotation completeness.**
Composition of false-positive calls generated by Monopogen and SComatic, with SComatic evaluated with or without a panel of normals (PoN), across five levels of simulated RNA editing annotation completeness (0%, 25%, 50%, 75% and 100%). False positives were classified as ubiquitous RNA editing sites, cell-population-specific RNA editing sites, overlapping simulated germline SNPs, other on-target errors, or calls mapped to chromosomes outside the simulated set. Other on-target errors were defined as false-positive calls located on the simulated chromosomes (chr1, chr2, chr3, and chr19) that could not be attributed to any of the other specified error categories. For each replicate, false-positive calls were pooled across the four chromosomes, and the proportion attributable to each category was calculated. Stacked bars represent the mean proportions across three simulation replicates, with the mean total number of false-positive calls shown above each bar. Simulated RNA editing sites were removed from predicted calls through post hoc filtering. Analyses were performed using STARsolo alignments across three simulation replicates covering chromosomes 1, 2, 3 and 19. Category-specific false-positive counts pooled across three simulation replicates are provided in Supplementary Table 4.
